# Topologically orchestrated crRNA enables sequential activation and inactivation of CRISPR/Cas9 editing

**DOI:** 10.64898/2026.12.06.771681

**Authors:** Cui-Lian Lin, Wen-Da Chen, Piao Sun, Li Liu, Lu Wang, Liang Cheng

## Abstract

Controlling the onset and duration of genome editing is important for investigating dynamic biological processes. Here, we introduce Q-shaped, topologically orchestrated crRNA (TOPO-crRNA), which integrates a stimulus-responsive circular constraint with a photocleavable backbone linker. Site-specific modification at three positions and click-mediated cyclization generated two sequential OFF-ON-OFF configurations: 440/365 nm irradiation and small-molecule activation with **^+^N=O** followed by 365 nm irradiation. *In vitro*, the first stimulus restored guide activity through ring opening, whereas the second fragmented the guide and reduced subsequent cleavage. In zebrafish embryos, shutdown at 1 or 6 hours after blue-light activation produced distinct *slc45a2*-associated pigmentation outcomes. Chemically and optically pretreated guides also produced treatment-dependent EGFP reporter responses to mammalian cells. By integrating activation and terminal inactivation within one guide, without Cas9 engineering or complementary protector strands, TOPO-crRNA provides a modular framework for controlling the duration of Cas9 activity and probing biological responses to temporally restricted editing.

## Introduction

CRISPR/Cas systems have transformed gene function analysis, disease modelling and genome engineering by enabling programmable nucleic acid recognition.^[1–7]^ However, the consequences of genome editing depend on more than target selection. Because DNA repair following Cas9-mediated cleavage can generate persistent genetic changes, the onset and duration of nuclease activity also influence biological outcomes. Prolonged activity can increase opportunities for unintended cleavage and extend the period over which DNA damage and repair occur.^[5,6,8–10]^ Defining an editing window is therefore important both for limiting nuclease exposure and for relating a phenotype to gene perturbation during a specific developmental or experimental interval.^[9,11–16]^ Such control is particularly relevant when gene function changes during development.^[2,3]^

Conditional regulation provides a means of addressing these temporal and spatial requirements. Cas proteins, guide RNAs (gRNAs), and their assembly or delivery can be controlled by external inputs or endogenous signals. For example, far-red-light-regulated split Cas9 has enabled editing in mouse liver and tumour models, whereas microRNA-responsive anti-CRISPR expression has restricted editing to selected tissues.^[17,18]^ These approaches connect editing to an experimentally specified stimulus or cellular context. Nevertheless, selecting where or when editing begins does not necessarily determine how long it continues: a defined activity window also requires an independently addressable termination mechanism.

gRNAs provide a direct platform for conditional control because they encode target specificity and accommodate chemical modification. OFF-to-ON strategies restore guide function by removing inhibitory constraints. Examples include nucleobase photocaging, photocleavable complementary protectors and RNA-CLAMP, which imposes a removable conformational constraint through sgRNA crosslinking.^[19–24]^ Posphorothioate derivatization with coumarin or phenylboronate groups has enabled activation by visible light or hydrogen peroxide, respectively.^[25]^ Conversely, ON-to-OFF strategies suppress active guides.

CRISPRoff and photocleavable guide RNA employ backbone fragmentation to inhibit subsequent cleavage,^[10,26]^ whereas visible-light-driven covalent grafting can inhibit guide activity without fragmentation.^[27]^ These approaches establish control over individual transitions, but a single deprotection event does not itself provide a subsequent termination step.

Integrating both transitions requires compatible response modules that preserve guide function between activation and inactivation. A dual-wavelength design combined DEACM-mediated removal of complementary-strand masking at 450 nm with NPOM-mediated cleavage within the crRNA-tracrRNA duplex region at 405 nm.^[28]^ This enabled sequential control of Cas9 cleavage *in vitro* but required coordinated optimization of the masking and residual duplex structures. Reversible regulation using azobenzene ligands and G-quadruplex-containing gRNAs offers another route, although it depends on a specialized RNA structure and an exogenous photoswitchable ligand.^[29]^ Thus, sequential control is feasible, but its implementation remains closely coupled to the architecture of individual regulatory designs.

RNA topology offers a complementary design principle. The crRNA-tracrRNA duplex and associated backbone participate in Cas9 recognition, and guide loading induces conformational rearrangements that prepare the nuclease for target recognition.^[30,31]^ These findings provide a structural rationale for regulating Cas9 activity through RNA architecture, but not its sequence. We previously engineered crRNA topology through chemical ligation while preserving the target-recognition sequence,^[32]^ generating circular,^[33]^ star-shaped,^[34,35]^ branched,^[36]^ and polymeric RNAs.^[37]^ Cyclization or multistrand coupling constrained RNA conformation and accessibility, thus temporarily masking the ability of these RNAs to induce the editing process; cleavage of stimulus-responsive linkages released these constraints and restored guide function. We further combined photoinduced decrosslinking with reduction-responsive cleavage in a CRISPR/Cpf1 (Cas12a) system.^[38]^ These findings motivate a modular Cas9 guide architecture in which topology establishes the initial OFF state, constraint release restores activity, and a separate backbone-cleavage event terminates function. The central challenge is to integrate these transitions without compromising the active intermediate or consuming the termination module during activation.

Here, we introduce topologically orchestrated crRNA (TOPO-crRNA), a Q-shaped, dual-responsive guide comprising a circular constraint and an extended linear arm (**Fig. 1a**). Site-specific modification at three positions followed by click-mediated cyclization integrates two responsive elements within one guide. The circular constraint suppresses basal cleavage; signal 1 releases this constraint to restore guide activity while preserving a second responsive site. Signal 2 subsequently fragments the backbone, completing the OFF-ON-OFF sequence. We implemented two input combinations (**Fig. 1b**). In the dual-wavelength configuration, the coumarin-based **N^CM^** module responds to 440 nm light to induce ring opening, followed by cleavage of the *o*-nitrobenzyl-based **L** linker at 365 nm. In the chemical-optical configuration, the adenosine-derived **A^VT^** module responds to the oxoammonium reagent **^+^N=O**, while the same **L** linker mediates subsequent photoinactivation. Both configurations supported sequential regulation *in vivo*, and in zebrafish, termination at different times after activation produced distinct *slc45a2*-associated pigmentation outcomes. Chemically and optically pretreated guides also produced treatment-dependent reporter responses in HEK293T-EGFP-Cas9 cells. By separating stimulus recognition from topology-based inhibition and backbone-cleavage-mediated termination, TOPO-crRNA accommodates different activation chemistries without Cas9 engineering or complementary protector strands. This framework extends RNA topology engineering beyond initial activity gating towards sequential regulation, providing a molecular basis for defining nuclease activity windows and investigating biological responses to temporally restricted editing.

**Fig. 1.**
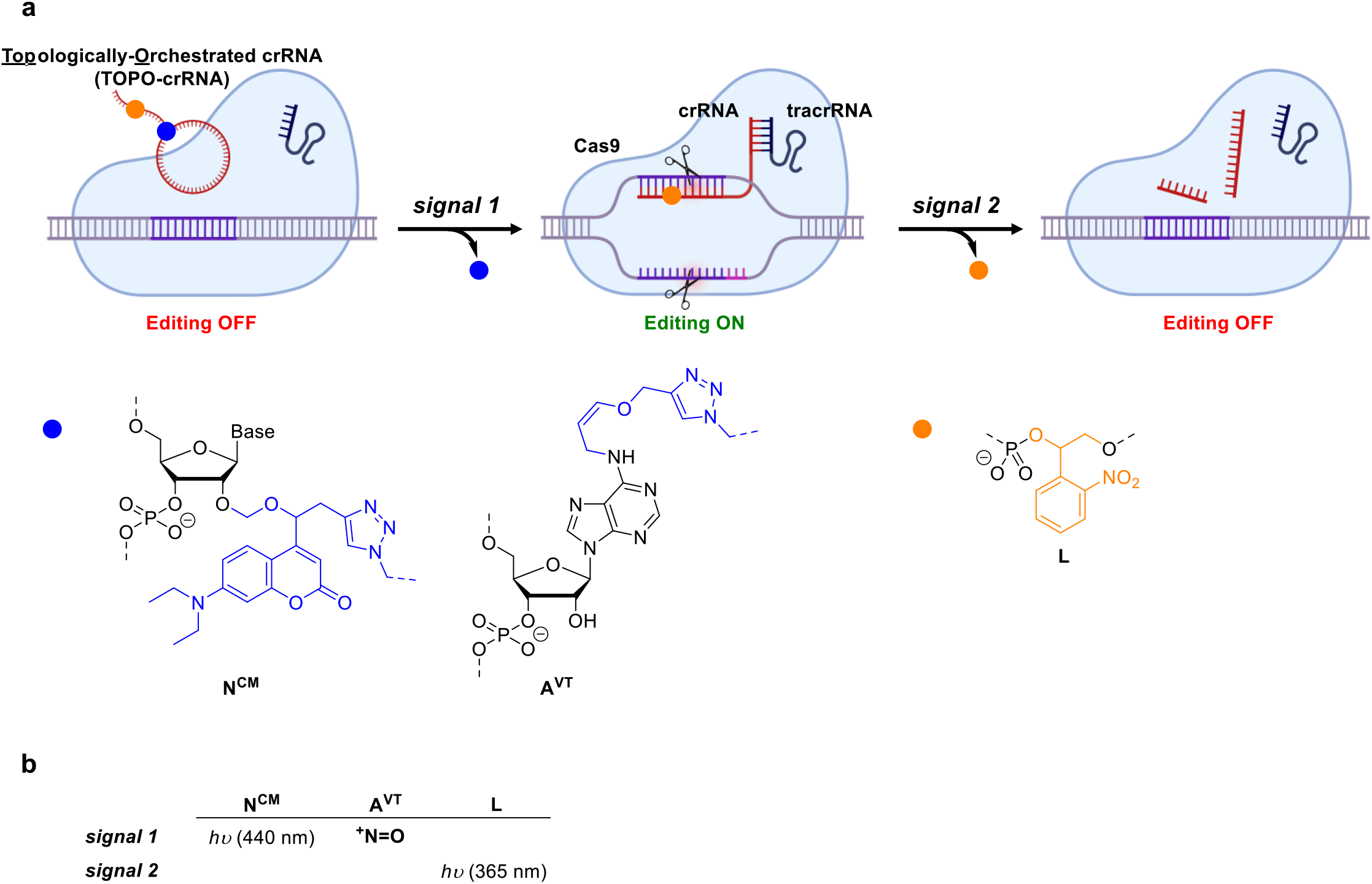
Design of TOPO-crRNA for sequential activation and inactivation of CRISPR/Cas9. **a**, Schematic of the Q-shaped, topologically orchestrated crRNA (TOPO-crRNA) and its sequential OFF-ON-OFF regulation of Cas9 activity. The chemical structures of the activation modules, **N^CM^** and **A^VT^**, and the shared photocleavable linker **L** are shown below. Blue and orange symbols denote the activation module and the backbone-cleavage site, respectively. **b**, Stimulus assignments for the two control configurations. Signal 1 comprises irradiation at 440 nm for the coumarin-based **N^CM^** module or treatment with the oxoammonium reagent **^+^N=O** for the adenosine-derived **A^VT^** module. In both configurations, signal 2 comprises irradiation at 365 nm to induce cleavage at the *o*-nitrobenzyl-based linker **L**.

## Results and Discussion

### Construction and sequential *in vitro* control of dual-wavelength-responsive TOPO-crRNA

We first designed and synthesized two photoresponsive phosphoramidite building blocks to integrate light-triggered activation and inactivation within a crRNA (**Table S1**). The design and synthesis of the alkyne-functionalized, blue-light-responsive building block were adapted from the ultraviolet-responsive building block used in our previously reported crRNA cyclization strategy.^[33]^ The UV-responsive phosphoramidite was prepared according to a published procedure.^[39]^ Solid-phase synthesis was then used to introduce two blue-light-responsive modules and one UV-responsive module at defined positions within crRNA^[10]^ (**Table S1**).

The resulting modified linear crRNA targeting vascular endothelial growth factor A (*VEGFA*), designated crRNA-*VEGFA*-1, retained its ability to direct Cas9-mediated DNA cleavage *in vitro* (**Fig. S1**). This established that the selected modifications were compatible with guide function and that limited modification of the linear precursor alone was insufficient to effectively mask its activity. This observation is consistent with the higher modification densities reported for other guide-masking strategies, in which modification of at least one in every 5–6 nucleotides was required for effective suppression.^[40]^

Following our established RNA chemical ligation strategy,^[33]^ the linear modified crRNA-*VEGFA*-1 was subjected to a Cu(I)-catalyzed azide-alkyne cycloaddition (CuAAC) with 1,4-bis(azidomethyl)benzene (**BisAz**) (**Fig. 2a**). The cyclization product was analyzed on a 10% denaturing polyacrylamide gel containing 7 M urea and recovered to yield the expected Q-shaped TOPO-crRNA-*VEGFA*-1, as confirmed by high-resolution mass spectrometry (HRMS) (**Fig. S36**). Unlike its linear precursor, TOPO-crRNA-*VEGFA*-1 did not support detectable Cas9-mediated DNA cleavage under the conditions tested (**Fig. 2b**), demonstrating that the intramolecular circular structure effectively suppressed guide activity.

**Fig. 2.**
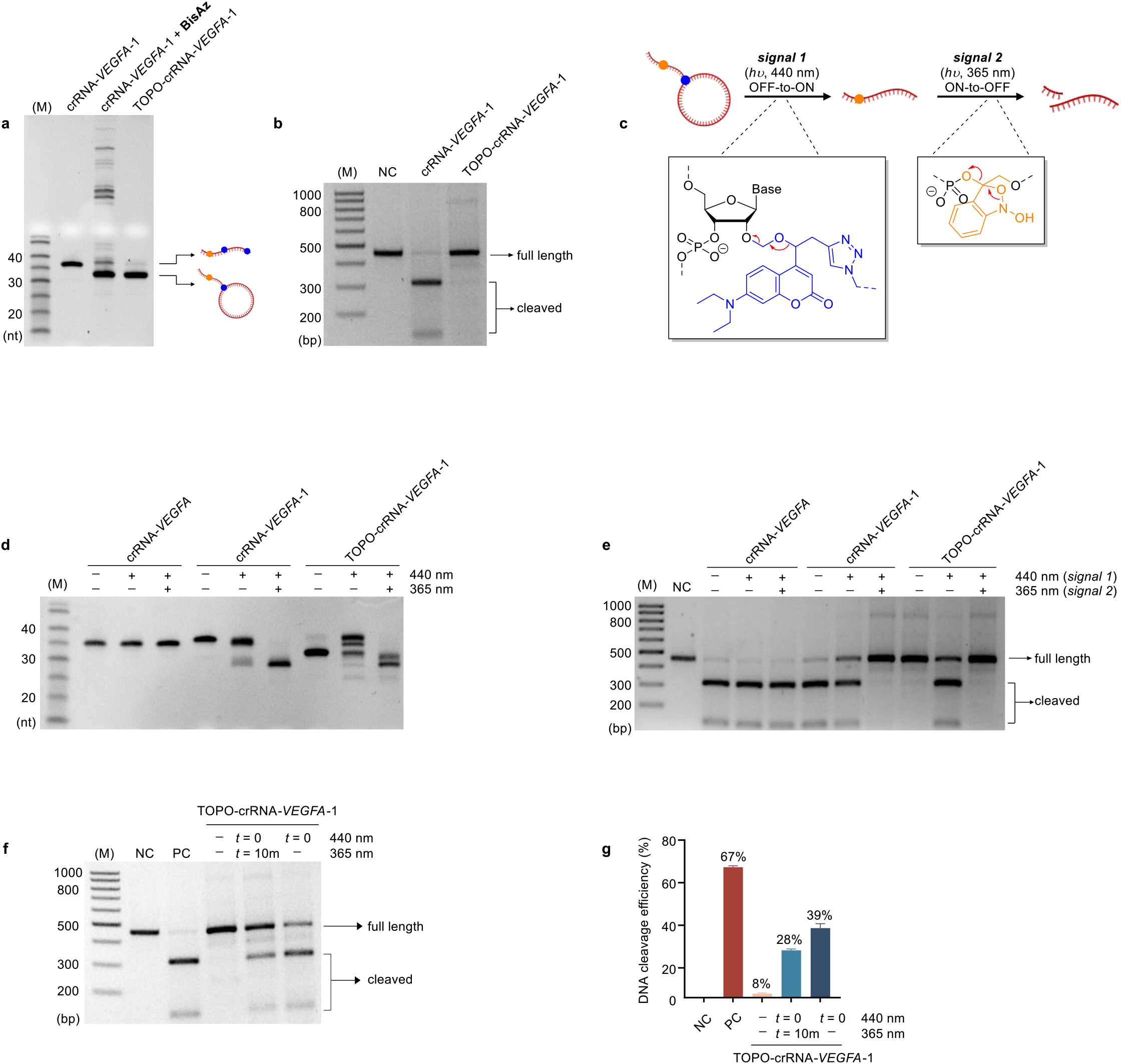
Construction and sequential in vitro control of dual-wavelength-responsive TOPO-crRNA. **a**, Denaturing PAGE analysis of modified linear crRNA-*VEGFA*-1, the reaction mixture obtained after click-mediated cyclization with 1,4-bis(azidomethyl)benzene (**BisAz**), and purified TOPO-crRNA-*VEGFA*-1. **b**, *In vitro* DNA cleavage assay comparing the activities of crRNA-*VEGFA*-1 and TOPO-crRNA-*VEGFA*-1. **c**, Schematic and chemical basis of sequential photoregulation. **d**, Denaturing PAGE analysis of crRNA-*VEGFA*, crRNA-*VEGFA*-1 and TOPO-crRNA-*VEGFA*-1 without irradiation, after irradiation at 440 nm, or after sequential irradiation at 440 and 365 nm. **e**, Corresponding DNA cleavage assays using guides subjected to the treatments indicated in (**d**). **f**, Temporal intervention during an ongoing DNA cleavage reaction. **g**, Quantification of DNA cleavage under the conditions shown in (**f**). Data are presented as the mean ± SEM (*n* = 3). Negative control (NC): untreated target DNA substrate; positive control (PC): target DNA treated with Cas9/crRNA-*VEGFA*-1/tracrRNA. “+” and “−” indicate the presence and absence of the specified irradiation treatment, respectively. DNA cleavage efficiency (%) was calculated according to Ref. [23].

We next examined whether sequential irradiation could control crRNA topology and hence Cas9 activity. Unmodified crRNA-*VEGFA*, modified linear crRNA-*VEGFA*-1, and Q-shaped TOPO-crRNA-*VEGFA*-1 were exposed to blue light (signal 1, 440 nm), either alone or followed by UV light (signal 2, 365 nm) (**Fig. 2c,d**). crRNA-*VEGFA* exhibited no apparent fragmentation under either irradiation condition, indicating that illumination did not cause nonspecific RNA cleavage. For crRNA-*VEGFA*-1, 440 nm irradiation produced a slight downward band shift, consistent with photolysis of the coumarin-based modification. Subsequent 365 nm irradiation caused pronounced fragmentation, generating products migrating near the 30-nt marker, consistent with cleavage at the *o*-nitrobenzyl-containing site (**Fig. 2c**). As expected, 440 nm irradiation of TOPO-crRNA-*VEGFA*-1 produced slower-migrating RNA bands, indicating the release of the circular constraint and the formation of linear guide RNA. Subsequent 365 nm irradiation generated shorter RNA fragments similar to those generated from its crRNA-*VEGFA*-1 precursor, as expected for the same photocleavage at the *o*-nitrobenzyl-containing site.

We next explored the guide function of TOPO-crRNA in a DNA cleavage assay (**Fig. 2e**). Unmodified crRNA-*VEGFA* retained its activity after either 440 nm blue-light irradiation alone or sequential 440 nm/365 nm irradiation, indicating that Cas9-mediated cleavage was not affected by irradiation. However, the activity of crRNA-*VEGFA*-1 was retained after 440 nm exposure but completely abolished following subsequent 365 nm irradiation, consistent with the previous RNA fragmentation results and the rationale that the two short RNA fragments were insufficient to initiate Cas9 editing. On the other hand, TOPO-crRNA-*VEGFA*-1 exhibited the intended signal response. Without irradiation, the Q-shaped architecture completely suppressed Cas9-mediated cleavage, providing an excellent basis for the editing-OFF state. The activation signal 1 -- 440 nm exposure induced ring opening and restored guide activity, yielding readily detectable DNA cleavage products and establishing the OFF-to-ON transition. Subsequent application of signal 2 (365 nm irradiation for 3 minutes) completely eliminated any detectable cleavage activity, establishing the required rapid ON-to-OFF transition. Together, these results establish that two sequential light-triggered structural changes in a single Q-shaped TOPO-crRNA can first restore and then terminate Cas9-mediated DNA cleavage, defining an OFF-ON-OFF activity window.

Building on the endpoint assays, we next investigated whether sequential light inputs could dynamically modulate Cas9-mediated DNA cleavage during an ongoing reaction (**Fig. 2f,g**). Irradiation at 440 nm was applied at the start of the cleavage reaction (*t* = 0), followed by 365 nm irradiation at 10 min (*t* = 10 min). The unirradiated control predominantly retained the full-length DNA substrate, whereas 440 nm activation induced ring opening and restored Cas9-mediated cleavage (39%). Applying 365 nm irradiation at the 10 min time point produced less cleavage than 440 nm activation alone (28%) (**Fig. 2f**), indicating that signal 2 induced guide fragmentation, thereby interrupting subsequent DNA cleavage (**Fig. 2d,e**). Together, these experiments demonstrate that signal 1 can initiate TOPO-crRNA-mediated cleavage on demand, whereas signal 2 can be applied at a selected time to limit further cleavage, thereby defining a tunable window of Cas9 activity.

### Temporal control of dual-wavelength-responsive TOPO-crRNA during zebrafish embryonic development

We selected zebrafish as a vertebrate model to evaluate TOPO-crRNA-mediated genome editing *in vivo*, targeting *slc45a2* (**Fig. 3**). Slc45a2 supports melanin synthesis by regulating melanosomal pH, and its loss produces readily visible pigmentation defects, ranging from reddish eyes and reduced body pigmentation to albinism.^[41,42]^ Consistent with this conserved function, depletion of SLC45A2 in human pigmented melanoma cells reduces melanin production and acidifies melanosomes; pathogenic variants in the human gene cause oculocutaneous albinism type 4 (OCA4).^[41,43]^ Thus, *slc45a2* offers both an easily scored phenotypic readout of editing in individual embryos and a biologically relevant target for testing how the timing of Cas9 activation and termination shapes developmental outcomes.^[44]^

**Fig. 3.**
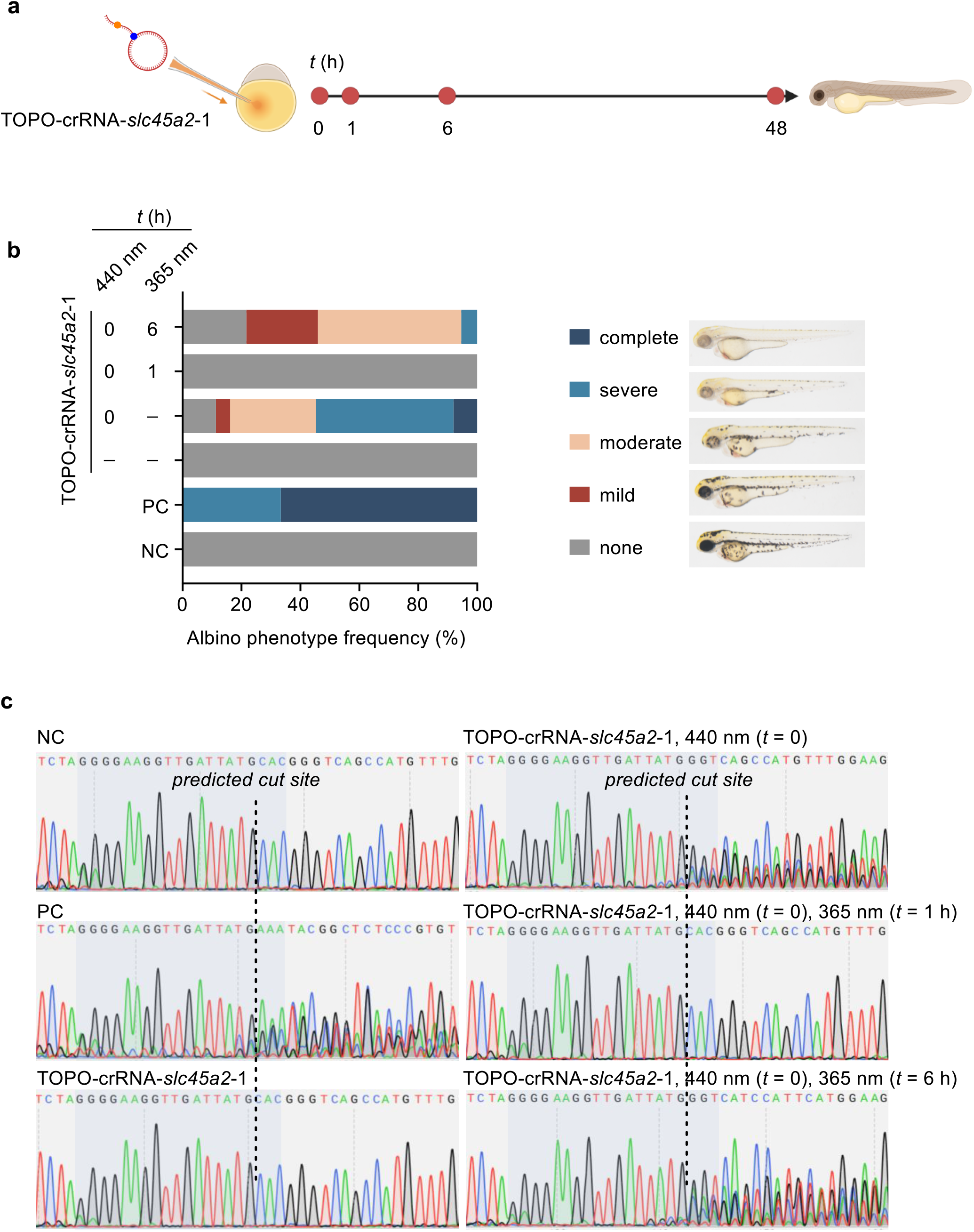
Temporal control of Cas9-mediated *slc45a2* editing in zebrafish embryos using dual-wavelength-responsive TOPO-crRNA. **a**, Schematic of RNP delivery and sequential irradiation during zebrafish embryonic development. RNPs comprising TOPO-crRNA-*slc45a2*-1/tracrRNA (40 fmol) and Cas9 (1.32 ng) were microinjected into one-cell-stage embryos. Where indicated, irradiation at 440 nm was applied immediately after injection (*t* = 0; 60 mW·cm^-2^ for 2 minutes), followed by irradiation at 365 nm at *t* = 1 or 6 hours (40 mW·cm^-2^ for 5 minutes). Pigmentation was assessed 48 hours after injection. **b**, Distribution of pigmentation phenotypes. Embryos were classified into five categories according to the severity of pigment loss: none, mild, moderate, severe and complete. Stacked bars show the percentage of embryos assigned to each category, and representative images are shown on the right. Irradiation timing is indicated beside each bar; “−” denotes no irradiation. *n* = 24– 89 individual embryos per group. **c**, Representative Sanger sequencing chromatograms of PCR products spanning the *slc45a2* target site in the indicated groups. Negative control (NC): untreated embryos; positive control (PC): embryos injected with RNPs containing unmodified crRNA-*slc45a2*.

We prepared TOPO-crRNA-*slc45a2*-1 from the solid-phase-synthesized linear precursor, crRNA-*slc45a2*-1 (**Fig. S2**), and assembled it with tracrRNA and Cas9 protein into ribonucleoprotein complexes (RNPs) (**Table S8**). The RNPs were then microinjected into one-cell-stage zebrafish embryos, which were imaged, classified by pigmentation severity, and counted after the indicated treatments 48 hours after injection (**Fig. 3a**).

Albinism was classified into five categories according to the severity of hypopigmentation: none, mild, moderate, severe, or complete (**Fig. 3b**). As expected, no apparent albino phenotype was observed in embryos receiving TOPO-crRNA-containing RNPs alone, consistent with low background editing in the DNA cleavage assay (**Fig. 2e, Figs. S3** and **S4**). In contrast, most embryos irradiated at 440 nm after injection developed moderate or severe hypopigmentation, and some exhibited complete albinism, as observed in the positive-control group receiving unmodified crRNA targeting *slc45a2* (**Fig. 3b**). These findings demonstrate that TOPO-crRNA-mediated editing could be efficiently activated *in vivo*.

To assess whether the timing of guide inactivation affected developmental outcomes, we applied 365 nm irradiation either 1 or 6 hours after activation at 440 nm (**Fig. 3a**). No apparent hypopigmentation was observed when the second signal was delivered after 1 hour. When irradiation was delayed until 6 hours after activation, around the gastrulation stage, most embryos exhibited mild or moderate hypopigmentation, but none showed complete albinism (**Fig. 3b**). The difference in phenotype severity between these time points underscores the spatiotemporal regulation of gene expression during embryonic development. Accordingly, the ability to initiate and terminate perturbation of a specific gene on demand could help resolve its functions at distinct developmental stages and potentially guide the production of desired phenotypes — an attribute of particular interest for modern ornamental fish breeding.^[45]^ Furthermore, Sanger sequencing (**Fig. 3c**) and T7 endonuclease I (T7E1) analysis (**Fig. S5**) detected changes at the *slc45a2* target locus, providing indisputable molecular support for the observed pigmentation phenotypes.

We examined three predicted off-target sites to assess the potential effect of TOPO-crRNA on editing specificity. Candidate sites for the *slc45a2*-targeting guide were identified using CRISPOR and prioritized by CFD score; the selected sites included one exonic locus (**Figs. S6** and **S7**).^[46]^ At the highest-ranked site (off-target 1), Sanger sequencing revealed considerable overlapping peaks near the predicted cleavage position in the positive-control group receiving unmodified crRNA targeting *slc45a2*. In contrast, neither TOPO-crRNA-*slc45a2*-1 group — whether activated at 440 nm alone or additionally irradiated at 365 nm after 6 hours — showed obvious peak overlap at this site (**Fig. S7a**). No obvious overlapping peaks were detected at off-target 2 or 3 in any group (**Fig. S7b,c**). Taken together, our results establish TOPO-crRNA as an effective platform for temporally controlled CRISPR/Cas activation and inactivation, with the potential to limit off-target editing by restricting the duration of Cas9 activity.

### Construction and *in vitro* control of small-molecule/light-responsive TOPO-crRNA

Having established sequential activation and inactivation using two wavelengths, we sought to replace the activating light input with a chemical stimulus, thereby developing a chemical-optical OFF-ON-OFF CRISPR/Cas9 system controlled by two physically orthogonal signals (**Fig. 1b**). Small-molecule triggers offer flexibility in dose and administration timing, together with the potential for localized or tissue-selective activation through local injection or targeted delivery. Our previous work established a bioorthogonal chemical deprenylation in which the *N*-oxoammonium salt (**^+^N=O**) removes the side chain of *N*^6^-isopentenyladenosine (i^6^A), restoring the adenosine structure and its function in both cells and *Arabidopsis thaliana*.^[47–50]^ The isopentenyl substituent is an alkyl modification compatible with conventional phosphoramidite chemistry but lacks a suitable handle for subsequent conjugation. We therefore designed a new nucleoside named *N*^6^-(<u>p</u>ropargyloxy<u>b</u>utenyl)adenosine (**A^PB^**) incorporating a terminal alkyne (**Fig. 4a**). Treatment of this nucleoside with **^+^N=O** generated adenosine, as detected by thin-layer chromatography (TLC) and mass spectrometry, supporting the intended side-chain removal reaction (**Fig. S8**). The corresponding phosphoramidite was then readily prepared without requiring the elaborate protection-deprotection sequences used in previous examples.^[51]^ Subsequent solid-phase synthesis enabled site-specific incorporation of the **A^PB^**-derived responsive units together with the 365-nm-cleavable **L** module into crRNA, integrating chemical activation and photoinactivation within a single guide.

**Fig. 4.**
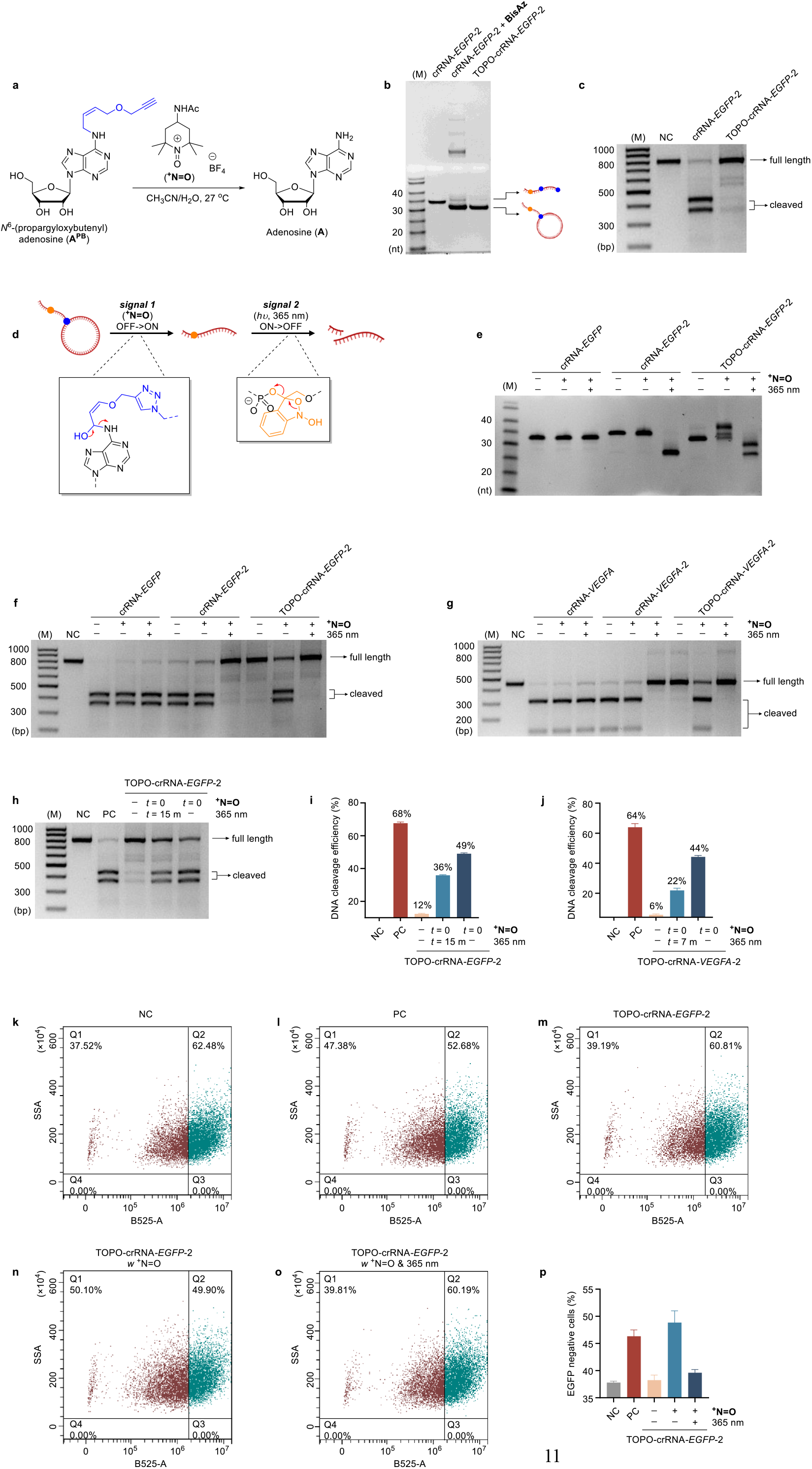
Construction, sequential in vitro regulation and cellular validation of small-molecule/light-responsive TOPO-crRNA. **a**, Model nucleoside reaction illustrating **^+^N=O**-mediated conversion of *N*^6^-(propargyloxybutenyl)adenosine (**A^PB^**) to adenosine (**A**) in CH3CN/H2O (1/2) at 27 °C. **b**, Denaturing PAGE analysis of modified linear crRNA-*EGFP*-2, the reaction mixture obtained after click-mediated cyclization with **BisAz**, and purified TOPO-crRNA-*EGFP*-2. **c**, *In vitro* DNA cleavage assay comparing the activities of crRNA-*EGFP*-2 and TOPO-crRNA-*EGFP*-2 toward the *EGFP* substrate. **d**, Schematic and chemical basis of sequential regulation by **^+^N=O** and light. **e**, Denaturing PAGE analysis of crRNA-*EGFP*, crRNA-*EGFP*-2 and TOPO-crRNA-*EGFP*-2 without stimulation, after **^+^N=O** treatment, or after **^+^N=O** treatment followed by irradiation at 365 nm. **f**,**g**, Corresponding DNA cleavage assays for *EGFP* (**f**) and *VEGFA* (**g**) using the indicated guides. **h**, Temporal intervention during an ongoing *EGFP* cleavage reaction. TOPO-crRNA-*EGFP*-2 was activated with **^+^N=O** at *t* = 0, followed, where indicated, by irradiation at 365 nm at *t* = 15 min. **i**,**j**, Quantification of DNA cleavage in the *EGFP* (**i**) and *VEGFA* (**j**) assays. The termination signal was applied at *t* = 15 min for *EGFP* and *t* = 7 min for *VEGFA*. M: standard RNA/DNA marker; negative control (NC): untreated target DNA substrate; positive control (PC): target DNA treated with Cas9/crRNA-*EGFP*-2 (or crRNA-*VEGFA*-2) /tracrRNA. **k**–**o**, Representative flow cytometry plots of HEK293T-EGFP-Cas9 cells analyzed 48 hours after lipid-mediated transfection of crRNA/tracrRNA duplexes. Conditions comprise the negative control (NC): untreated cells (**k**), positive control (PC): transfected with crRNA-*EGFP*-2/tracrRNA (**l**), transfected with untreated TOPO-crRNA-*EGFP*-2/tracrRNA (**m**), transfected with **^+^N=O**-treated TOPO-crRNA-*EGFP*-2/tracrRNA (**n**), and transfected with duplexes of tracrRNA and TOPO-crRNA-*EGFP*-2 that had been treated sequentially with **^+^N=O** and 365 nm irradiation (**o**). **p**, Quantification of *EGFP*-negative cells under the conditions shown in (**k)**-(**o**). Data in (**i**) and (**j**) are presented as the mean ± SEM (*n* = 3); DNA cleavage efficiency (%) was calculated according to Ref. [23]; data in (**p**) are presented as the mean ± SD (*n* = 4 independent experiments). “+” and “−” indicate the presence and absence of the specified treatment, respectively.

To assess applicability across different target sequences, we prepared two modified linear crRNAs, each containing two **A^VT^** units and one photocleavable **L** linker, targeting the exogenous *EGFP* gene and the endogenous *VEGFA* gene. These constructs were designated crRNA-*EGFP*-2 and crRNA-*VEGFA*-2, respectively (**Table S1**). Both guides retained the ability to direct Cas9-mediated cleavage of their corresponding DNA substrates, demonstrating that the modifications preserved guide function across both target sequences (**Fig. S9**). The linear precursors were subsequently cyclized through click reactions with **BisAz** to yield TOPO-crRNA-*EGFP*-2 and TOPO-crRNA-*VEGFA*-2 (**Fig. 4b; Fig. S10a**), with the expected molecular masses confirmed by mass spectrometry (**Figs. S38** and **S39**). Whereas the modified linear guides retained cleavage activity, neither Q-shaped TOPO-crRNA supported detectable cleavage under the assay conditions (**Fig. 4c; Fig. S10b**), consistent with the dual-wavelength configuration. Together, these findings support the topological constraint as the principal determinant of initial activity suppression, rather than an inhibitory effect specific to a particular stimulus-responsive modification.

We subsequently examined the structural and functional responses to chemical activation (signal 1) followed by irradiation at 365 nm (signal 2) (**Figs. 1b and 4d-g; Fig. S12**). As expected, unmodified crRNA-*EGFP* showed no apparent fragmentation following **^+^N=O** treatment, either alone or followed by irradiation. In contrast, crRNA-*EGFP*-2 migrated slightly faster after **^+^N=O** treatment, consistent with removal of the responsive substituent. For both TOPO-crRNA constructs, increasing the amount of **^+^N=O** progressively promoted ring opening, as indicated by the accumulation of slower-migrating linear products (**Fig. S11**).

Subsequent irradiation at 365 nm generated shorter RNA fragments from both the modified linear guides and the chemically activated TOPO-crRNAs (**Fig. 4e; Fig. S12**). Importantly, chemical activation alone did not induce the fragmentation characteristic of photocleavage at the *o*-nitrobenzyl-based **L** linker. These results support the compatibility of the two response modules, allowing chemical ring opening to restore the linear guide while preserving the backbone-cleavage site for subsequent photoinactivation.

The DNA cleavage assays perfectly corroborated the structural responses observed by PAGE (**Fig. 4f,g**). Unmodified crRNA-*EGFP* retained its activity after **^+^N=O** treatment, either alone or followed by 365 nm irradiation, indicating that these treatments did not nonspecifically impair guide function (**Fig. 4f**). Modified linear crRNA-*EGFP*-2 likewise retained activity after chemical treatment but lost detectable cleavage activity following subsequent irradiation, consistent with the observed fragmentation of the guide strand. Untreated TOPO-crRNA-*EGFP*-2 did not support detectable DNA cleavage, whereas **^+^N=O**-induced ring opening restored its ability to direct Cas9-mediated cleavage. Subsequent irradiation at 365 nm again abolished detectable cleavage activity, completing the OFF-to-ON-to-OFF sequence (**Fig. 4f**). TOPO-crRNA-*VEGFA*-2 exhibited the same response with its corresponding DNA substrate (**Fig. 4g**). Thus, reproducing sequential activation and inactivation by replacing the light-responsive activation module with a chemically responsive module supports a general design principle: stimulus recognition can be varied while retaining the same topology-based inhibition and backbone-cleavage-mediated shutdown mechanisms. This architecture therefore provides a basis for incorporating additional responsive linkers without redesigning the core OFF-ON-OFF control framework.

We next investigated whether the chemical-optical configuration could interrupt an ongoing Cas9-mediated DNA cleavage reaction (**Fig. 4h**–**j**). TOPO-crRNA-*EGFP*-2 was activated with **^+^N=O** to initiate cleavage, followed by irradiation at 365 nm after 15 min (**Fig. 4h**). The unstimulated guide yielded only 12% cleavage, whereas chemical activation increased cleavage efficiency to 49%. Applying the photoinactivation signal at 15 min reduced the endpoint cleavage efficiency to 36%, demonstrating that the termination input restricted further cleavage after activation (**Fig. 4i**). A similar response was observed with TOPO-crRNA-*VEGFA*-2: irradiation at 7 min yielded 22% cleavage, compared with 44% without subsequent irradiation (**Fig. 4j; Fig. S13**). Together, these results demonstrate that a photoinactivation signal delivered at a selected time can intervene in an ongoing chemically activated reaction, providing temporal control over cumulative Cas9-mediated DNA cleavage.

### Cellular validation of small-molecule/light-responsive TOPO-crRNA

We next evaluated the cellular functionality of the small-molecule/light-responsive guides in HEK293T cells stably expressing EGFP and Cas9 (HEK293T-EGFP-Cas9; **Fig. 4k**–**p**). Following the indicated chemical and optical pretreatments, crRNA/tracrRNA duplexes were delivered by lipid-mediated transfection, and EGFP expression was assessed by flow cytometry 48 hours later. The EGFP-negative fraction was 37.8% in the untransfected control and 38.2% in cells receiving untreated TOPO-crRNA-*EGFP*-2, consistent with low basal guide activity. Pretreatment with **^+^N=O** increased this fraction to 48.9%, supporting chemical restoration of guide activity and the associated reduction in EGFP expression. By contrast, sequential treatment with **^+^N=O** and 365 nm irradiation before transfection yielded an EGFP-negative fraction of 39.6%, close to that observed with the untreated guide and consistent with photoinactivation. These results support the cellular applicability of the chemical-optical TOPO-crRNA strategy, demonstrating that the stimulus-defined guide states produce distinct functional outputs after cellular delivery. They also provide an experimental foundation for exploring this regulatory framework in tissues and, ultimately, whole-organism systems, including plant and animal models.

## Discussion and conclusion

Controlling irreversible genome editing requires more than an inducible start: it requires a means of terminating further nuclease activity without reversing the intended genetic change. TOPO-crRNA addresses this distinction by encoding an initially constrained state, an active intermediate and a terminally fragmented state within one guide. Conceptually, this extends RNA topology engineering from controlling access to activity towards programming an ordered sequence of functional states, making guide architecture a means of specifying both boundaries of a Cas9 activity window.

The mechanistic distinction lies in separating topological release from backbone disruption. Modified linear precursors retained activity, whereas cyclization suppressed cleavage across the tested constructs; stimulus-induced ring opening restored activity, and subsequent fragmentation abolished detectable cleavage in endpoint assays. This structure-function relationship supports topology, rather than the responsive substituents alone, as the principal determinant of initial inhibition. Compatibility with both optical and chemical activation further suggests that stimulus recognition can be varied while retaining the underlying regulatory architecture. These findings refine the guide-masking paradigm: suppression need not depend solely on blocking individual base-pairing interactions but can arise from constraining the organization of the guide as a whole. The relative contributions of impaired target pairing and altered Cas9 assembly nevertheless remain to be resolved.

Previous photocaging, crosslinking and fragmentation strategies established control over individual transitions,^[10,23,24,26]^ while dual-wavelength Cas9 and dual-stimulus Cas12a systems demonstrated sequential regulation.^[28,38]^ TOPO-crRNA builds on these precedents by combining a releasable circular constraint with a separately addressable backbone-cleavage site, without Cas9 engineering or complementary protector strands. Its contribution is therefore an architectural framework for combining activation and termination chemistries, rather than sequential regulation alone. Broader sequence testing will establish how consistently this framework transfers between targets.

Ultimately, TOPO-crRNA positions guide architecture as a programmable interface between stimulus recognition and nuclease function. Extending this framework to additional triggers, longer-wavelength cleavage modules and targeted delivery could connect molecular timing with biological context. Its broader significance lies in treating activation and termination as jointly designed properties of an editing reagent, rather than separate interventions imposed on an otherwise continuously active system.

## Methods

### Chemical synthesis

Detailed synthetic procedures are provided in the Supplementary Information.

### Preparation of TOPO-crRNA

In a 1.5 mL nuclease-free microcentrifuge tube, DMSO (107.1 µL), 2 M TEAA buffer (pH 7.0, 4.0 µL), 100 mM MgCl2 (2.0 µL), nuclease-free water (46.1 µL), small-molecule/light dual-responsive or dual-wavelength light-responsive linear crRNA (100 µM, 30.0 µL), 1,4-bis(azidomethyl)benzene (**BisAz**) solution (0.75 mM in H2O/DMSO/*t*-BuOH, 4:3:1, 4.8 µL), freshly prepared ascorbic acid (125 mM, 4.0 µL), and CuSO4/THPTA solution (250 mM each in 55% DMSO/H2O, 2.0 µL) were mixed to a total volume of 200 µL (55% DMSO/H2O). The reaction was incubated at 37 °C overnight in a metal bath. The mixture was subjected to ethanol precipitation by adding sodium acetate (3 M, pH 5.2, 10% of the volume), glycogen (1 µL, 10 mg/mL), and anhydrous ethanol (3.6× volume). After incubation at −80 °C for 2 hrs and centrifugation (15,000 rpm, 4 °C, 30 min), the supernatant was removed. The pellet was washed twice with 75% ethanol, with centrifugation at 15,000 rpm and 4 °C for 5 min after each wash, air-dried for 5–7 min, and reconstituted in nuclease-free water. The crude crRNA was purified by 10% denaturing PAGE (7 M urea); target bands were aligned via stained reference lanes, excised from unstained sample lanes, crushed, and soaked in 1× TBE at 55 °C overnight. After filtration, the eluate was precipitated with ethanol as described above, and the resulting TOPO-crRNA pellet was resuspended in nuclease-free water or duplex buffer for denaturing PAGE analysis. All tools were treated with RNase decontamination spray, and sample lanes remained unstained and unexposed to UV light.

### Sequential irradiation-mediated control of crRNA topology

Native crRNA, crRNA-*VEGFA*-1, and TOPO-crRNA-*VEGFA*-1 (10 µM each) were diluted to 2 µM with nuclease-free water. The tubes were opened and placed in a parallel photoreactor for irradiation under two conditions: (1) 440 nm blue light (18 W, 3 min) and (2) sequential 440 nm blue light (18 W, 3 min) followed by 365 nm UV light (18 W, 3 min). A 10 pmol aliquot of each crRNA was mixed with 2× RNA loading buffer to 1× and analyzed by 10% denaturing PAGE (7 M urea) for photocleavage.

### *In vitro* DNA cleavage assays of dual-wavelength-responsive crRNA

In a 0.6 mL nuclease-free microcentrifuge tube, 10 pmol of crRNA, 10 pmol of tracrRNA, 1 µL of 10× NEBuffer^TM^ r3.1, 1 µL of 10 µM SpyCas9, 1 µL of *VEGFA* DNA substrate (100 ng/µL), and water were combined to a total volume of 10 µL. For the light-treated groups, crRNA was pretreated with blue light or sequential blue light and UV irradiation as described in the section “Sequential irradiation-mediated control of crRNA topology” before assembly. For the TOPO-crRNA light-inactivation group, after 440 nm light activation, the tube was opened 10 min after reaction initiation and transferred to a parallel photoreactor for 365 nm UV irradiation (18 W, 3 min). All reaction mixtures were incubated in a metal bath at 37 °C for 1 hr. The reaction was terminated by adding 1 µL of proteinase K (20 mg/mL), followed by incubation at 55 °C for 10 min and heating at 95 °C for 5 min to inactivate the enzyme. After adding 6× DNA loading buffer to a final concentration of 1×, the samples were separated by 2% agarose gel electrophoresis and imaged using an imaging system. Band intensities were quantified using ImageJ and analyzed using GraphPad Prism.

### Temporal control assays of dual-wavelength-responsive TOPO-crRNA in zebrafish embryos

#### Zebrafish maintenance and microinjection

Adult zebrafish were maintained at 28.5 °C (14 hrs light/10 hrs dark), and fertilized eggs were obtained by natural spawning. Zebrafish experiments were approved by the Ethical Review Committee of the Institute of Hematology, Chinese Academy of Medical Sciences. All procedures adhered to institutional guidelines for the care and use of laboratory animals. RNP complexes were microinjected into one-cell-stage embryos using an MPPI-3 Pressure Injector (Applied Scientific Instrumentation). Injected embryos were incubated in fish water at 28.5 °C.

#### Phenotype quantification

At 48 hrs post-injection, embryos were observed under a stereomicroscope. After removing dead and unhatched embryos, the remaining embryos were anesthetized and oriented laterally for bright-field imaging. Albinism was graded into five levels (none, mild, moderate, severe, and complete).

#### Optimization of TOPO-crRNA-RNP injection conditions

Two RNP dosages (1.7 nL containing 25 fmol crRNA/tracrRNA and 0.83 ng Cas9; 2.7 nL containing 40 fmol and 1.32 ng Cas9) were microinjected into embryos. Wild-type crRNA-*slc45a2* RNP served as the positive control. The TOPO-crRNA-*slc45a2*-1 group was divided into dark and blue-light activation (440 nm, 60 mW/cm^2^, 2 min) groups. Phenotypes were assessed at 48 h post-injection.

#### Time-resolved gene editing assays

Embryos were injected with RNP complexes (40 fmol crRNA/tracrRNA and 1.32 ng Cas9). Eight groups were established: three controls (NC, 440 nm, and 440 nm + 365 nm light controls), one positive control (unmodified crRNA-*slc45a2*), and four experimental groups. The TOPO-crRNA-*slc45a2*-1 groups included: (1) dark; (2) 440 nm blue light (60 mW/cm^2^, 2 min); (3) 440 nm followed by 365 nm UV (40 mW/cm^2^, 5 min) at 1 hr; and (4) 440 nm followed by 365 nm UV at 6 hrs. Phenotypes were assessed at 48 hrs post-injection.

#### Genomic DNA extraction, Sanger sequencing, and T7E1 assay

Genomic DNA was extracted from individual embryos (≥4 per group) using NaOH lysis and Tris-HCl neutralization. The *slc45a2* target fragment was PCR-amplified, purified, and Sanger-sequenced. Purified fragments were subjected to the T7E1 assay (37 °C for 15 min) and analyzed by 2% agarose gel electrophoresis.

### Prediction and Sanger sequencing validation of off-target sites

#### Off-target site prediction and primer design

CRISPOR was used with *Danio rerio* (GRCz11/danRer11) to predict genome-wide off-target sites. Results were sorted by cfdOfftargetScore in descending order, and the top two sites plus one additional exonic site were selected (off-target 1–3). The coordinates were entered into the UCSC Genome Browser (danRer11), and each region was extended 400 bp upstream and downstream (823 bp total). Sequences were retrieved using “Get DNA” and used for PCR primer design. Primer specificity was verified via UCSC, and sequences are listed in Table S1.

#### PCR amplification and Sanger sequencing

Genomic DNA from four embryos per group was pooled in equal volumes. The analysis included one wild-type control, one positive control (unmodified linear crRNA), and two experimental groups subjected to 440 nm irradiation alone or 440 nm followed by 365 nm UV irradiation at 6 hrs. The three off-target sites were PCR-amplified using specific primers, and the products were purified and Sanger-sequenced with the forward primer to position the target site near the middle of the read.

Chromatograms were compared with the wild-type control; overlapping peaks indicated positive indel mutations, whereas clean single peaks indicated no significant indels.

### ^+^N=O-induced ring opening of TOPO-crRNAs

TOPO-crRNA-*EGFP*-2 or TOPO-crRNA-*VEGFA*-2 (10 µM) was mixed with nuclease-free water and freshly prepared **^+^N=O** solution (0.25 or 2.5 mM) in a 0.6 mL nuclease-free microcentrifuge tube, resulting in a final crRNA concentration of 2 µM and the indicated molar ratio. After incubation at room temperature for 20 min, an aliquot containing 10 pmol (119 ng) of crRNA was mixed with 2× RNA loading buffer to a final concentration of 1× and analyzed by 10% denaturing PAGE (7 M urea). The **^+^N=O** solution was freshly prepared in nuclease-free water immediately before use.

### ^+^N=O treatment and photocleavage of small-molecule/light-responsive crRNA

Native crRNA, crRNA-*EGFP*-2/crRNA-*VEGFA*-2, and TOPO-crRNA-*EGFP*-2/TOPO-crRNA-*VEGFA*-2 (10 µM each) were mixed with nuclease-free water and freshly prepared **^+^N=O** (2.5 mM) in nuclease-free microcentrifuge tubes to achieve a final crRNA concentration of 2 µM and a 125-fold molar excess of **^+^N=O**. After a 20 min incubation at room temperature, one group was irradiated with 365 nm UV light (18 W, 3 min) in a parallel photoreactor, while the other served as the non-irradiated control. A 10 pmol aliquot of each sample was analyzed by 10% denaturing PAGE (7 M urea).

### *In vitro* DNA cleavage assays of small-molecule/light-responsive crRNAs

DNA cleavage assays were performed in 0.6 mL nuclease-free microcentrifuge tubes. For *EGFP*, 10 pmol of crRNA and 10 pmol of tracrRNA were mixed with water to a final volume of 5 µL, heated at 95 °C for 5 min, and cooled for 5 min to form duplexes; 1 µL of 10× NEBuffer^TM^ r3.1, 1 µL of 10 µM SpyCas9, and water to a final volume of 9 µL were added and incubated for 30 min for RNP assembly, followed by the addition of 1 µL of *EGFP* DNA substrate (100 ng/µL) and incubation at 37 °C for 1 hr. For *VEGFA*, 10 pmol of crRNA, 10 pmol of tracrRNA, 1 µL of 10× NEBuffer^TM^ r3.1, 1 µL of 10 µM SpyCas9, 1 µL of *VEGFA* DNA substrate (100 ng/µL), and water to a final volume of 10 µL were combined and incubated at 37 °C for 30 min. For the small-molecule activation and photocleavage groups, TOPO-crRNA was pretreated with **^+^N=O** and then UV-irradiated as described above prior to RNP assembly. For the photoinactivation groups, the samples were irradiated with 365 nm UV light (18 W, 3 min) at 15 min (for *EGFP*) or 7 min (for *VEGFA*) after reaction initiation (**^+^N=O** activation), followed by incubation to the respective 1 hr or 30 min endpoints. The reactions were then terminated, followed by electrophoresis and imaging as described above.

### Intracellular *EGFP* gene editing mediated by small-molecule/light-responsive TOPO-crRNA

#### Cell culture and seeding

HEK293T cells stably expressing EGFP and Cas9 were cultured in high-glucose DMEM complete medium. For transfection, cells were seeded in 12-well plates precoated with poly-*L*-lysine.

#### Treatment of crRNAs and cell transfection

Linear or TOPO-crRNA (20 pmol) was annealed with tracrRNA (20 pmol) and transfected into 50% confluent cells using Lipofectamine 3000 (2 µL/well). For the small-molecule-responsive group, TOPO-crRNA was pretreated with 125 equiv of **^+^N=O** for 20 min. For the dual-modulated group, the **^+^N=O**-treated crRNA was further irradiated with 365 nm UV light (18 W, 3 min) in a parallel photoreactor. The medium was refreshed 6 hrs post-transfection.

#### Flow cytometric analysis of EGFP expression and gene editing efficiency

Cells were harvested at 48 hrs post-transfection. EGFP fluorescence was measured by flow cytometry (525 nm channel) with untreated cells as the blank control. Data were analyzed using CytExpert and plotted with GraphPad Prism to evaluate gene editing efficiency.

## Data availability

The data supporting the findings of this study are available in the Article and its Supplementary Information, including oligonucleotide sequences, full-size gel images, and NMR and mass spectra.

## Author contributions

C.-L. L.: Data curation, Formal analysis, Investigation, Visualization, Writing - Original Draft; W.-D. C.: Data curation, Formal analysis, Investigation; P. S.: Data curation, Formal analysis, Investigation; L. L.: Funding acquisition, Supervision; L. W.: Funding acquisition, Supervision; L. C.: Conceptualization, Funding acquisition, Project administration, Supervision, Writing - Original Draft, Writing - Review & Editing;

## Ethics statement

The zebrafish study was approved by the Ethical Review Committee of the State Key Laboratory of Experimental Hematology, National Clinical Research Center for Blood Diseases, Institute of Hematology & Blood Diseases Hospital, Chinese Academy of Medical Sciences & Peking Union Medical College, China.

## Acknowledgements

This work was supported by the National Key R&D Program of China (2025YFA0920900), Strategic Priority Research Program of the Chinese Academy of Sciences (XDB0960103), Beijing National Laboratory for Molecular Sciences (BNLMS-CXTD-202202), the State Key Laboratory of Natural and Biomimetic Drugs of Peking University (KF2025013) and the National Natural Science Foundation of China (22537005, 22271291, and 22527901 through the National Major Research Instrumentation Program).

