## Supplementary material for "Topologically orchestrated crRNA enables sequential activation and inactivation of CRISPR/Cas9 editing": SI

* Corresponding authors: Liang Cheng, chengl@iccas.ac.cn; Lu Wang, wanglu1@ihcams.ac.cn

### Contents



1. General information ... S3
2. Chemical Synthesis ... S5
3. Supplementary Figures ... S20
4. Supplementary Tables ... S34
5. NMR and Mass Spectra ... S41
6. Mass Spectra of TOPO-crRNAs ... S68
7. Supplementary References ... S70

### 1. General information

Unless otherwise noted, all reagents were obtained from commercial suppliers and used without further purification. crRNAs were synthesized by GenScript (Nanjing, China), and primers by Sangon Biotech (Shanghai) Co., Ltd. tracrRNA and Nuclease-Free Duplex Buffer were sourced from IDT. Reagents from Beyotime included 5× TBE, 50× TAE, 3 M NaOAc (pH 5.2), DNA/RNA Loading Buffer (2×, for denaturing PAGE), 6× DNA Loading Buffer, Nuclease-Free Water, Small RNA Ladder, urea, 2× Easy-Load PCR Master Mix, and nuclease/nucleic acid decontamination reagent. The pEGFP-N1 plasmid was purchased from Miaoling Biotechnology (Wuhan, China). NEBuffer™ r3.1 was obtained from New England Biolabs (NEB); proteinase K from TransGen Biotech; the Genomic DNA Extraction Kit from Tiangen Biotech; the Cycle-Pure Kit from Omega Bio-Tek; and DNA Ladder, Ultra GelRed (10,000×), and T7 Endonuclease I from Vazyme. 40% (w/v) acrylamide/bis-acrylamide stock solution (19:1) and agarose were purchased from Solarbio and Tsingke, respectively. HEK293T cells stably expressing EGFP and Cas9 were obtained from Ubigene Biosciences (Guangzhou, China), and poly-*L*-lysine from Servicebio (Wuhan, China). High-glucose DMEM, Gibco Opti-MEM™ I, and fetal bovine serum (Cat. No. A5256701) were obtained from Gibco (Thermo Fisher Scientific). Lipofectamine 3000 and TrueCut™ Cas9 Protein v2 (Cat. No. A36497, used for zebrafish experiments) were purchased from Thermo Fisher Scientific. Fish water was prepared with 3.5 g/L sodium chloride, 0.05 g/L potassium chloride, 0.1 g/L calcium chloride, 0.25 g/L sodium bicarbonate (pH 7.0). The anesthetic tricaine was purchased from Sigma-Aldrich (Cat. No. A5040). The plasmid encoding SpyCas9 (Plasmid #62933) was used for SpyCas9 expression in *E. coli* Rosetta (DE3). Both SpyCas9 protein and 1,4-bis(azidomethyl)benzene were prepared by Dr. Y.-J. Sun, with detailed procedures described in our previous work.[1]

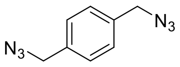


1,4-bis(azidomethyl)benzene (**BisAz**)

The $^{1}H$, $^{13}C$, and $^{31}P$ NMR spectra were recorded on Bruker 300, 400, or 500 MHz spectrometers. Mass spectra were acquired on a Thermo Fisher Scientific Exactive or a Bruker Solarix mass spectrometer, and the TOPO-crRNAs were analyzed by Sangon Biotech (Shanghai) Co., Ltd. using electrospray ionization mass spectrometry (ESI-MS). Other equipment included a parallel photoreactor (Huashi Green Instrument Workshop), a 365 nm UV lamp (Zhongshan Tiandou Lighting Electrical Appliance Factory, Taobao), and a blue LED lamp (Kessil PR160L; 440 nm, 19 V, 40 W). RNA concentration was measured using a NanoDrop One spectrophotometer (Thermo Fisher Scientific, ND-1000), and gel imaging was performed on a Tanon 5200 Multi Fluorescence Imager. A CytoFLEX flow cytometer (Cat. No. A00-1-1102) was purchased from Beckman Coulter.

Zebrafish embryos were microinjected with an MPPI-3 pressure microinjector (Applied Scientific Instrumentation, USA) equipped with borosilicate glass capillaries (TW100F-4, World Precision Instruments, USA).

### 2. Chemical Synthesis

#### 2.1 Synthesis of Blue-Light-Responsive Phosphoramidite Monomers

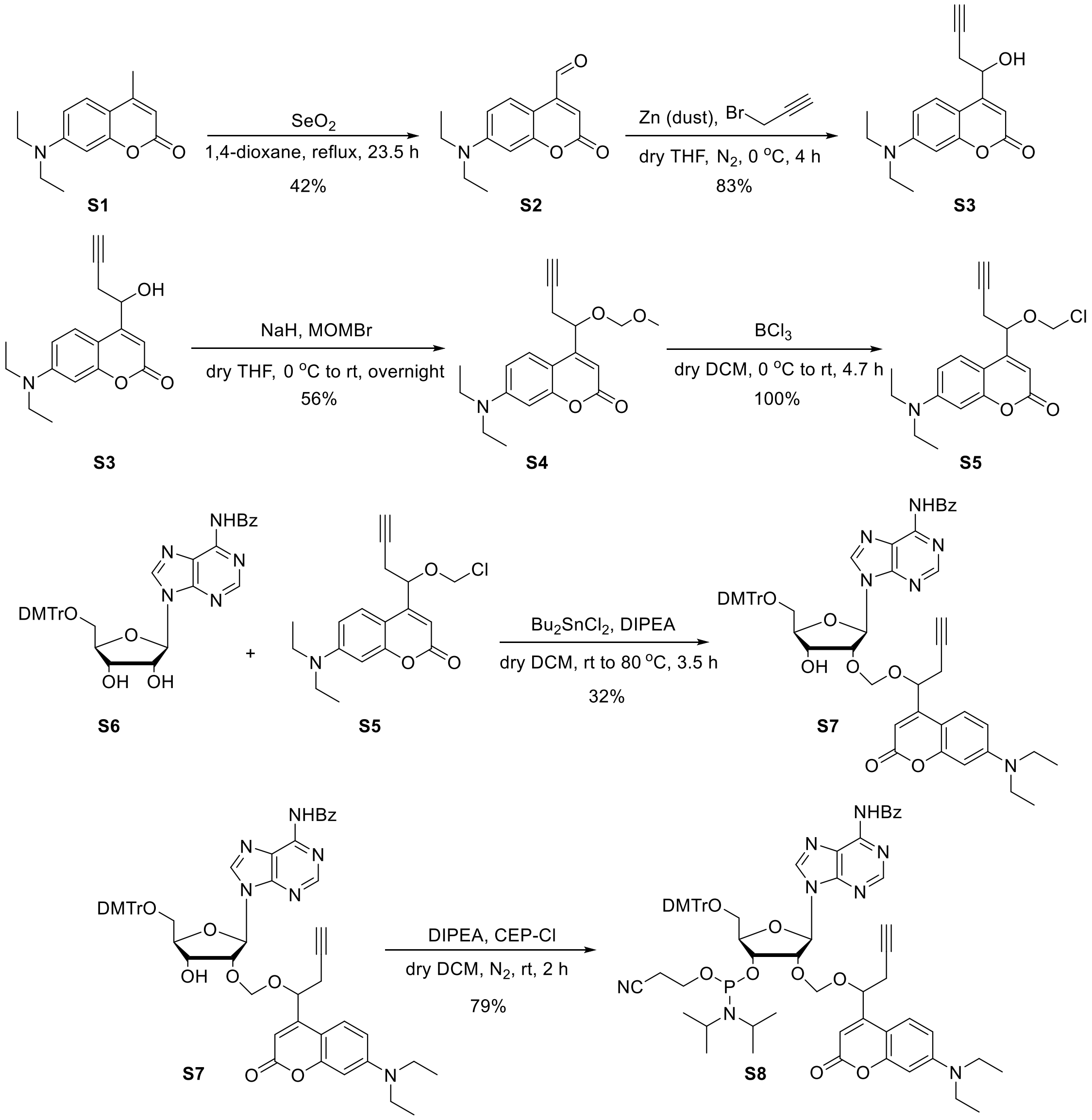


##### 2.1.1 Synthesis of S2[2]

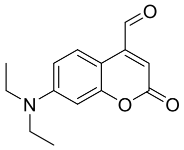

**S2**

**S1** (9.252 g, 40 mmol) was added to a reaction flask and dissolved in 1,4-dioxane (200 mL). Selenium dioxide (6.658 g, 60 mmol) was added to the solution, and the mixture was heated at reflux for 23.5 hrs. After cooling to room temperature, the mixture was filtered through a Celite pad, and the filtrate was concentrated under reduced pressure to remove most of the solvent. An appropriate amount of silica gel was added to the residue, and the mixture was concentrated to dryness under reduced pressure. The resulting crude product was purified by silica gel column chromatography (eluent: petroleum ether/ethyl acetate = 4/1, *v/v*) to afford compound **S2** as a reddish-brown solid (4.07 g, 42% yield). $^{1}H$ NMR (300 MHz, $CDCl_3$) δ 10.03 (s, 1H), 8.30 (d, *J* = 9.2 Hz, 1H), 6.63 (dd, *J* = 9.2, 2.7 Hz, 1H), 6.52 (d, *J* = 2.6 Hz, 1H), 6.45 (s, 1H), 3.43 (q, *J* = 7.1 Hz, 4H), 1.22 (t, *J* = 7.1 Hz, 6H). $^{13}C$ NMR (126 MHz, $CDCl_3$) δ 192.6, 161.9, 157.6, 151.3, 144.2, 127.2, 117.5, 109.7, 104.0, 97.9, 45.0, 12.6.

##### 2.1.2 Synthesis of S3[3]

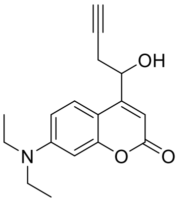


**S3**

Zinc powder was stirred in 1 M hydrochloric acid for 10 min for activation. The solid was washed sequentially with water, ethanol, and diethyl ether, filtered, and dried under high vacuum for 20 min. The activated zinc powder (5.41 g, 82.73 mmol) was dispersed in anhydrous tetrahydrofuran (40 mL), and the flask was evacuated and backfilled with nitrogen. After cooling to 0 °C with stirring, propargyl bromide (2.972 mL, 34.48 mmol) was slowly added *via* syringe, and the mixture was stirred at 0 °C for 1.5 hrs. **S2** (3.38 g, 13.79 mmol) was then added rapidly, and the reaction was continued at 0 °C for 2.5 hrs. The reaction was quenched by slow addition of saturated aqueous ammonium chloride solution (20 mL) at 0 °C, followed by stirring for 5 min. The mixture was extracted with dichloromethane, and the combined organic phases were dried over anhydrous sodium sulfate, filtered, and concentrated under reduced pressure. The crude residue was purified by silica gel column chromatography (eluent: petroleum ether/ethyl acetate, gradient from 9/1 to 7/3, *v/v*) to afford compound **S3** as a yellowish-green solid (3.28 g, 83% yield). $^{1}H$ NMR (300 MHz, $CDCl_3$) δ 7.40 (d, *J* = 9.1 Hz, 1H), 6.56 (dd, *J* = 9.1, 2.6 Hz, 1H), 6.48 (d, *J* = 2.6 Hz, 1H), 6.28 (s, 1H), 5.12 (dt, *J* = 8.0, 4.3 Hz, 1H), 3.39 (q, *J* = 7.1 Hz, 4H), 3.02 (d, *J* = 4.3 Hz, 1H), 2.81 (ddd, *J* = 17.0, 4.4, 2.6 Hz, 1H), 2.63 (ddd, *J* = 17.0, 7.5, 2.7 Hz, 1H), 2.14 (t, *J* = 2.6 Hz, 1H), 1.19 (t, *J* = 7.1 Hz, 6H). $^{13}C$ NMR (126 MHz, $CDCl_3$) δ 162.6, 156.6, 155.8, 150.5, 124.9, 108.7, 106.0, 105.9, 98.1, 79.6, 72.3, 68.1, 44.8, 27.8, 12.6. HRMS (ESI) *m/z*: $[M+H]^+$ calcd for $C_{17}H_{20}NO_3$: 286.1438, found: 286.1437.

##### 2.1.3 Synthesis of S4

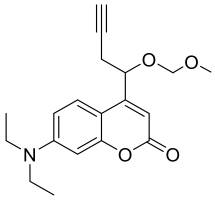


**S4**

**S3** (3.245 g, 11.37 mmol) was dissolved in anhydrous tetrahydrofuran (70 mL), and the flask was evacuated and backfilled with nitrogen. The mixture was cooled in an ice-water bath, and sodium hydride (0.91 g, 22.74 mmol, 60% dispersion in mineral oil) was added portionwise. After stirring for 30 min under ice-water cooling, bromomethyl methyl ether (1.39 mL, 17.06 mmol) was added *via* syringe. The ice-water bath was removed, and the mixture was stirred at room temperature overnight. The reaction mixture was filtered through a Celite pad, and the filtrate was concentrated under reduced pressure. The crude residue was purified by silica gel column chromatography (eluent: petroleum ether/ethyl acetate, gradient from 8/1 to 4/1, *v/v*) to afford compound **S4** as a yellowish-brown oil (2.08 g, 56% yield). $^1H$ NMR (400 MHz, $CDCl_3$) δ 7.46 (d, *J* = 9.0 Hz, 1H), 6.57 (dd, *J* = 9.0, 2.6 Hz, 1H), 6.51 (d, *J* = 2.6 Hz, 1H), 6.21 (s, 1H), 5.03 (dd, *J* = 7.2, 5.0 Hz, 1H), 4.71 (d, *J* = 7.0 Hz, 1H), 4.65 (d, *J* = 7.0 Hz, 1H), 3.47 – 3.35 (m, 7H), 2.75 – 2.68 (m, 2H), 2.07 (t, *J* = 2.6 Hz, 1H), 1.20 (t, *J* = 7.1 Hz, 6H). $^{13}C$ NMR (101 MHz, $CDCl_3$) δ 162.2, 156.8, 154.0, 150.6, 125.1, 108.7, 106.9, 106.2, 98.1, 95.2, 80.0, 72.3, 71.2, 56.2, 44.9, 26.5, 12.6. HRMS (ESI) *m/z*: $[M+H]^+$ calcd for $C_{19}H_{24}NO_4$: 330.1700, found: 330.1701.

##### 2.1.4 Synthesis of S5

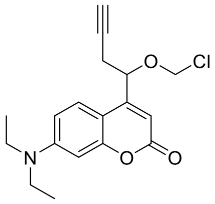


**S5**

**S4** (0.99 g, 3 mmol) was dissolved in anhydrous dichloromethane (5 mL), and the flask was evacuated and backfilled with nitrogen. The mixture was cooled in an ice-water bath, and boron trichloride (1.5 mL, 1.5 mmol, 1 M in hexane) was added *via* syringe. The ice-water bath was removed, and the mixture was stirred at room temperature for 4.7 hrs. An aliquot was concentrated under reduced pressure and analyzed by NMR, which confirmed complete consumption of **S4**. The mixture was then concentrated under reduced pressure, and the resulting **S5** was used immediately in the next step without further purification. $^1H$ NMR (300 MHz, $CDCl_3$) δ 7.82 (s, 2H), 7.50 (s, 1H), 6.59 (s, 1H), 5.65 (d, *J* = 6.4 Hz, 1H), 5.43 (d, *J* = 6.3 Hz, 1H), 5.19 (t, *J* = 6.1 Hz, 1H), 3.54 (q, *J* = 7.1 Hz, 4H), 2.86 (t, *J* = 6.8 Hz, 2H), 2.11 (s, 1H), 1.31 (t, *J* = 7.1 Hz, 6H).

##### 2.1.5 Synthesis of S7

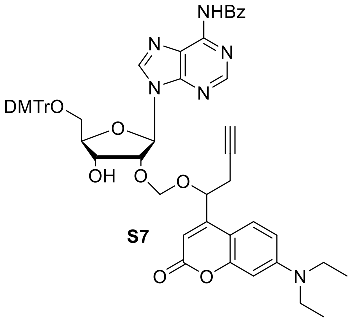


**S7**

**S6** (1.616 g, 2.4 mmol) and dibutyltin dichloride ($Bu_2SnCl_2$; 0.912 g, 3 mmol) were dissolved in anhydrous dichloromethane (15 mL). *N*,*N*-Diisopropylethylamine (2.1 mL, 12 mmol) was added, and the mixture was stirred at room temperature for 2 hrs. A solution of **S5** in anhydrous dichloromethane (5 mL) was then added dropwise. The mixture was heated at 80 °C for 1.5 hrs. After cooling to room temperature, the reaction was quenched with saturated aqueous sodium bicarbonate solution, and the layers were separated. The organic phase was washed with water and saturated aqueous sodium chloride solution, dried over anhydrous sodium sulfate, filtered, and concentrated under reduced pressure. The crude residue was purified by silica gel column chromatography (eluent: petroleum ether/ethyl acetate/triethylamine, gradient from 50/50/1 to ethyl acetate/triethylamine 100/1) to afford compound **S7** as a yellow solid (0.74 g, 32% yield). The product was obtained as a pair of diastereomers (TLC: $R_f \approx 0.6$ for **S7a** and 0.45 for **S7b**; ethyl acetate/triethylamine = 100/1). **S7a**: $^1H$ NMR (500 MHz, $CDCl_3$) δ 9.19 (s, 1H), 8.79 (s, 1H), 8.29 (s, 1H), 8.03 (d, *J* = 7.7 Hz, 2H), 7.60 (t, *J* = 7.4 Hz, 1H), 7.51 (t, *J* = 7.6 Hz, 2H), 7.42 (d, *J* = 8.0 Hz, 2H), 7.31 (d, *J* = 8.8 Hz, 4H), 7.29 – 7.26 (m, 2H), 7.25 – 7.18 (m, 2H), 6.82 (d, *J* = 8.8 Hz, 4H), 6.53 (dd, *J* = 9.2, 2.6 Hz, 1H), 6.47 (d, *J* = 2.6 Hz, 1H), 6.36 (d, *J* = 4.6 Hz, 1H), 6.08 (s, 1H), 5.02 (t, *J* = 4.9 Hz, 1H), 4.98 (d, *J* = 7.0 Hz, 1H), 4.88 (t, *J* = 6.1 Hz, 1H), 4.84 (d, *J* = 7.1 Hz, 1H), 4.57 (q, *J* = 4.6 Hz, 1H), 4.27 (q, *J* = 4.1 Hz, 1H), 3.77 (s, 6H), 3.53 (dd, *J* = 10.7, 3.3 Hz, 1H), 3.43 (dd, *J* = 10.7, 4.2 Hz, 1H), 3.39 (q, *J* = 7.0 Hz, 4H), 2.85 (d, *J* = 5.1 Hz, 1H), 2.61 – 2.45 (m, 2H), 1.88 (t, *J* = 2.6 Hz, 1H), 1.18 (t, *J* = 7.0 Hz, 6H). $^{13}C$ NMR (126 MHz, $CDCl_3$) δ 164.7, 161.9, 158.7, 156.7, 153.0, 152.9, 151.6, 150.8, 149.8, 144.5, 141.8, 135.7, 135.6, 133.7, 132.9, 130.2, 129.0, 128.3, 128.1, 128.0, 127.1, 124.8, 123.4, 113.4, 108.9, 106.8, 105.9, 98.0, 93.8, 87.4, 86.9, 84.3, 80.3, 79.1, 73.3, 71.9, 70.5, 63.2, 55.4, 44.8, 26.2, 12.5. HRMS (ESI) *m/z*: $[M+Na]^+$ calcd for $C_{56}H_{54}N_6NaO_{10}$: 993.3794, found: 993.3779. **S7b**: $^1H$ NMR (500 MHz, $CDCl_3$) δ 9.13 (s, 1H), 8.67 (s, 1H), 8.12 (s, 1H), 8.05 (d, *J* = 7.7 Hz, 2H), 7.63 – 7.58 (m, 1H), 7.55 – 7.50 (m, 2H), 7.41 (d, *J* = 7.1 Hz, 2H), 7.33 – 7.26 (m, 7H), 7.24 – 7.19 (m, 1H), 6.81 (d, *J* = 8.1 Hz, 4H), 6.50 (dd, *J* = 9.1, 2.6 Hz, 1H), 6.45 (d, *J* = 2.5 Hz, 1H), 6.19 (d, *J* = 4.9 Hz, 1H), 6.03 (s, 1H), 5.06 (t, *J* = 5.0 Hz, 1H), 5.04 – 5.00 (m, 2H),

4.85 (d, *J* = 7.3 Hz, 1H), 4.63 (q, *J* = 4.7 Hz, 1H), 4.28 (q, *J* = 4.1 Hz, 1H), 3.78 (s, 6H), 3.51 (dd, *J* = 10.6, 3.5 Hz, 1H), 3.43 (dd, *J* = 10.6, 4.2 Hz, 1H), 3.36 (q, *J* = 7.2 Hz, 4H), 2.87 (d, *J* = 4.9 Hz, 1H), 2.74 – 2.61 (m, 2H), 2.03 (t, *J* = 2.7 Hz, 1H), 1.17 (t, *J* = 7.1 Hz, 6H). $^{13}C$ NMR (126 MHz, $CDCl_3$) δ 164.6, 161.8, 158.7, 156.7, 152.92, 152.88, 151.5, 150.8, 149.7, 144.5, 141.7, 135.7, 135.6, 133.8, 132.9, 130.2, 129.0, 128.3, 128.1, 128.0, 127.2, 124.7, 123.4, 113.4, 108.9, 106.7, 105.5, 98.1, 94.2, 87.0, 86.9, 84.2, 80.6, 79.7, 74.1, 71.8, 70.9, 63.2, 55.4, 44.9, 26.3, 12.6. HRMS (ESI) *m/z*: $[M+Na]^+$ calcd for $C_{56}H_{54}N_6NaO_{10}$: 993.3794, found: 993.3785.

##### 2.1.6 Synthesis of S8

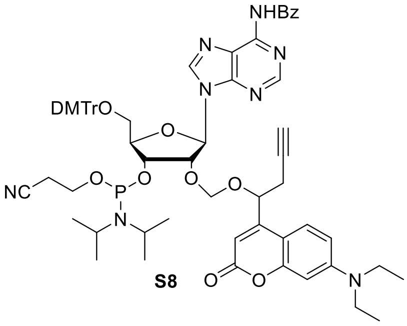


**S8**

**S7b** (130 mg, 0.134 mmol) was dissolved in anhydrous dichloromethane (2.5 mL), and *N*,*N*-diisopropylethylamine (45 μL, 0.268 mmol) was added. The flask was evacuated and backfilled with nitrogen. 2-Cyanoethyl *N*,*N*-diisopropylchlorophosphoramidite (60 μL, 0.268 mmol) was added rapidly, and the mixture was stirred at room temperature for 2 hrs. The mixture was directly purified by preparative thin-layer chromatography (developing solvent: ethyl acetate/dichloromethane/triethylamine, 50/50/1, *v/v/v*). The target band was scraped and eluted with ethyl acetate. The eluate was concentrated under reduced pressure and dried under high vacuum to afford compound **S8** as a yellow foamy solid (124.2 mg, 79% yield). $^1H$ NMR (400 MHz, $CDCl_3$) δ 9.11 (s, 1H), 8.63 (d, *J* = 4.0 Hz, 1H), 8.07 (d, *J* = 7.7 Hz, 2H), 8.04 (d, *J* = 2.3 Hz, 1H), 7.66 – 7.58 (m, 1H), 7.54 (dd, *J* = 8.2, 6.8 Hz, 2H), 7.40 – 7.36 (m, 2H), 7.35 – 7.28 (m, 4H), 7.26 – 7.18 (m, 3H), 6.86 – 6.75 (m, 4H), 6.46 – 6.36 (m, 2H), 6.15 – 6.03 (m, 1H), 5.97 (d, *J* = 6.8 Hz, 1H), 5.25 – 5.16 (m, 1H), 5.04 – 4.82 (m, 3H), 4.80 – 4.66 (m, 1H), 4.41 – 4.26 (m, 1H), 4.02 – 3.81 (m, 2H), 3.78 (s, 6H), 3.68 – 3.46 (m, 4H), 3.32 (q, *J* = 7.5 Hz, 4H), 2.79 – 2.56 (m, 4H), 2.40 (t, *J* = 6.4 Hz, 1H), 1.95 – 1.91 (m, 1H), 1.22 – 1.13 (m, 15H), 1.10 (d, *J* = 6.8 Hz, 3H). $^{13}C$ NMR (126 MHz, $CDCl_3$) δ 164.4, 161.82, 161.79, 158.7, 156.6, 153.2, 153.1, 152.8, 151.5, 151.4, 150.6, 150.5, 149.6, 144.5, 144.4, 142.0, 141.9, 135.63, 135.54, 135.5, 133.9, 133.8, 132.8, 130.23, 130.22, 130.18, 129.0, 128.34, 128.27, 128.0, 127.1, 125.1, 125.0, 123.2, 123.1, 117.8, 117.5, 113.33, 113.29, 113.26, 113.2, 108.7, 108.6, 106.95, 106.89, 105.5, 105.4, 98.0, 93.9, 93.7, 87.0, 86.9, 86.8, 86.7, 84.0, 83.79, 83.75, 79.33, 79.26, 78.4, 77.9, 73.8, 73.2, 72.1, 72.0, 71.9, 71.83, 71.78, 71.6,

63.0, 62.8, 59.1, 58.9, 58.2, 58.1, 55.3, 44.8, 43.5, 43.43, 43.38, 43.3, 29.9, 29.8, 29.71, 29.65, 29.62, 29.58, 29.5, 29.4, 29.3, 27.3, 26.0, 25.9, 24.9, 24.83, 24.78, 24.74, 24.72, 24.70, 24.68, 20.6, 20.5, 20.3, 20.2, 12.6. $^{31}P$ NMR (162 MHz, $CDCl_3$) δ 150.3, 150.1. HRMS (ESI) *m/z*: $[M+H]^+$ calcd for $C_{65}H_{72}N_8O_{11}P$: 1171.5053, found: 1171.5053.

#### 2.2 Synthesis of UV-Responsive Phosphoramidite Monomers[4]

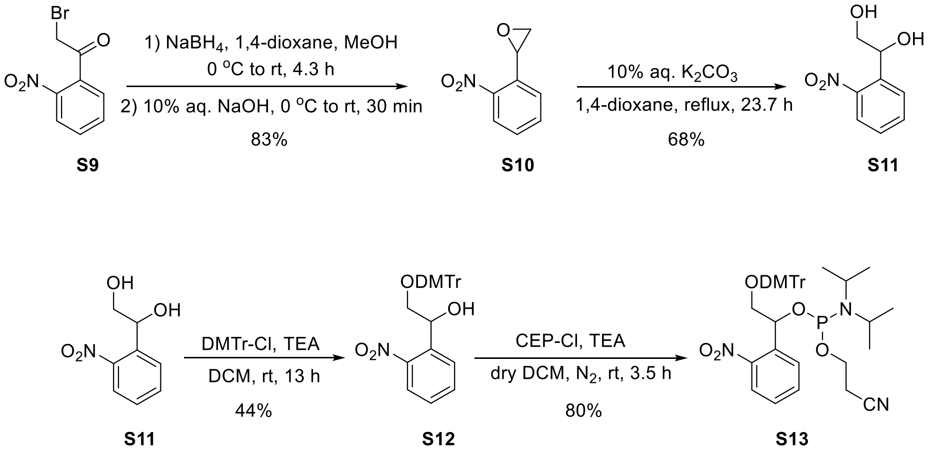


##### 2.2.1 Synthesis of S10

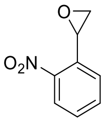


**S10**

**S9** (3.7 g, 15 mmol) was dissolved in 1,4-dioxane (30 mL) and cooled in an ice-water bath with stirring. Sodium borohydride (1.7 g, 45 mmol) was dissolved in methanol (15 mL) and slowly added to the cooled mixture. After stirring for 15 min, the ice-water bath was removed. The mixture was stirred at room temperature for 4.3 hrs, and TLC indicated complete consumption of **S9**. After cooling again in an ice-water bath, 10% aqueous sodium hydroxide solution (50 mL) was slowly added. The mixture was stirred at room temperature for 30 min, then extracted with ethyl acetate. The combined organic phases were dried over anhydrous sodium sulfate, filtered, and concentrated under reduced pressure. The crude residue was purified by silica gel column chromatography (eluent: petroleum ether/ethyl acetate, gradient from 10/1 to 4/1, *v/v*) to afford compound **S10** as a yellow solid (2.06 g, 83% yield). $^1H$ NMR (500 MHz, $CDCl_3$) δ 8.15 (dd, *J* = 8.2, 1.3 Hz, 1H), 7.69 – 7.64 (m, 1H), 7.61 (dd, *J* = 7.9, 1.6 Hz, 1H), 7.52 – 7.44 (m, 1H), 4.48 (dd, *J* = 4.4, 2.6 Hz, 1H), 3.29 (dd, *J* = 5.5, 4.4 Hz, 1H), 2.66 (dd, *J* = 5.6, 2.6 Hz, 1H). $^{13}C$ NMR (126 MHz, $CDCl_3$) δ 147.9, 134.8, 134.4, 128.7, 127.1, 124.8, 50.8, 50.7.

##### 2.2.2 Synthesis of S11

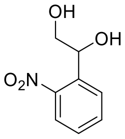


**S11**

**S10** (2.05 g, 12.4 mmol) was dissolved in 1,4-dioxane (15 mL), followed by the addition of 10% aqueous potassium carbonate solution (20 mL). The mixture was heated at reflux for 23.7 hrs with TLC monitoring. After cooling to room temperature, the pH was adjusted to approximately 5 with hydrochloric Acid. The mixture was extracted with ethyl acetate, and the combined organic phases were dried over anhydrous sodium sulfate. After concentration under reduced pressure, the crude residue was purified by silica gel column chromatography (eluent: petroleum ether/ethyl acetate, gradient from 2/1 to 1/1, *v/v*) to afford compound **S11** as a yellow solid (1.54 g, 68% yield). $^1H$ NMR (400 MHz, DMSO-$d_6$) δ 7.85 (d, *J* = 8.1 Hz, 1H), 7.79 (d, *J* = 7.9 Hz, 1H), 7.70 (t, *J* = 7.6 Hz, 1H), 7.49 (t, *J* = 7.3 Hz, 1H), 5.63 (d, *J* = 4.6 Hz, 1H), 5.08 (q, *J* = 5.3 Hz, 1H), 4.90 (t, *J* = 5.8 Hz, 1H), 3.54 – 3.38 (m, 2H). $^{13}C$ NMR (101 MHz, DMSO-$d_6$) δ 148.4, 137.7, 132.8, 128.7, 128.1, 123.5, 68.9, 66.4.

##### 2.2.3 Synthesis of S12

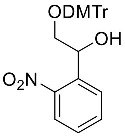


**S12**

**S11** (0.76 g, 4.15 mmol), dichloromethane (10 mL), and triethylamine (1.73 mL, 12.45 mmol) were added to a reaction flask and stirred. 4,4′-Dimethoxytrityl chloride (1.41 g, 4.15 mmol) was dissolved in dichloromethane (8 mL) and added dropwise to the mixture. The mixture was stirred at room temperature for 13 hrs. Silica gel was added, and the solvent was removed under reduced pressure. The crude product was purified by silica gel column chromatography (eluent: petroleum ether/ethyl acetate/triethylamine, gradient from 90/10/1 to 80/20/1, *v/v/v*) to afford compound **S12** as a yellow solid (0.89 g, 44% yield). **Note**: The silica gel column was pre-basified with triethylamine prior to use. $^1H$ NMR (400 MHz, $CDCl_3$) δ 7.91 (d, *J* = 8.2 Hz, 1H), 7.78 (d, *J* = 7.9 Hz, 1H), 7.59 (t, *J* = 7.6 Hz, 1H), 7.39 (d, *J* = 7.4 Hz, 3H), 7.28 (t, *J* = 7.8 Hz, 6H), 7.25 – 7.17 (m, 1H), 6.82 (dd, *J* = 8.7, 4.4 Hz, 4H), 5.53 (d, *J* = 4.9 Hz, 1H), 3.78 (s, 6H), 3.63 (dd, *J* = 9.3, 3.4 Hz, 1H), 3.22 – 3.11 (m, 1H), 3.07 (s, 1H). $^{13}C$ NMR (101 MHz, $CDCl_3$) δ 158.7, 148.2, 144.7, 136.4, 135.9, 135.7, 133.4, 130.1, 129.1, 128.5, 128.2, 128.0, 127.0, 124.5, 113.4, 113.3, 86.8, 69.0, 67.8, 55.4, 53.6. HRMS (ESI) *m/z*: $[M+Na]^+$ calcd for $C_{29}H_{27}NNaO_6$: 508.1731, found: 508.1729.

##### 2.2.4 Synthesis of S13

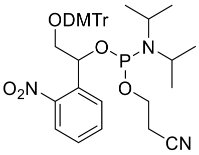


**S13**

**S12** (0.57 g, 1.174 mmol), triethylamine (408 μL, 2.935 mmol), and anhydrous dichloromethane (8 mL) were added to a two-necked flask. The flask was evacuated and backfilled with nitrogen. 2-Cyanoethyl *N*,*N*-diisopropylchlorophosphoramidite (525 μL, 2.348 mmol) was added rapidly, and the mixture was stirred at room temperature for 3.5 hrs. TLC indicated complete consumption of **S12**. The reaction mixture was directly purified by silica gel column chromatography (eluent: petroleum ether/ethyl acetate/triethylamine, gradient from 75/25/1 to 200/100/3, *v/v/v*) to afford compound **S13** as a white foamy solid (0.64 g, 80% yield). **Note:** The silica gel column was pre-treated with triethylamine before use. $^1H$ NMR (500 MHz, $CDCl_3$) δ 7.90 – 7.85 (m, 1H), 7.82 – 7.74 (m, 1H), 7.62 – 7.54 (m, 1H), 7.43 – 7.34 (m, 3H), 7.31 – 7.26 (m, 3H), 7.25 – 7.14 (m, 4H), 6.83 – 6.73 (m, 4H), 5.83 – 5.67 (m, 1H), 3.93 – 3.81 (m, 1H), 3.79 – 3.76 (m, 6H), 3.72 – 3.57 (m, 2H), 3.53 – 3.44 (m, 1H), 3.44 – 3.35 (m, 1H), 3.31 – 3.24 (m, 1H), 2.62 – 2.34 (m, 2H), 1.23 – 1.07 (m, 9H), 0.84 (d, $J$ = 6.8 Hz, 3H). $^{13}C$ NMR (126 MHz, $CDCl_3$) δ 158.55, 158.48, 148.1, 147.8, 144.89, 144.85, 136.5, 136.15, 136.09, 136.08, 136.05, 136.0, 135.9, 133.1, 133.0, 130.3, 130.21, 130.18, 128.5, 128.35, 128.32, 127.9, 127.8, 126.9, 126.7, 124.2, 117.9, 117.5, 113.2, 113.15, 113.08, 86.4, 86.2, 71.0, 70.8, 70.3, 70.1, 68.11, 68.08, 67.9, 67.8, 59.3, 59.1, 55.34, 55.31, 43.5, 43.42, 43.37, 43.3, 24.82, 24.80, 24.76, 24.74, 24.71, 24.66, 24.2, 24.1, 20.52, 20.47, 20.3, 20.2. HRMS (ESI) *m/z*: $[M+Na]^+$ calcd for $C_{38}H_{44}N_3NaO_7P$: 708.2810, found: 708.2813.

### 2.3 Synthesis of Small-Molecule-Responsive Phosphoramidite Monomers

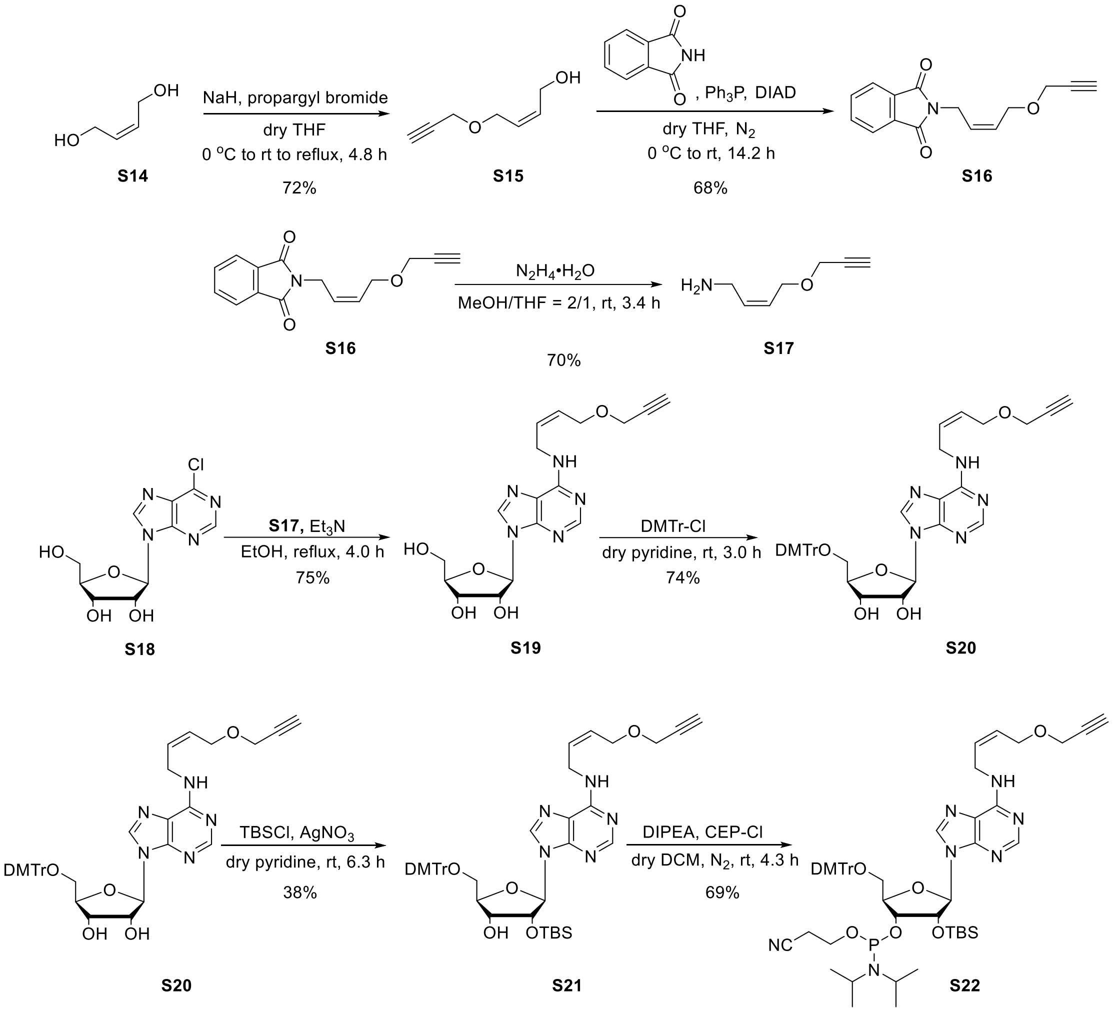


#### 2.3.1 Synthesis of S15[5]

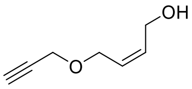


**S15**

Sodium hydride (1.6 g, 40 mmol, 60% suspension in mineral oil) was suspended in anhydrous tetrahydrofuran (45 mL) and cooled in an ice-water bath. A solution of cis-2-butene-1,4-diol (8.22 mL, 100 mmol) in anhydrous tetrahydrofuran (45 mL) was added dropwise. After the addition, the ice-water bath was removed, and the mixture was stirred at room temperature for 30 min. Propargyl bromide (4.3 mL, 40 mmol, 80 wt% in toluene) was added in one portion, and the mixture was heated at reflux for 4.8 hrs. After cooling to room temperature, the reaction was quenched by slow addition of water. The mixture was extracted with diethyl ether, and saturated aqueous sodium chloride solution was added to aid layer separation. The combined organic phases were dried over anhydrous sodium sulfate and concentrated under reduced pressure. The crude residue was purified by silica gel column chromatography (eluent: petroleum ether/ethyl acetate, gradient from 3/1 to 2/1, *v/v*) to afford compound **S15** as a pale-yellow oil (3.65 g, 72% yield). $^{1}H$ NMR (400 MHz, $CDCl_3$) δ 5.89 – 5.80 (m, 1H), 5.73 – 5.63 (m, 1H), 4.23 (d, $J$ = 6.5 Hz, 2H), 4.18 – 4.13 (m, 4H), 2.45 (t, $J$ = 2.4 Hz, 1H). $^{13}C$ NMR (101 MHz, $CDCl_3$) δ 133.3, 127.5, 79.5, 74.9, 65.1, 58.8, 57.4.

##### 2.3.2 Synthesis of S16

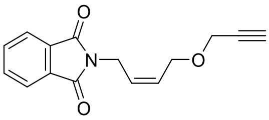


**S16**

**S15** (3.63 g, 28.77 mmol), phthalimide (3.85 g, 26.16 mmol), triphenylphosphine (6.86 g, 26.16 mmol), and anhydrous tetrahydrofuran (100 mL) were added to a three-necked flask. The flask was evacuated and backfilled with nitrogen. The mixture was cooled in an ice-water bath, and diisopropyl azodicarboxylate (5.15 mL, 26.16 mmol) was added dropwise. After the addition, the ice-water bath was removed, and the mixture was stirred at room temperature for 14.2 hrs. The mixture was concentrated under reduced pressure, and the residue was dissolved in dichloromethane. The organic phase was washed with water and saturated aqueous sodium chloride solution, dried over anhydrous sodium sulfate, filtered, and concentrated under reduced pressure. The crude product was purified by silica gel column chromatography (eluent: petroleum ether/ethyl acetate, gradient from 7/1 to 5/1, *v/v*) to afford compound **S16** as a white solid (4.51 g, 68% yield). $^{1}H$ NMR (400 MHz, $CDCl_3$) δ 7.84 (dd, $J$ = 5.4, 3.1 Hz, 2H), 7.71 (dd, $J$ = 5.5, 3.0 Hz, 2H), 5.80 – 5.71 (m, 1H), 5.71 – 5.63 (m, 1H), 4.36 (d, $J$ = 6.2 Hz, 4H), 4.21 (d, $J$ = 2.4 Hz, 2H), 2.47 (t, $J$ = 2.4 Hz, 1H). $^{13}C$ NMR (101 MHz, $CDCl_3$) δ 168.0, 134.1, 132.3, 130.0, 127.1, 123.4, 79.8, 74.8, 65.2, 57.6, 35.1. HRMS (ESI) *m/z*: $[M+H]^+$ calcd for $C_{15}H_{14}NO_3$: 256.0969, found: 256.0978.

##### 2.3.3 Synthesis of S17

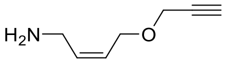


**S17**

**S16** (4.49 g, 17.58 mmol) was dissolved in methanol (80 mL) and tetrahydrofuran (40 mL). Hydrazine monohydrate (4.3 mL, 70.31 mmol, 80 wt% aqueous solution) was added, and the mixture was stirred at room temperature for 3.4 hrs. TLC confirmed complete consumption of **S16**. The mixture was concentrated under reduced pressure, and the residue was dissolved in 1 M aqueous potassium hydroxide solution and dichloromethane. After stirring at room temperature for 30 min, the layers were separated. The organic phase was washed with water, dried over anhydrous sodium sulfate, and concentrated under reduced pressure to afford compound **S17** as a yellow oil (1.53 g, 70% yield). $^1H$ NMR (300 MHz, $CDCl_3$) δ 5.81 – 5.65 (m, 1H), 5.63 – 5.48 (m, 1H), 4.18 – 4.08 (m, 4H), 3.35 (d, *J* = 6.8 Hz, 2H), 2.43 (t, *J* = 2.4 Hz, 1H), 1.25 (s, 2H). $^{13}C$ NMR (101 MHz, $CDCl_3$) δ 135.8, 125.7, 79.8, 74.7, 64.9, 57.2, 39.2. HRMS (ESI) *m/z*: $[M+H]^+$ calcd for $C_7H_{12}NO$: 126.0914, found: 126.0918.

##### 2.3.4 Synthesis of S19

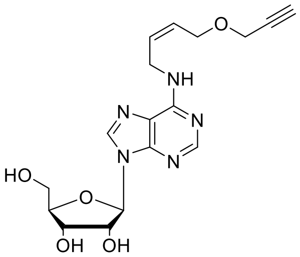


**S19**

**S18** (237.9 mg, 0.83 mmol), **S17** (208.6 mg, 1.67 mmol), ethanol (6 mL), and triethylamine (346 μL, 2.49 mmol) were added to a two-necked flask and heated at reflux for 4 hrs. TLC indicated complete consumption of **S18**. After cooling to room temperature, the mixture was diluted with ethyl acetate, washed with water and saturated aqueous sodium chloride solution, dried over anhydrous sodium sulfate, filtered, and concentrated under reduced pressure. The crude residue was triturated in a mixture of petroleum ether and dichloromethane (4/1, *v/v*) with sonication to precipitate a solid. The solid was collected by suction filtration, washed with the same solvent mixture, and dried under reduced pressure to afford compound **S19** as a pale-yellow solid (234 mg, 75% yield). $^1H$ NMR (500 MHz, DMSO-$d_6$) δ 8.36 (s, 1H), 8.22 (s, 1H), 8.08 (s, 1H), 5.89 (d, *J* = 6.1 Hz, 1H), 5.72 – 5.63 (m, 1H), 5.61 – 5.51 (m, 1H), 5.44 (d, *J* = 6.1 Hz, 1H), 5.38 (dd, *J* = 7.2, 4.5 Hz, 1H), 5.18 (d, *J* = 4.6 Hz, 1H), 4.60 (q, *J* = 5.7 Hz, 1H), 4.20 (d, *J* = 6.2 Hz, 2H), 4.18 – 4.09 (m, 5H), 3.96 (q, *J* = 3.5 Hz, 1H), 3.67 (dt, *J* = 12.1, 4.1 Hz, 1H), 3.59 – 3.51 (m, 1H), 3.44 (t, *J* = 2.4 Hz, 1H). $^{13}C$ NMR (126 MHz, DMSO-$d_6$) δ 154.3, 152.3, 148.4, 139.8, 130.4, 127.2, 119.9, 87.9, 85.9, 80.4, 77.2, 73.5, 70.6, 64.8, 61.6, 56.7, 37.1. HRMS (ESI) *m/z*: $[M+H]^+$ calcd for $C_{17}H_{22}N_5O_5$: 376.1616, found: 376.1611.

##### 2.3.5 Synthesis of S20

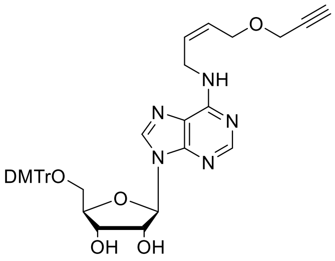


**S20**

**S19** (230 mg, 0.61 mmol) was dissolved in anhydrous pyridine (3 mL), and 4,4′-dimethoxytrityl chloride (415.2 mg, 1.22 mmol) was added. After stirring at room temperature for 3 hrs, TLC indicated complete consumption of **S19**. The mixture was diluted with ethyl acetate, washed with water and saturated aqueous sodium chloride solution, dried over anhydrous sodium sulfate, and concentrated under reduced pressure. The residue was purified by silica gel column chromatography (eluent: gradient from petroleum ether/ethyl acetate/triethylamine, 200/100/3, *v/v/v*, to ethyl acetate/triethylamine, 100/1, *v/v*, then dichloromethane/methanol, 19/1, *v/v*) to afford compound **S20** as a yellow foamy solid (306.6 mg, 74% yield). **Note:** The silica gel column was pre-treated with triethylamine before use. $^{1}H$ NMR (400 MHz, $CDCl_3$) δ 8.32 (s, 1H), 8.03 (s, 1H), 7.31 – 7.24 (m, 2H), 7.22 – 7.13 (m, 7H), 6.73 (dd, *J* = 8.9, 3.1 Hz, 4H), 6.17 (s, 1H), 5.97 (d, *J* = 5.8 Hz, 1H), 5.86 – 5.70 (m, 2H), 4.76 (t, *J* = 5.4 Hz, 1H), 4.48 – 4.30 (m, 4H), 4.26 (d, *J* = 5.9 Hz, 2H), 4.18 (d, *J* = 2.4 Hz, 2H), 3.75 (s, 6H), 3.44 (dd, *J* = 10.6, 3.4 Hz, 1H), 3.25 (dd, *J* = 10.5, 3.3 Hz, 1H), 2.45 (t, *J* = 2.4 Hz, 1H). $^{13}C$ NMR (126 MHz, $CDCl_3$) δ 158.6, 154.8, 152.6, 144.5, 138.3, 135.7, 135.5, 130.09, 130.06, 129.8, 129.0, 128.1, 128.0, 127.0, 120.4, 113.3, 91.0, 86.63, 86.56, 79.7, 76.3, 74.9, 73.0, 65.1, 63.7, 57.4, 55.3. HRMS (ESI) *m/z*: $[M+H]^+$ calcd for $C_{38}H_{40}N_5O_7$: 678.2923, found: 678.2916.

##### 2.3.6 Synthesis of S21

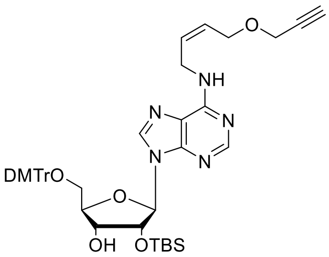


**S21**

**S20** (288 mg, 0.425 mmol), *tert*-butyldimethylsilyl chloride (TBSCl; 90.1 mg, 0.637 mmol), and anhydrous pyridine (3 mL) were added to a reaction flask. After stirring at room temperature for 10 min, silver nitrate (86.6 mg, 0.51 mmol) was added, and the mixture was stirred for another 6.3 hrs. TLC indicated complete consumption of **S20**. The mixture was diluted with ethyl acetate, and 5% aqueous sodium bicarbonate solution (approx. 3 mL) was added dropwise. After stirring for 5 min, the layers were separated. The organic phase was washed with water and saturated aqueous sodium chloride solution, dried over anhydrous sodium sulfate, filtered, and concentrated under reduced pressure. The crude residue was purified by preparative thin-layer chromatography (developing solvent: petroleum ether/ethyl acetate/triethylamine, 50/50/1, *v/v*/v). The target band was scraped and eluted with ethyl acetate. Concentration of the eluate under reduced pressure afforded compound **S21** as a pale-yellow foamy solid (128.6 mg, 38% yield). $^1H$ NMR (400 MHz, $CDCl_3$) δ 8.31 (s, 1H), 7.96 (s, 1H), 7.45 (d, *J* = 7.4 Hz, 2H), 7.34 (d, *J* = 8.8 Hz, 4H), 7.29 – 7.26 (m, 1H), 7.25 – 7.18 (m, 2H), 6.81 (d, *J* = 8.9 Hz, 4H), 6.01 (d, *J* = 5.4 Hz, 1H), 5.91 – 5.70 (m, 3H), 4.99 (t, *J* = 5.2 Hz, 1H), 4.44 – 4.30 (m, 3H), 4.30 – 4.22 (m, 3H), 4.19 (d, *J* = 2.4 Hz, 2H), 3.78 (s, 6H), 3.52 (dd, *J* = 10.6, 3.3 Hz, 1H), 3.37 (dd, *J* = 10.6, 4.0 Hz, 1H), 2.72 (d, *J* = 4.0 Hz, 1H), 2.45 (t, *J* = 2.4 Hz, 1H), 0.84 (s, 9H), -0.01 (s, 3H), -0.13 (s, 3H). $^{13}C$ NMR (126 MHz, $CDCl_3$) δ 158.7, 154.6, 153.3, 144.8, 138.8, 135.8, 130.2, 130.0, 128.9, 128.3, 128.0, 127.1, 120.4, 113.3, 88.3, 86.7, 84.2, 79.7, 75.7, 74.9, 71.7, 65.1, 63.6, 57.4, 55.4, 25.7, 18.0, -4.8, -5.1. HRMS (ESI) *m/z*: $[M+H]^+$ calcd for $C_{44}H_{54}N_5O_7Si$: 792.3788, found: 792.3767.

##### 2.3.7 Synthesis of S22

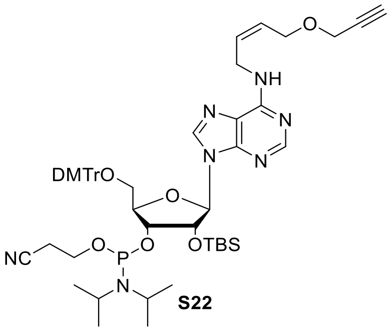


**S22**

**S21** (224 mg, 0.283 mmol), *N*,*N*-diisopropylethylamine (95.5 μL, 0.566 mmol), and anhydrous dichloromethane (4 mL) were added to a two-necked flask. The flask was evacuated and backfilled with nitrogen. 2-Cyanoethyl *N*,*N*-diisopropylchlorophosphoramidite (126.3 μL, 0.566 mmol) was added rapidly, and the mixture was stirred at room temperature for 4.3 hrs. TLC indicated complete consumption of **S21**. The reaction mixture was directly purified by preparative thin-layer chromatography (developing solvent: petroleum ether/ethyl acetate/triethylamine, 25/25/1, *v/v/v*). The target band was scraped and eluted with ethyl acetate. The eluate was concentrated under reduced pressure and dried under high vacuum to afford compound **S22** as a white foamy solid (194.1 mg, 69% yield). $^1H$ NMR (500 MHz, $CDCl_3$) δ 8.31 – 8.24 (m, 1H), 8.00 – 7.92 (m, 1H), 7.49 – 7.43 (m, 2H), 7.38 – 7.30 (m, 4H), 7.29 – 7.26 (m, 1H), 7.26 – 7.24 (m, 1H), 7.24 – 7.18 (m, 1H), 6.84 – 6.76 (m, 4H), 6.02 – 5.95 (m, 1H), 5.85 – 5.67 (m, 3H), 5.11 – 5.04 (m, 1H), 4.44 – 4.29 (m, 4H), 4.27

(d, *J* = 6.2 Hz, 2H), 4.19 (d, *J* = 2.4 Hz, 2H), 4.01 – 3.93 (m, 1H), 3.92 – 3.83 (m, 1H), 3.78 (s, 6H), 3.69 – 3.50 (m, 4H), 3.35 – 3.26 (m, 1H), 2.65 (q, *J* = 6.3 Hz, 1H), 2.45 (t, *J* = 2.4 Hz, 1H), 1.22 – 1.13 (m, 8H), 1.05 (d, *J* = 6.7 Hz, 4H), 0.81 – 0.70 (m, 9H), -0.01 – -0.08 (m, 3H), -0.17 – -0.24 (m, 3H). $^{13}C$ NMR (126 MHz, $CDCl_3$) δ 158.7, 154.6, 153.2, 144.8, 144.7, 139.33, 139.31, 136.00, 135.95, 135.82, 135.80, 130.35, 130.31, 130.26, 130.0, 128.9, 128.4, 128.3, 128.04, 128.02, 127.1, 120.6, 117.8, 117.5, 113.33, 113.31, 113.29, 88.5, 88.2, 86.8, 86.7, 84.1, 83.9, 83.8, 79.7, 75.13, 75.11, 74.9, 74.5, 73.6, 73.5, 73.0, 72.9, 65.1, 63.6, 63.4, 59.1, 58.9, 57.9, 57.8, 57.4, 55.4, 43.6, 43.5, 43.1, 43.0, 25.82, 25.78, 24.94, 24.87, 24.81, 24.75, 24.7, 20.64, 20.59, 20.24, 20.18, 18.12, 18.06, -4.55, -4.57, -5.0. $^{31}P$ NMR (162 MHz, $CDCl_3$) δ 150.9, 148.9. HRMS (ESI) *m/z*: $[M+H]^+$ calcd for $C_{53}H_{71}N_7O_8PSi$: 992.4866, found: 992.4851.

### 3. Supplementary Figures

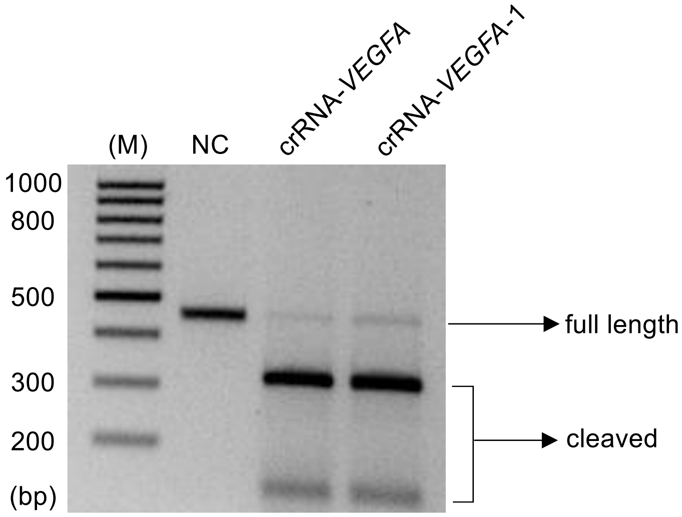


**Figure S1.** *In vitro* DNA cleavage assay of crRNA-*VEGFA*-1. crRNA-*VEGFA*-1 retained its ability to guide Cas9-mediated DNA cleavage, with an activity comparable to that of wild-type crRNA-*VEGFA*.

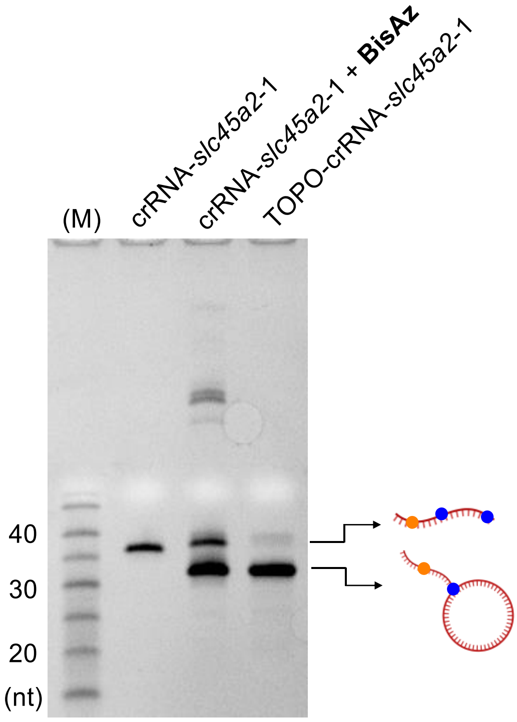


**Figure S2.** Preparation, isolation, and purification of TOPO-crRNA-*slc45a2*-1.

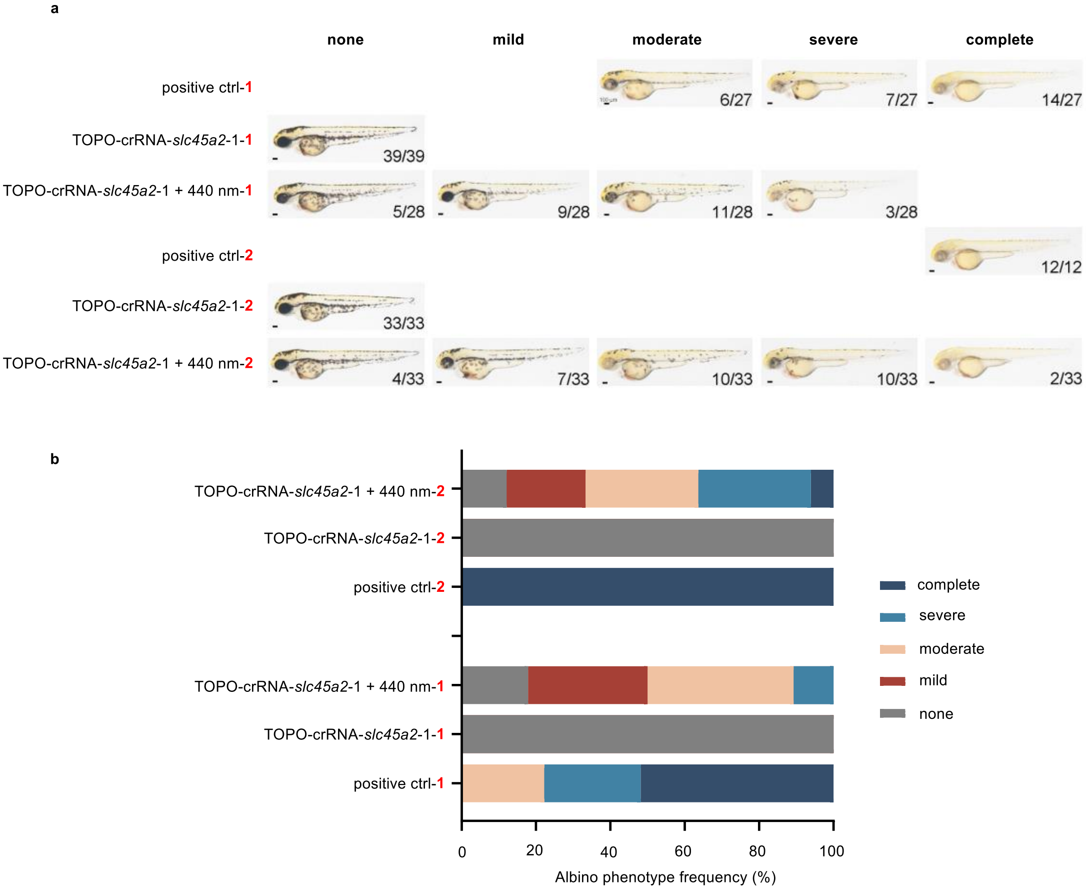


**Figure S3.** Optimization of RNP dosage and validation of blue-light activation in zebrafish embryos. **a.** Representative bright-field images of zebrafish embryos showing varying degrees of albinism across different groups. **b.** Stacked bar chart showing the frequency (%) of each albinism phenotype across the different experimental groups. Embryos were microinjected with 1.7 nL or 2.7 nL of RNP complexes containing either positive control crRNA (positive ctrl-**1/2**), unilluminated TOPO-crRNA-*slc45a2*-1-**1/2**, or blue-light-activated (irradiated immediately after injection) TOPO-crRNA-*slc45a2*-1 + 440 nm-**1/2** (440 nm, 60 $mW/cm^2$, 2 min). Albinism phenotypes were observed at 48 hrs post-injection. Dark-cultured embryos showed no albinism, confirming no background activity leakage. Blue-light irradiation significantly activated gene editing, and the dosage of 40 fmol crRNA/tracrRNA with 1.32 ng Cas9 (2.7 nL, TOPO-crRNA-*slc45a2*-1 + 440 nm-**2**) exhibited the most prominent editing effect, which was selected as the standard dosage for subsequent experiments.

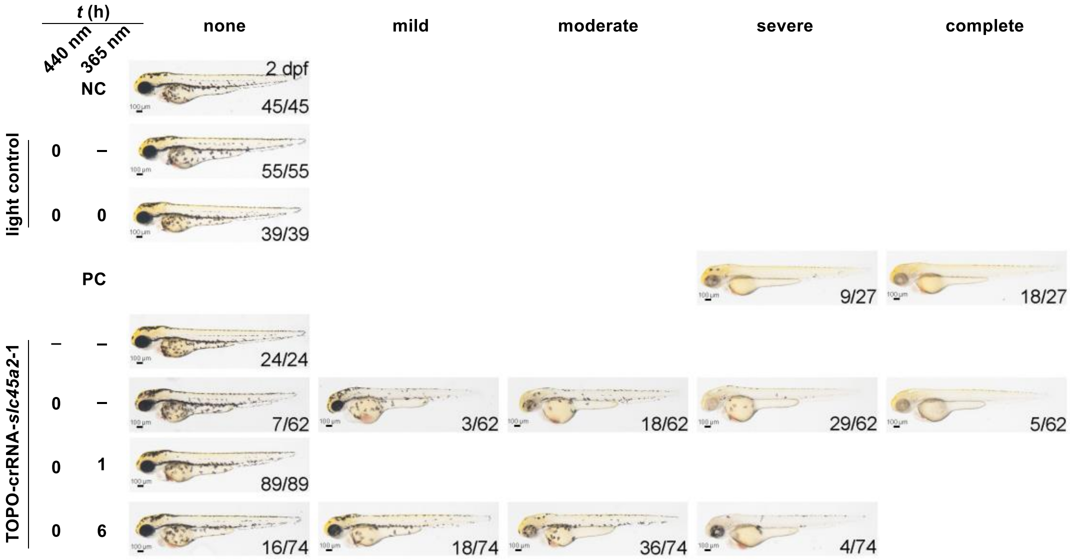


**Figure S4.** Representative bright-field images and quantitative analysis of zebrafish embryos showing varying degrees of albinism across different groups in the time-resolved gene editing assays using dual-wavelength-responsive TOPO-crRNA.

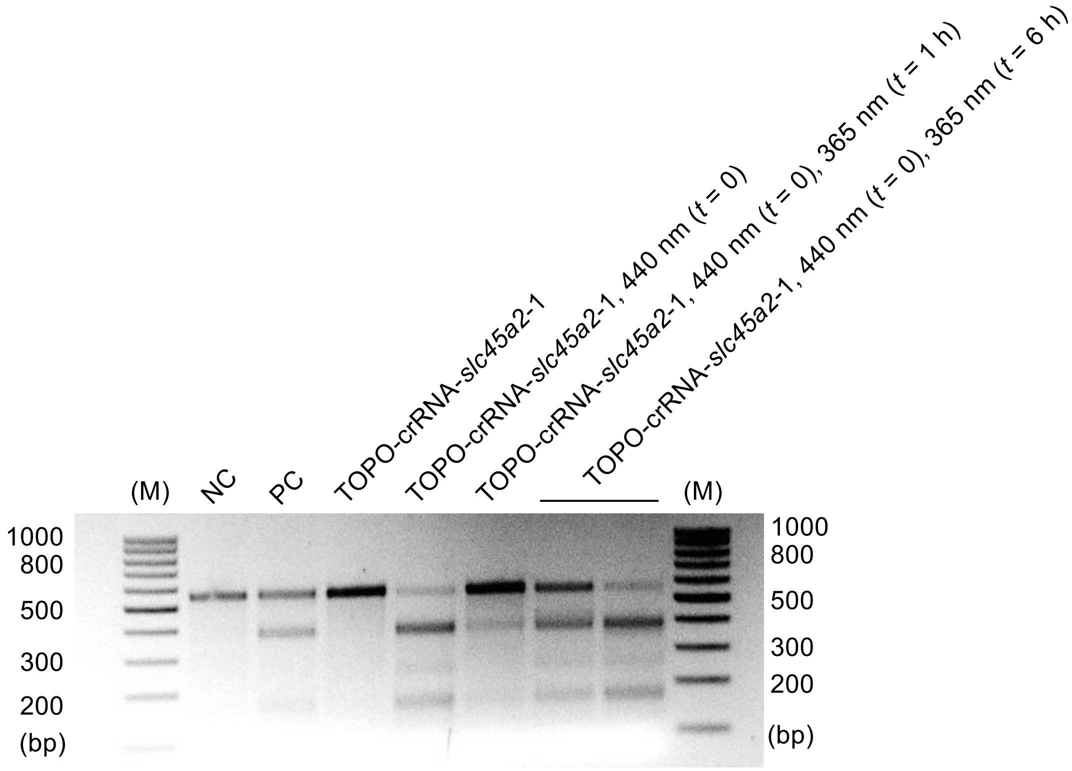


**Figure S5.** T7E1 assay for time-resolved gene editing in zebrafish embryos using dual-wavelength-responsive TOPO-crRNA. Agarose gel electrophoresis analysis of T7E1 cleavage products. Lanes are labeled as follows: M (DNA marker), blank control, positive control (PC), TOPO-crRNA-*slc45a2*-1, TOPO-crRNA-*slc45a2*-1 + 440 nm ($t = 0$), TOPO-crRNA-*slc45a2*-1 + 440 nm ($t = 0$), 365 nm ($t = 1$ hr), and TOPO-crRNA-*slc45a2*-1

+ 440 nm ($t$ = 0), 365 nm ($t$ = 6 hrs). For the 6 hrs group, two independent embryonic genomes were analyzed. Notably, while cleavage bands were visible in the 1 hr group, no obvious albino phenotypes or overlapping peaks in Sanger sequencing were detected, indicating that the residual editing activity at this time point was too low to be detected by phenotypic or sequencing analyses before being terminated by UV light. In contrast, prominent cleavage bands were observed in the 6 hrs group, which is consistent with the phenotypic observation and Sanger sequencing results.

| | guide Seq | Off-target Seq | mismatchPos | mismatch Count | cfdOfftargetScore | chrom | start | end | strand | locusDesc |
|---|---|---|---|---|---|---|---|---|---|---|
| off-target 1 | GGGGAAGGTTGATTATGCACGGG | AGGGAATGTTAATTATGCACTGG | *.....*...*......... | 3 | 0.514285714 | chr20 | 40510744 | 40510766 | + | intron:AL845365.1 |
| off-target 2 | GGGGAAGGTTGATTATGCACGGG | GGGAACAATTGATTATGCACAGG | ...*.***............ | 4 | 0.40909091 | chr17 | 39335269 | 39335291 | + | intergenic:zgc:174356-RF00001 |
| off-target 3 | GGGGAAGGTTGATTATGCACGGG | TGGGAAGGTTGGTTATGCTTAGG | *..........*......** | 4 | 0.116666667 | chr7 | 40560889 | 40560911 | + | exon:dnajb6b |

**Figure S6.** Predicted off-target sites for the zebrafish *slc45a2* gene. Genome-wide off-target prediction was performed using the CRISPOR tool. Based on descending cfdOfftargetScore, the top two highest-scoring off-target sites and the highest-scoring exonic site were selected.

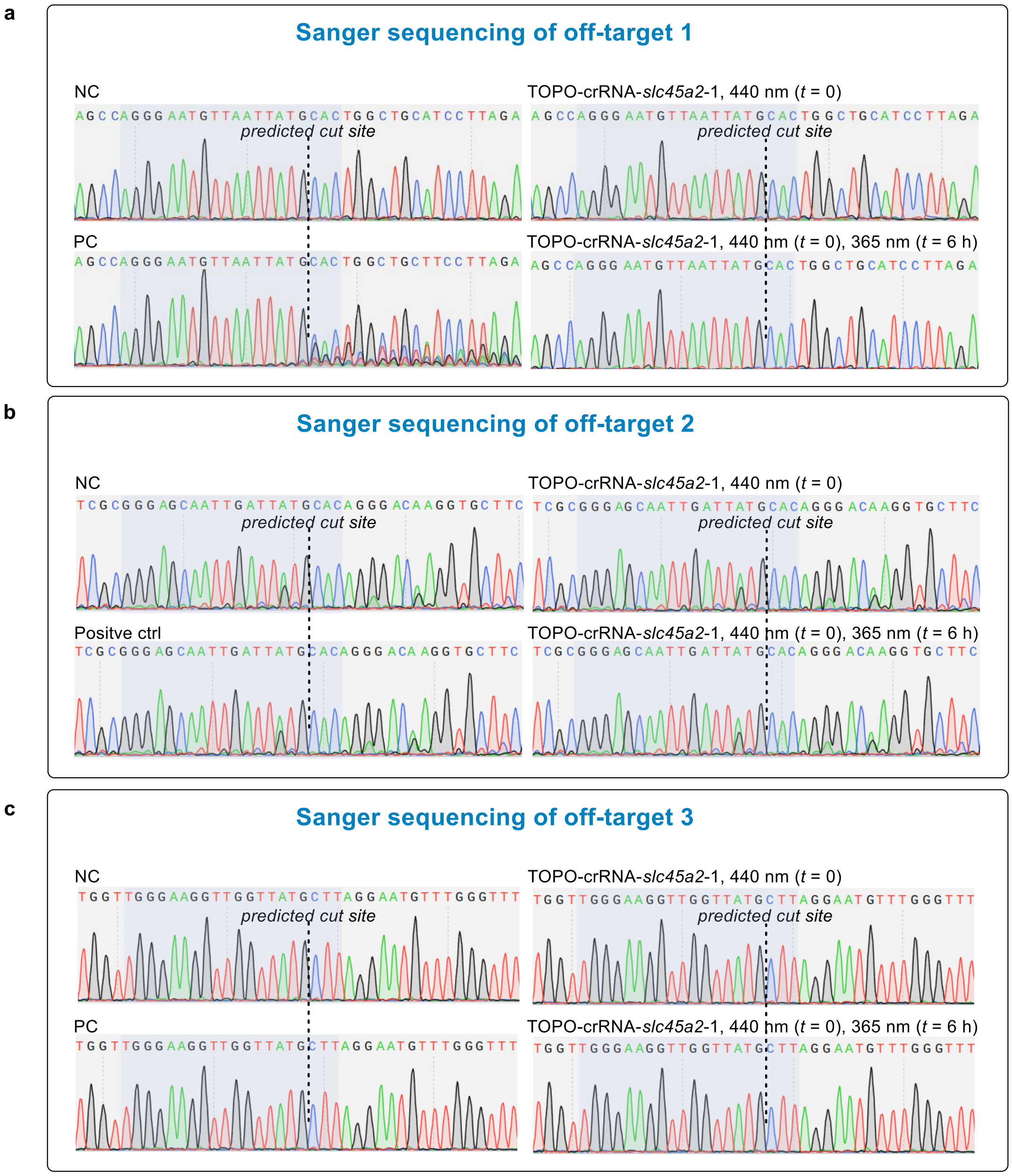


**Figure S7.** Sanger sequencing chromatograms of potential off-target sites for the zebrafish *slc45a2* gene. **(a-c)** Sequencing results for off-target 1, 2, and 3, respectively. Dashed lines indicate the predicted cut sites. The positive control group (embryos injected with RNPs containing unmodified crRNA-*slc45a2*) exhibited obvious overlapping peaks near the predicted cut site at off-target 1, indicative of off-target editing; whereas the experimental groups (TOPO-crRNA-*slc45a2*-1, 440 nm ($t = 0$) and TOPO-crRNA-*slc45a2*-1, 440 nm ($t = 0$), 365 nm ($t = 6$ hrs) displayed clean single peaks at this site. For off-target 2 and 3, no obvious overlapping peaks were observed across all groups. *(Note: Given the limited sensitivity of Sanger sequencing, these results only suggest the absence of high-frequency off-target events.)*

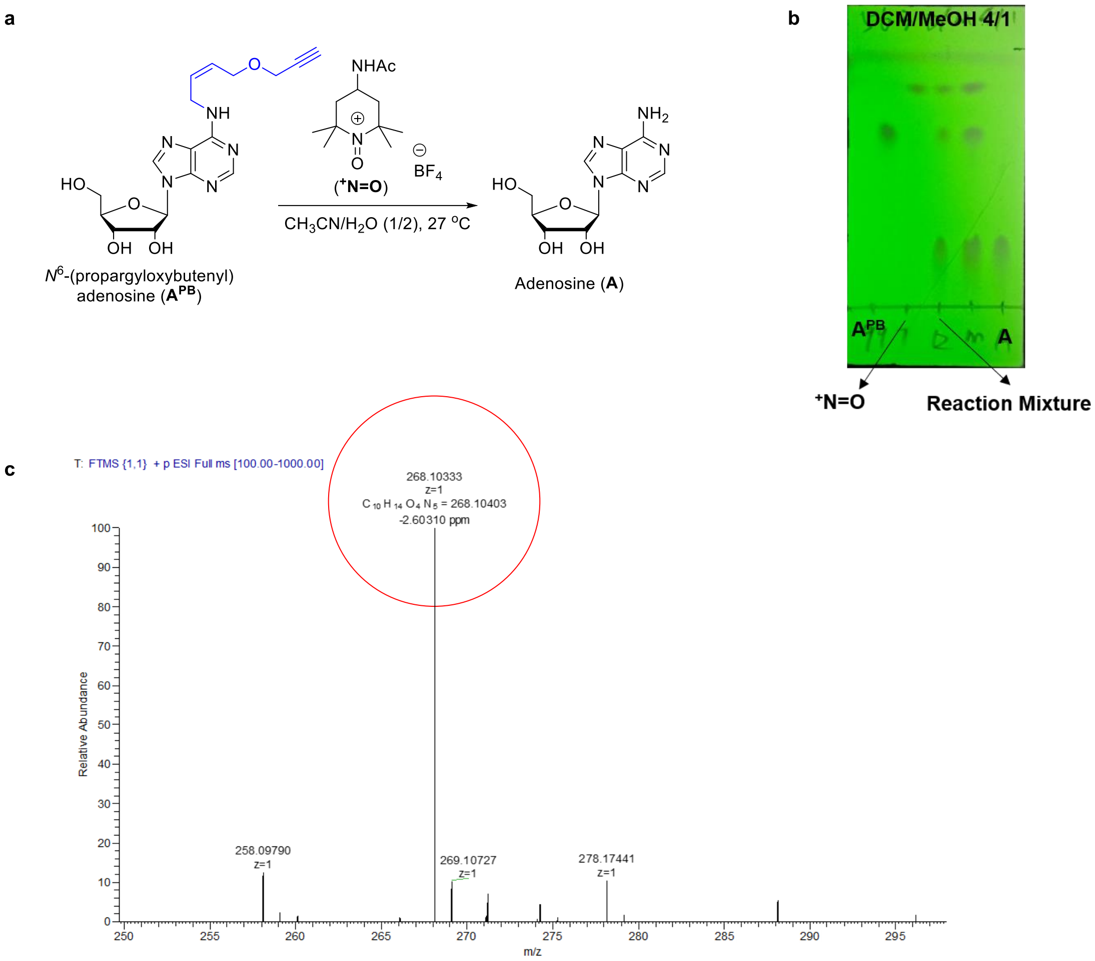


**Figure S8.** Validation of the small-molecule responsiveness of the $\mathbf{A}^{PB}$ to $\mathbf{^+N{=}O}$. **a.** Reaction scheme of the modified nucleoside **S19** with $\mathbf{^+N{=}O}$. **b.** TLC analysis of the reaction mixture (DCM/MeOH = 4/1). **c.** HRMS analysis of the reaction mixture. The generation of adenosine (**A**) was confirmed by TLC monitoring and HRMS analysis, thereby validating the small-molecule responsiveness of this nucleoside design.

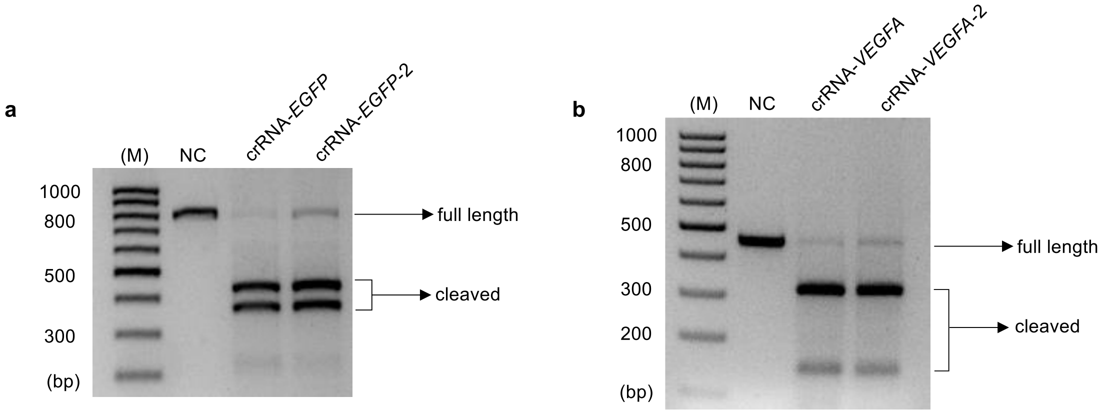


**Figure S9.** In vitro DNA cleavage assays of crRNA-*EGFP*-2 and crRNA-*VEGFA*-2. Both modified crRNAs retained the ability to guide Cas9-mediated DNA cleavage, exhibiting activities comparable to their respective wild-type crRNAs.

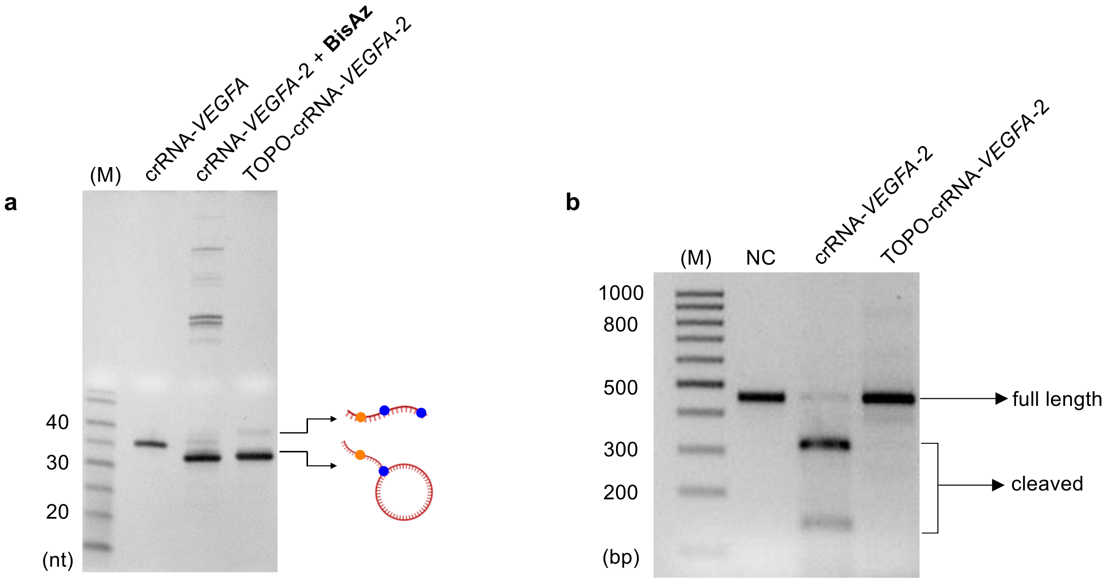


**Figure S10.** Preparation and in vitro DNA cleavage evaluation of TOPO-crRNA-*VEGFA*-2. **a.** Preparation, isolation, and purification of TOPO-crRNA-*VEGFA*-2. **b.** *In vitro* DNA cleavage assay showing that TOPO-crRNA-*VEGFA*-2 completely lost the ability to guide Cas9-mediated DNA cleavage.

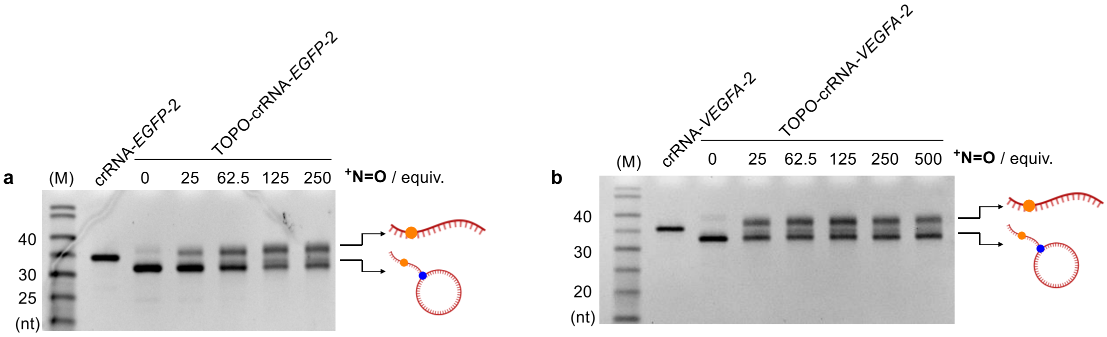


**Figure S11.** $\mathbf{^{+}N{=}O}$-induced ring opening of TOPO-crRNA-*EGFP*-2 and TOPO-crRNA-*VEGFA*-2. TOPO-crRNA-*EGFP*-2 and TOPO-crRNA-*VEGFA*-2 were incubated with freshly prepared $\mathbf{^{+}N{=}O}$ at different molar equivalent ratios at room temperature for 20 min. The topological unlocking was then analyzed by denaturing PAGE. As shown in **a-b**, both TOPO-crRNAs reacted with $\mathbf{^{+}N{=}O}$, generating linear crRNA bands with relatively slower migration.

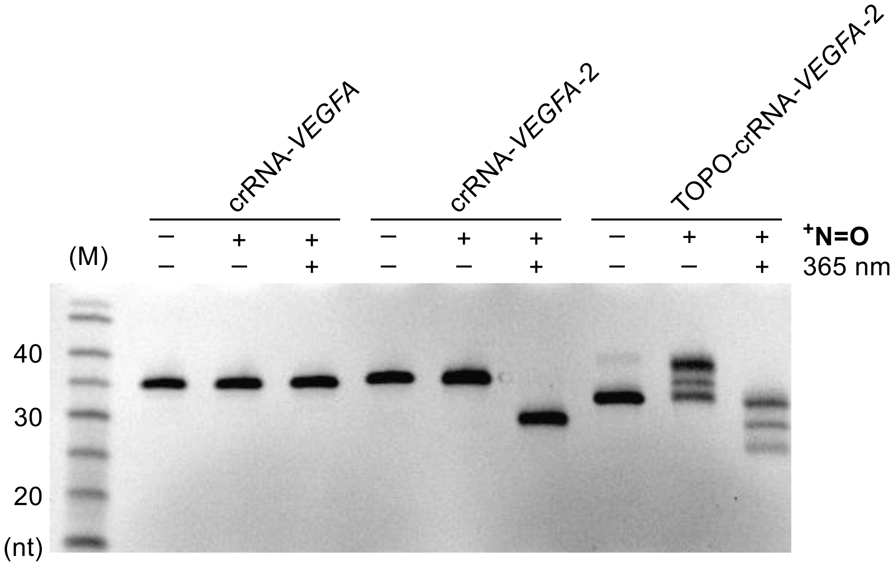



**Figure S12.** **$^{+}$N=O** treatment and photocleavage assays of small-molecule/light-responsive crRNA-*VEGFA*. crRNA-*VEGFA*, modified linear crRNA-*VEGFA*-2, and TOPO-crRNA-*VEGFA*-2 were subjected to no treatment (- -), **$^{+}$N=O** treatment alone (+ -), or **$^{+}$N=O** combined with 365 nm UV irradiation (+ +). Topological changes were analyzed by denaturing PAGE. The results showed that native crRNA was unaffected by these treatments. The linear modified crRNA underwent photocleavage upon UV irradiation, generating shorter fragment bands. Meanwhile, TOPO-crRNA-*VEGFA*-2 underwent topological unlocking upon **$^{+}$N=O** treatment to generate a linear crRNA with slower migration, which then cleaved upon further UV irradiation.

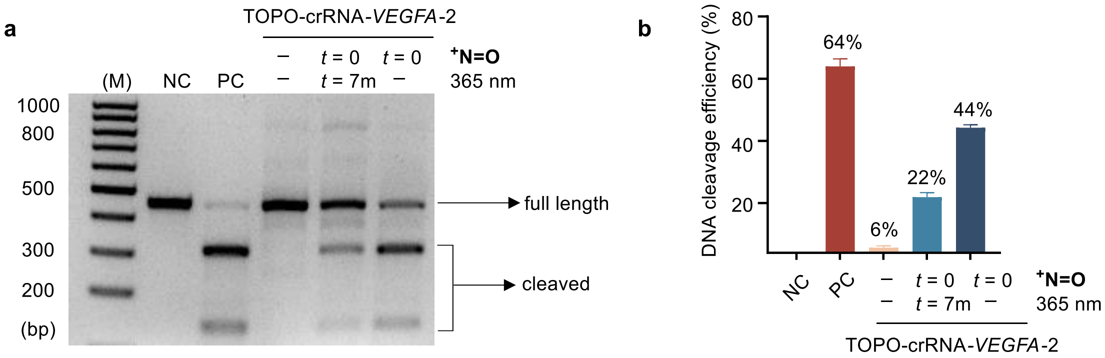



**Figure S13.** Real-time intervention of in vitro DNA cleavage using TOPO-crRNA-*VEGFA*-2. **a.** Agarose gel electrophoresis of cleavage products. Cleavage was initiated by **$^{+}$N=O**-induced ring-opening of TOPO-crRNA-*VEGFA*-2, with 365 nm UV irradiation introduced at 7 min (**$^{+}$N=O** (+), $t$=7, 365 nm (+)). The substrate remained intact without stimulation. The **$^{+}$N=O**-only group showed sustained cleavage, whereas mid-reaction UV irradiation markedly reduced cleavage bands, indicating rapid termination. **b.** Quantification of cleavage efficiency: UV-terminated group (22 ± 1.4)% *vs.* sustained reaction group (44 ± 1.4)%.

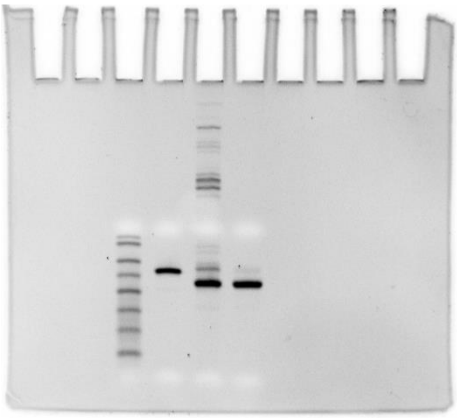

**Figure S14.** Full-size gel for Figure 2a.

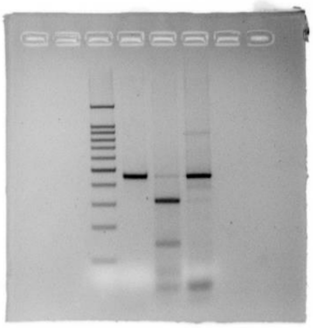

**Figure S15.** Full-size gel for Figure 2b.

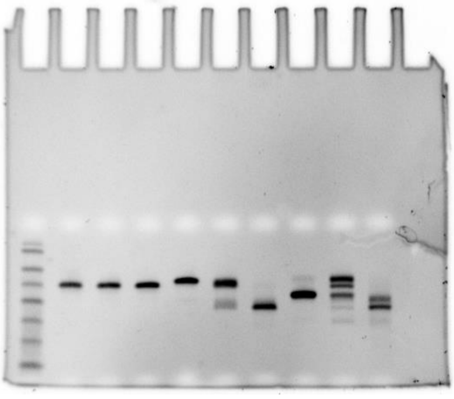

**Figure S16.** Full-size gel for Figure 2d.

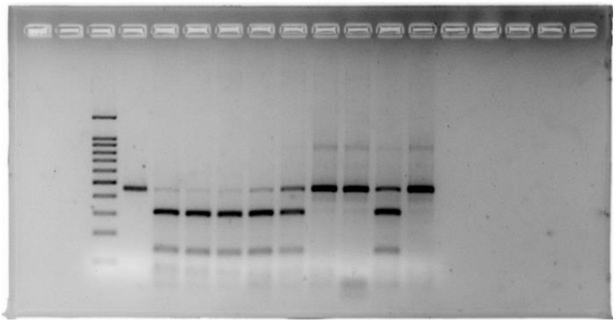

**Figure S17.** Full-size gel for Figure 2e.

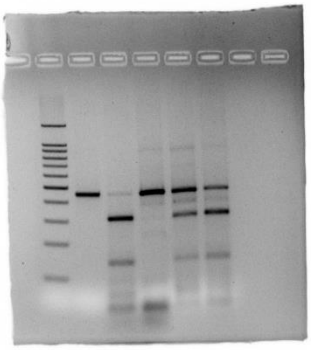

**Figure S18.** Full-size gel for Figure 2f.

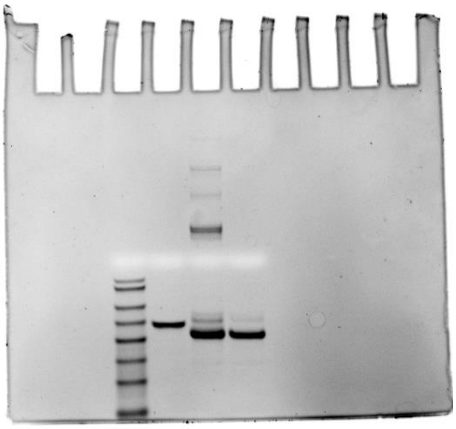

**Figure S19.** Full-size gel for Figure 4b.

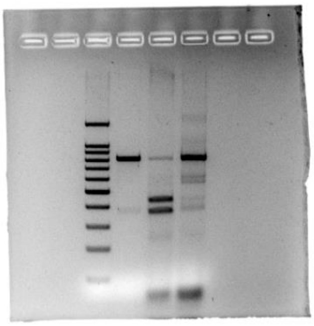

**Figure S20.** Full-size gel for Figure 4c.

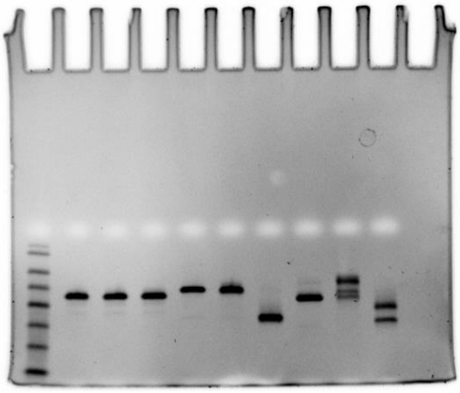

**Figure S21.** Full-size gel for Figure 4e.

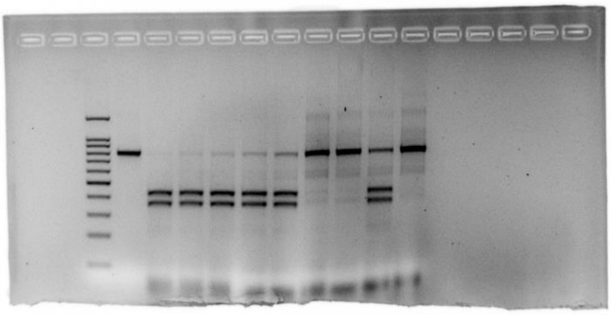

**Figure S22.** Full-size gel for Figure 4f.

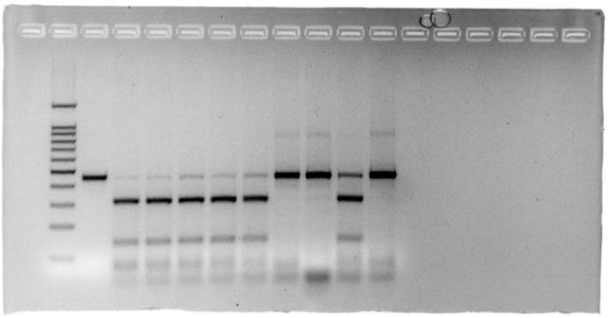

**Figure S23.** Full-size gel for Figure 4g.

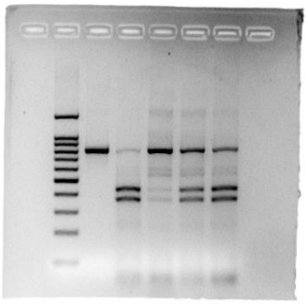

**Figure S24.** Full-size gel for Figure 4h.

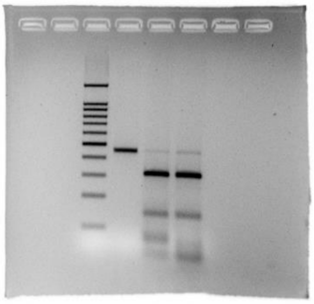

**Figure S25.** Full-size gel for Figure S1.

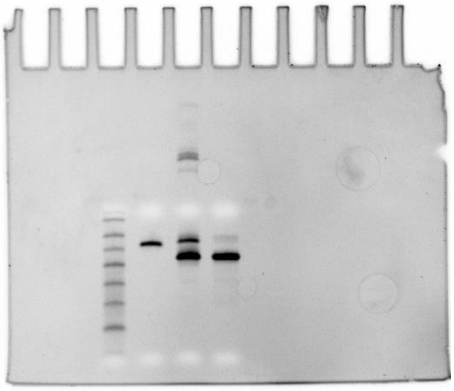

**Figure S26.** Full-size gel for Figure S2.

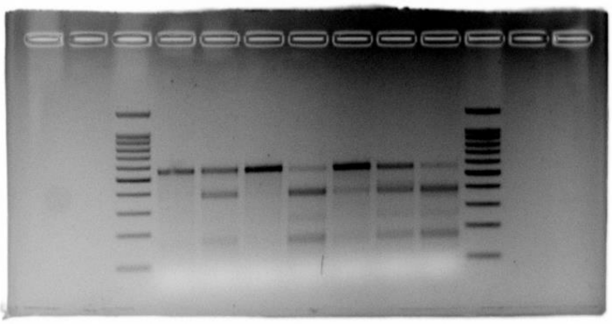

**Figure S27.** Full-size gel for Figure S5.

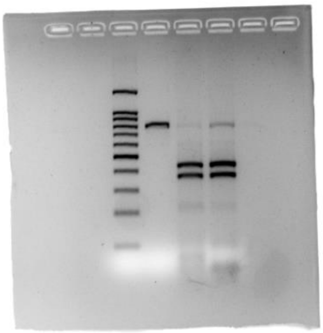

**Figure S28.** Full-size gel for Figure S9a.

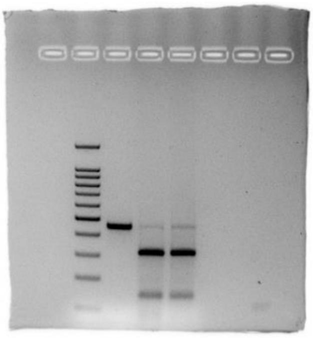

**Figure S29.** Full-size gel for Figure S9b.

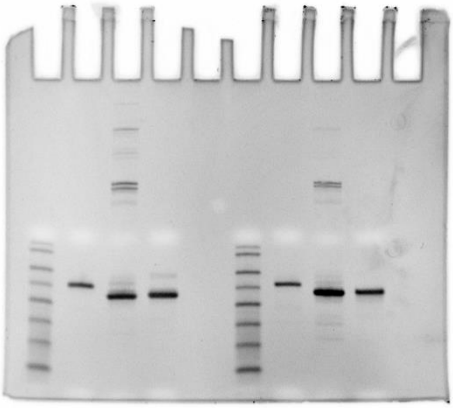

**Figure S30.** Full-size gel for Figure S10a. (**The leftmost four lanes**)

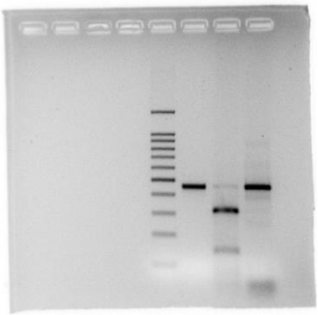

**Figure S31.** Full-size gel for Figure S10b.

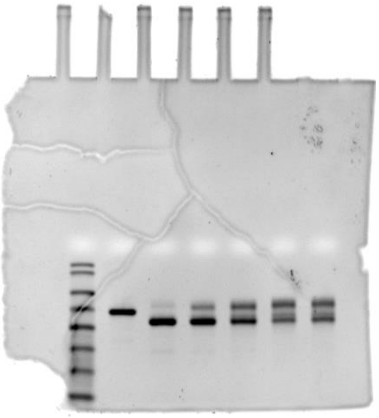

**Figure S32.** Full-size gel for Figure S11a.

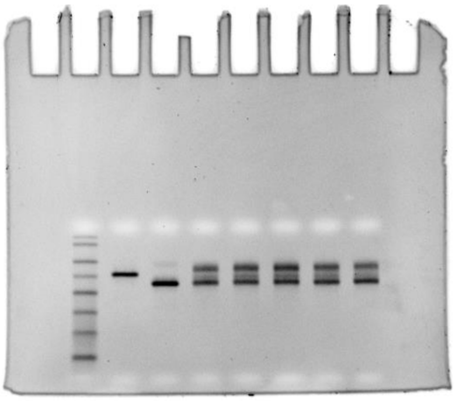

**Figure S33.** Full-size gel for Figure S11b.

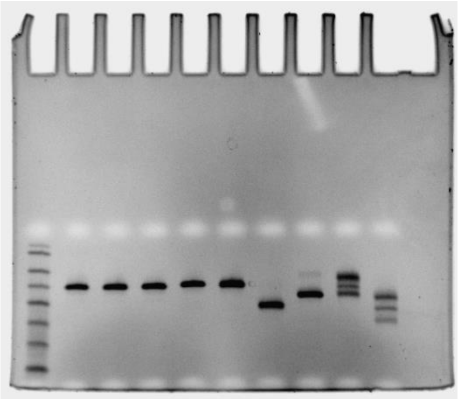

**Figure S34.** Full-size gel for Figure S12.

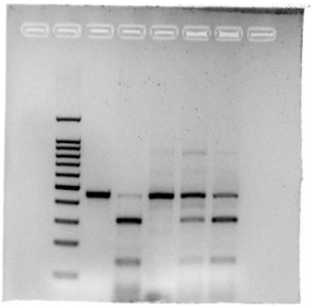

**Figure S35.** Full-size gel for Figure S13a.

### 4. Supplementary Tables

**Table S1 Sequence information of oligonucleotides**

| Oligonucleotides | Sequence (5’-3’) |
| --- | --- |
| crRNA-*VEGFA* | UCA GAU GUG ACAAGC CGA GGG UUU UAG AGC UAU GCU |
| crRNA-*VEGFA*-1 | UCA GA/**L**/ GUG AC/**A1**/ AGC CGA GGG UUU UAG AGC U/**A1**/U GCU |
| crRNA-*slc45a2* | GGG GAA GGU UGA UUA UGC ACG UUU UAG AGC UAU GCU |
| crRNA-*slc45a2*-1 | GGG GA/**L**/ GGU UG/**A1**/ UUA UGC ACG UUU UAG AGC U/**A1**/U GCU |
| crRNA-*EGFP* | GGG CAC GGG CAG CUU GCC GGG UUU UAG AGC UAU GCU |
| crRNA-*EGFP*-2 | GGG CA/**L**/ GGG C/**A2**/G CUU GCC GGG UUU UAG AGC U/**A2**/U GCU |
| crRNA-*VEGFA*-2 | UCA GA/**L**/ GUG AC/**A2**/ AGC CGA GGG UUU UAG AGC U/**A2**/U GCU |
| VEGFA-F | CAG GGC TGG GGC TGT TCT CAT AC |
| VEGFA-R | GTA TGT GGG TGG GTG TGT CTA CAG |
| VEGFA-F1 | CCT CTC TGC TCT TAT GGT GCC |
| VEGFA-R1 | TCC GGG CTC GGT GAT TTA G |
| EGFP-F | CGG TTT GAC TCA CGG GGA TT |
| EGFP-R | CTC GAT GTT GTG GCG GAT CT |
| slc45a2-FW | CTT ACT GAG GAC CAG CCT TGC |
| slc45a2-RV | ACC ATG ACC TGT GTG GAC C |

| Oligonucleotides | Sequence (5’-3’) |
| --- | --- |
| off1-FW | GGC TTC ACT GCA CTA AGC TGA |
| off1-RV | GCA CGA GGA GAC AAT CCG |
| off2-FW | CTC CAT TCT TCC ACG CCA CC |
| off2-RV | CAG ACA GTT CAG CAA CAG GC |
| off3-FW | GCT CCA GTT TCA AGC ACT TAT GGA TG |
| off3-RV | GTG TCA TTG CAG TAT TGT AGA GAA CG |

**L:**

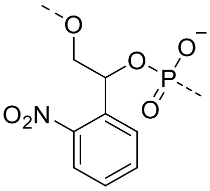



**A1:**

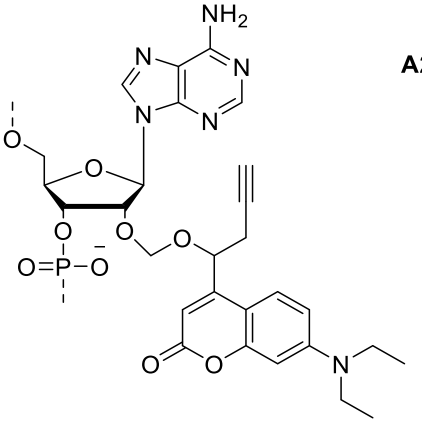



**A2:**

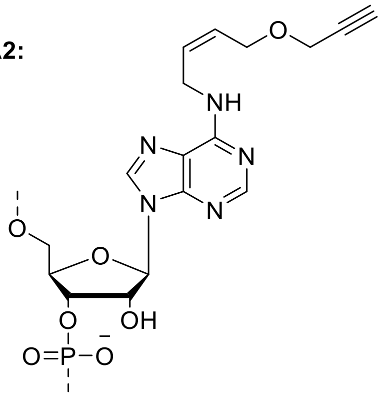



**Table S2 Composition of the PCR reaction mixture for amplification of the *VEGFA* target locus using genomic DNA from HEK293T-EGFP-Cas9 cells as the template**

| Component | Stock Concentration | Final Concentration | Volume |
| --- | --- | --- | --- |
| 2× Easy-Load PCR Master Mix | 2× | 1× | 25 μL |
| Forward primer | 10 μM | 0.4 μM | 2 μL |
| Reverse primer | 10 μM | 0.4 μM | 2 μL |
| Template (genomic DNA) | — | 4 ng/μL | X μL |
| Nuclease-free water | — | — | (21−X) μL |

**Table S3 Thermal cycling program for PCR amplification of the *VEGFA* target locus using genomic DNA from HEK293T-EGFP-Cas9 cells as the template**

| Step | Temperature | Time | Cycles |
| --- | --- | --- | --- |
| Initial denaturation | 95 °C | 3 min | 1 |
| Denaturation | 95 °C | 15 sec | 35 |
| Annealing | 65 °C | 15 sec | 35 |
| Extension | 72 °C | 30 sec | 35 |
| Final extension | 72 °C | 10 min | 1 |
| Hold | 4 °C | ∞ | — |

**Table S4 Composition of the PCR reaction mixture for the second round of nested PCR**

| Component | Stock concentration | Final concentration | Volume |
| --- | --- | --- | --- |
| 2× Easy-Load PCR Master Mix | 2× | 1× | 25 µL |
| Forward primer | 10 µM | 0.4 µM | 2 µL |
| Reverse primer | 10 µM | 0.4 µM | 2 µL |
| Template (first-round PCR product) | — | 1 pg/µL | X µL |
| Nuclease-free water | — | — | (21−X) µL |

**Table S5 Thermal cycling program for the second round of nested PCR**

| Step | Temperature | Time | Cycles |
| --- | --- | --- | --- |
| Initial denaturation | 95 °C | 5 min | 1 |
| Denaturation | 95 °C | 30 sec | 35 |

| Step | Temperature | Time | Cycles |
| --- | --- | --- | --- |
| Annealing | 59 °C | 30 sec | 35 |
| Extension | 72 °C | 30 sec | 35 |
| Final extension | 72 °C | 10 min | 1 |
| Hold | 4 °C | ∞ | — |

**Table S6 Composition of the PCR reaction mixture using the pEGFP-N1 plasmid as template**

| Component | Stock concentration | Final concentration | Volume |
| --- | --- | --- | --- |
| 2× Easy-Load PCR Master Mix | 2× | 1× | 25 μL |
| Forward primer | 10 μM | 0.4 μM | 2 μL |
| Reverse primer | 10 μM | 0.4 μM | 2 μL |
| Template (pEGFP-N1) | — | 1 ng/μL | X μL |
| Nuclease-free water | — | — | (21−X) μL |

**Table S7 Thermal cycling program for PCR amplification of pEGFP-N1**

| Step | Temperature | Time | Cycles |
| --- | --- | --- | --- |
| Initial denaturation | 95 °C | 3 min | 1 |
| Denaturation | 95 °C | 30 sec | 35 |
| Annealing | 55 °C | 30 sec | 35 |
| Extension | 72 °C | 1 min | 35 |
| Final extension | 72 °C | 5 min | 1 |
| Hold | 12 °C | ∞ | — |

**Table S8 Composition of RNP complexes**

| Component | Volume / µL |
| --- | --- |
| crRNA-*slc45a2* / TOPO-crRNA-*slc45a2*-1 (35 µM) | 1.14 |
| tracrRNA (200 µM) | 0.2 |
| Cas9 (1 mg/mL) | 1.3 |
| Total volume | 2.64 |

**Table S9 Composition of the PCR reaction mixture for amplification of the *slc45a2* target locus using zebrafish genomic DNA as template**

| Component | Stock concentration | Final concentration | Volume |
| --- | --- | --- | --- |
| 2× Easy-Load PCR Master Mix | 2× | 1× | 25 µL |
| Forward primer | 10 µM | 0.4 µM | 2 µL |
| Reverse primer | 10 µM | 0.4 µM | 2 µL |
| Template (genomic DNA from zebrafish embryos) | — | — | 4 µL |
| Nuclease-free water | — | — | 17 µL |

**Table S10 Thermal cycling program for PCR amplification of the *slc45a2* target locus from zebrafish genomic DNA**

| Step | Temperature | Time | Cycles |
| --- | --- | --- | --- |
| Initial denaturation | 95 °C | 3 min | 1 |
| Denaturation | 95 °C | 30 sec | 35 |
| Annealing | 59 °C | 30 sec | 35 |
| Extension | 72 °C | 40 sec | 35 |

| **Step** | **Temperature** | **Time** | **Cycles** |
| --- | --- | --- | --- |
| Final extension | 72 °C | 2 min | 1 |
| Hold | 4 °C | ∞ | — |

**Table S11 Reaction setup for T7EI assay**

| **Component** | **Volume** |
| --- | --- |
| T7 Endonuclease I Reaction Buffer (10 ×) | 1 μL |
| PCR product DNA (100 ng) | X μL |
| Nuclease-free water | To 9.5 μL |

**Table S12 Annealing program for the T7EI assay**

| **Temperature** | **Time** |
| --- | --- |
| 95 °C | 5 min |
| 95 °C to 85 °C | −2 °C/s |
| 85 °C to 25 °C | −0.1 °C/s |
| 4 °C | ∞ |

*T7EI assay: Reactions were set up in 0.2 mL nuclease-free microcentrifuge tubes according to Table S11, and DNA denaturation and annealing were conducted in a thermal cycler according to Table S12. Afterward, 0.5 μL of T7 Endonuclease I was added to each tube, vortexed, and incubated at 37 °C for 15 min in a metal bath. The reaction was stopped by adding 1 μL of 0.25 M EDTA.*

**Table S13 Composition of the PCR reaction mixture for amplification of predicted off-target sites using zebrafish genomic DNA as template**

| **Component** | **Stock concentration** | **Final concentration** | **Volume** |
| --- | --- | --- | --- |
| 2× Easy-Load PCR Master Mix | 2× | 1× | 25 μL |

| Component | Stock concentration | Final concentration | Volume |
| --- | --- | --- | --- |
| Forward primer | 10 µM | 0.4 µM | 2 µL |
| Reverse primer | 10 µM | 0.4 µM | 2 µL |
| Template (genomic DNA from zebrafish embryos) | — | — | 4 µL |
| Nuclease-free water | — | — | 17 µL |

**Table S14 Thermal cycling program for PCR amplification of predicted off-target sites using zebrafish genomic DNA as template**

| Step | Temperature | Time | Cycles |
| --- | --- | --- | --- |
| Initial denaturation | 95 °C | 3 min | 1 |
| Denaturation | 95 °C | 30 sec | 35 |
| Annealing | 58 °C | 30 sec | 35 |
| Extension | 72 °C | 30 sec | 35 |
| Final extension | 72 °C | 5 min | 1 |
| Hold | 4 °C | ∞ | — |

### 5. NMR and Mass Spectra

$^1H$ NMR (300 MHz, $CDCl_3$) spectrum of **S2**

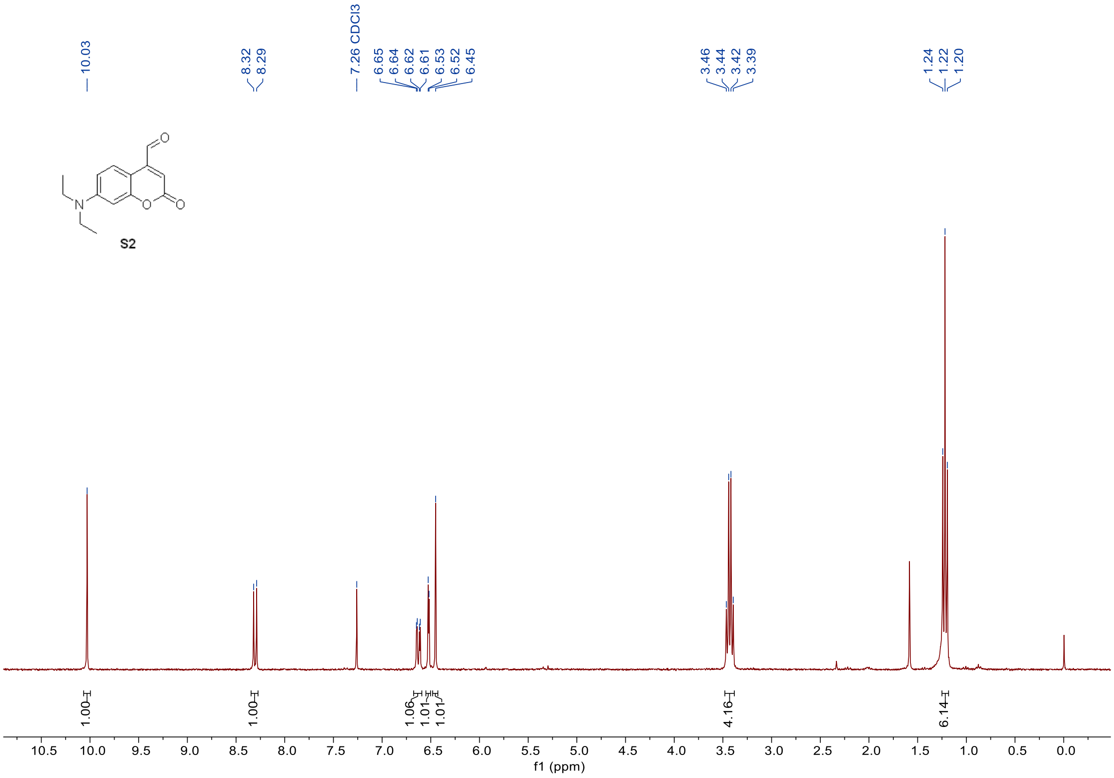



$^{13}C$ NMR (126 MHz, $CDCl_3$) spectrum of **S2**

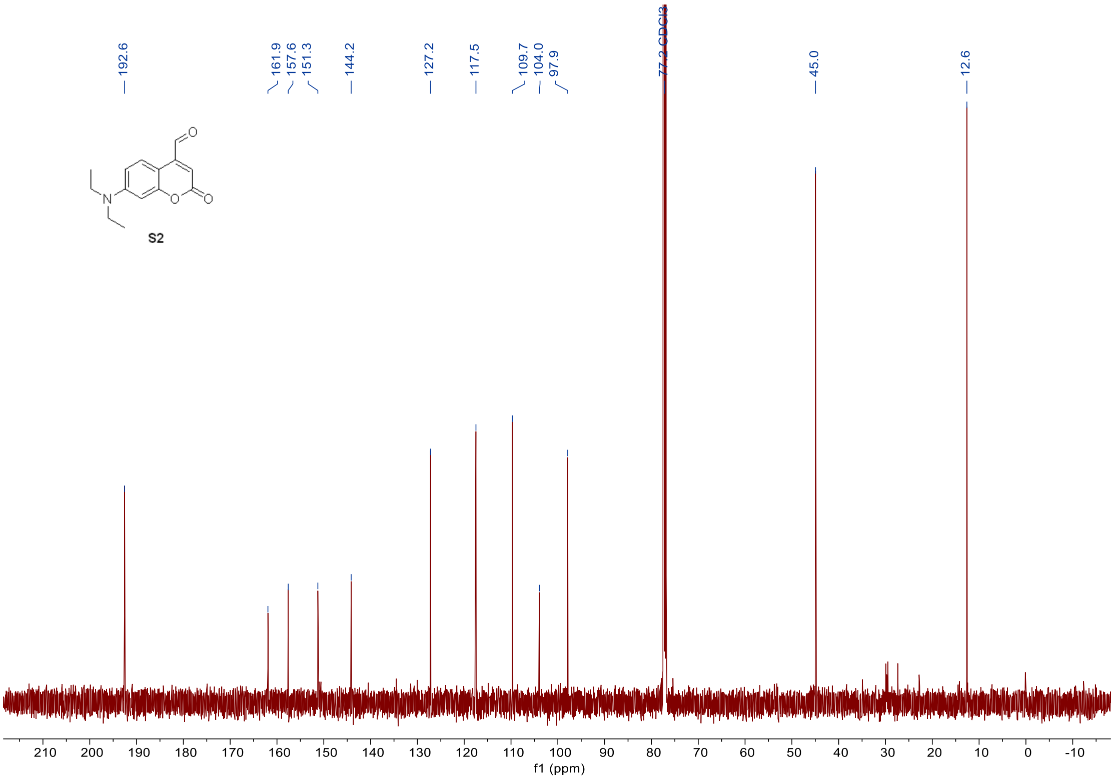

#### $^{1}H$ NMR (300 MHz, $CDCl_3$) spectrum of **S3**

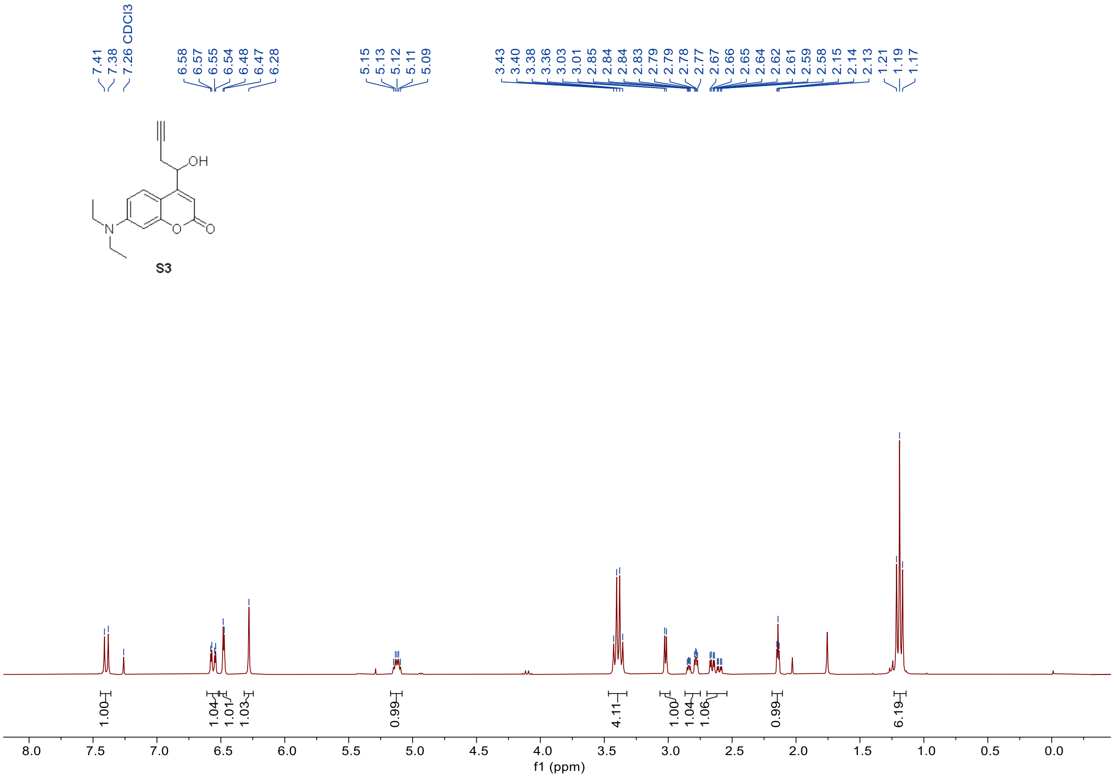


#### $^{13}C$ NMR (126 MHz, $CDCl_3$) spectrum of **S3**

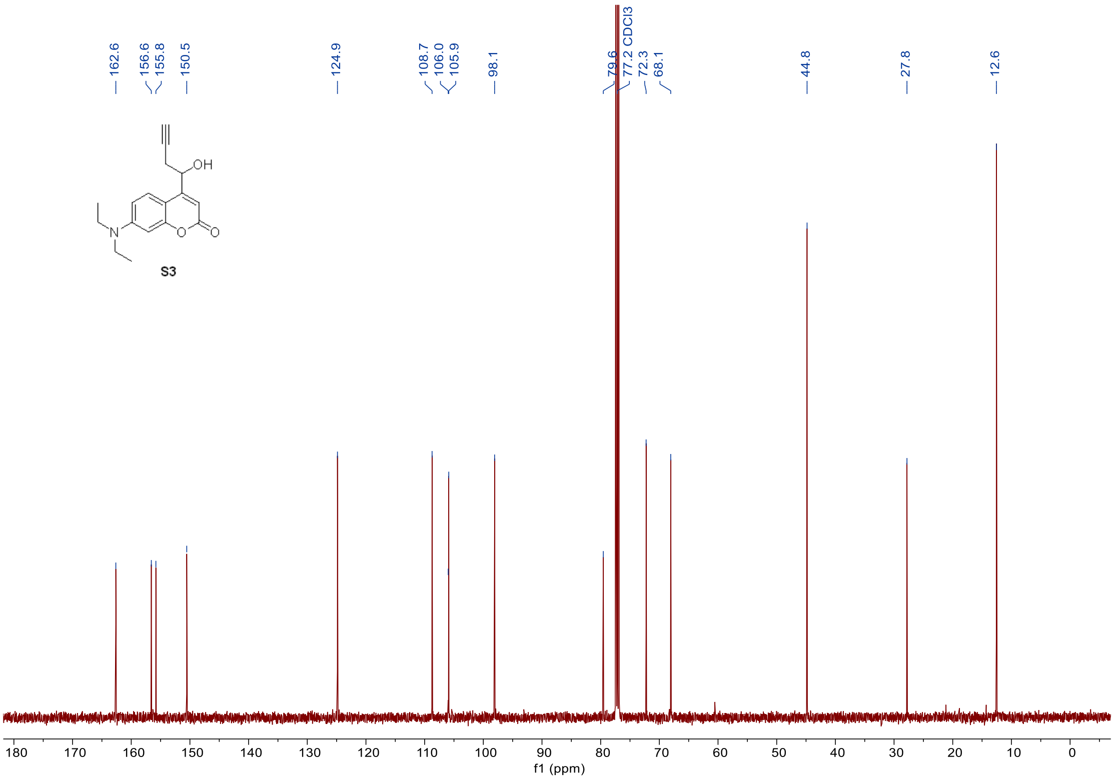

### HRMS spectrum of **S3**

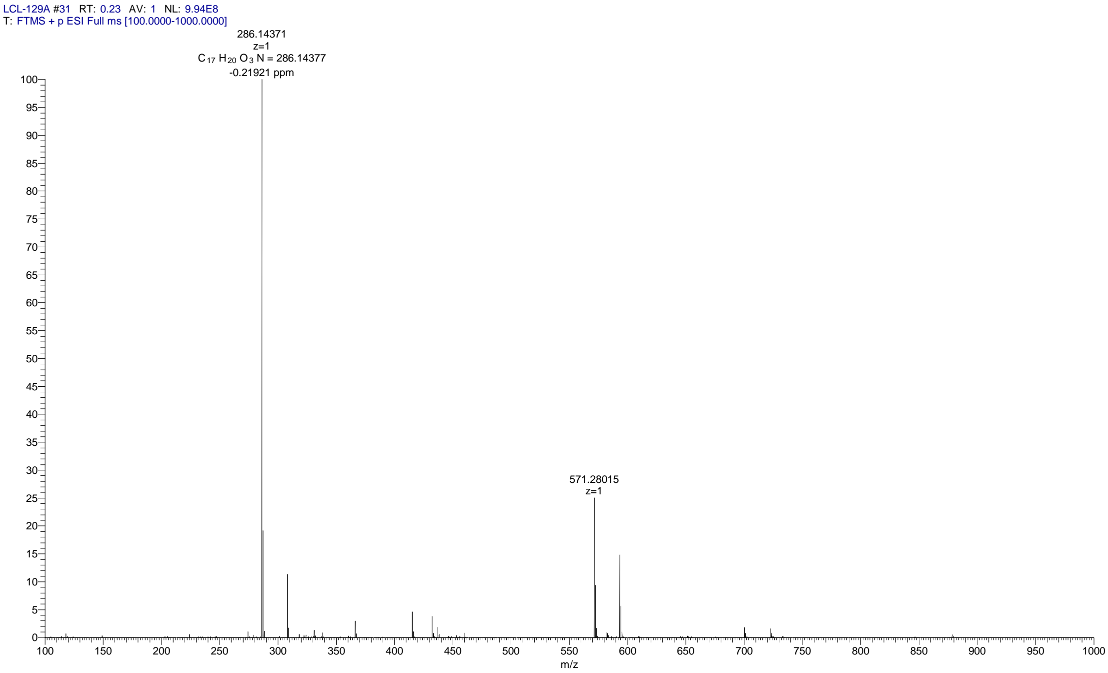


### $^1H$ NMR (400 MHz, $CDCl_3$) spectrum of **S4**

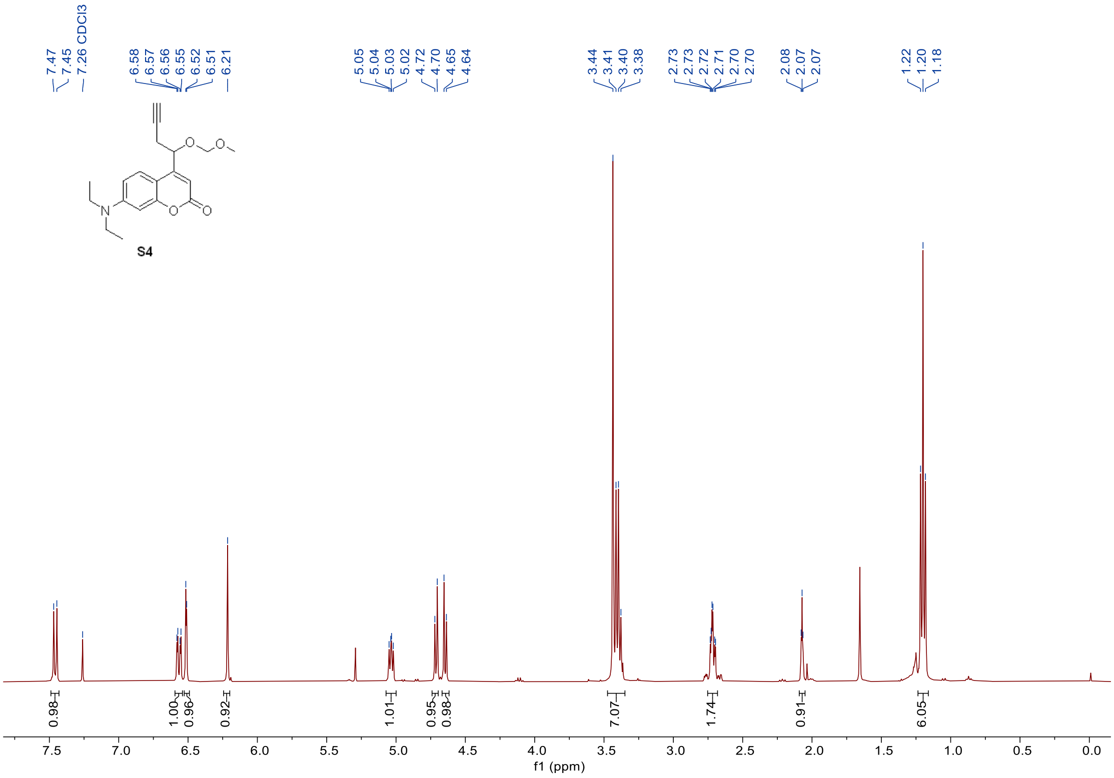

#### $^{13}C$ NMR (101 MHz, $CDCl_3$) spectrum of **S4**

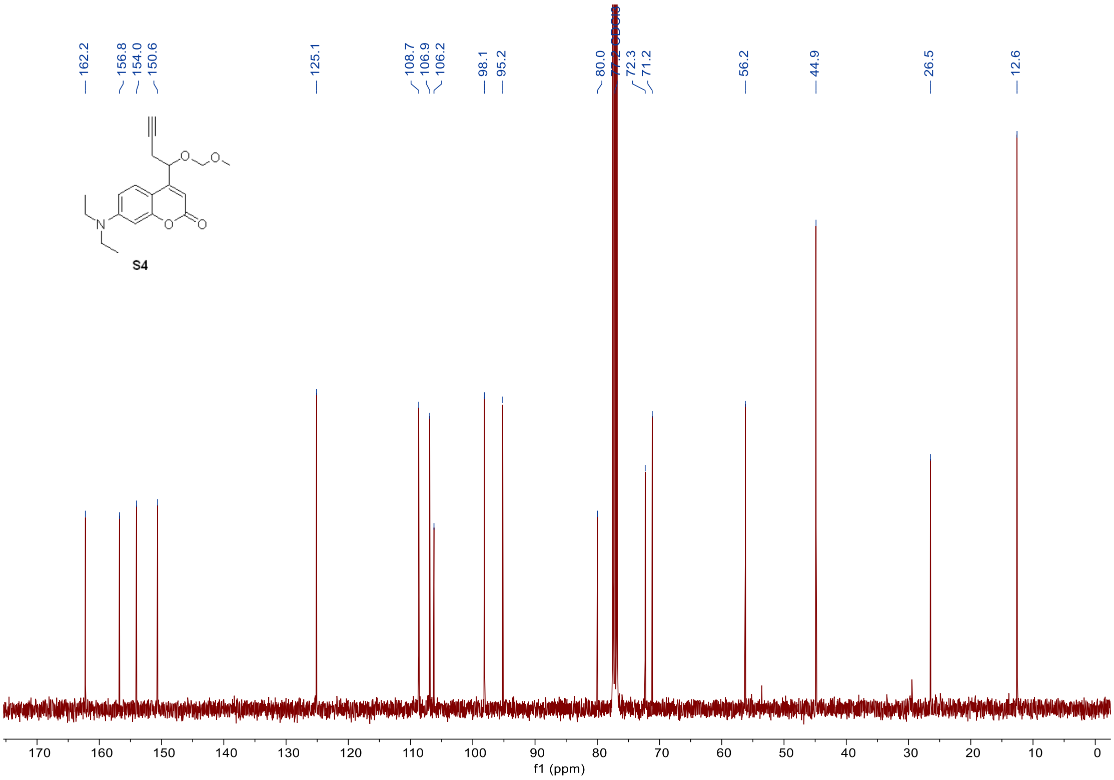


#### HRMS spectrum of **S4**

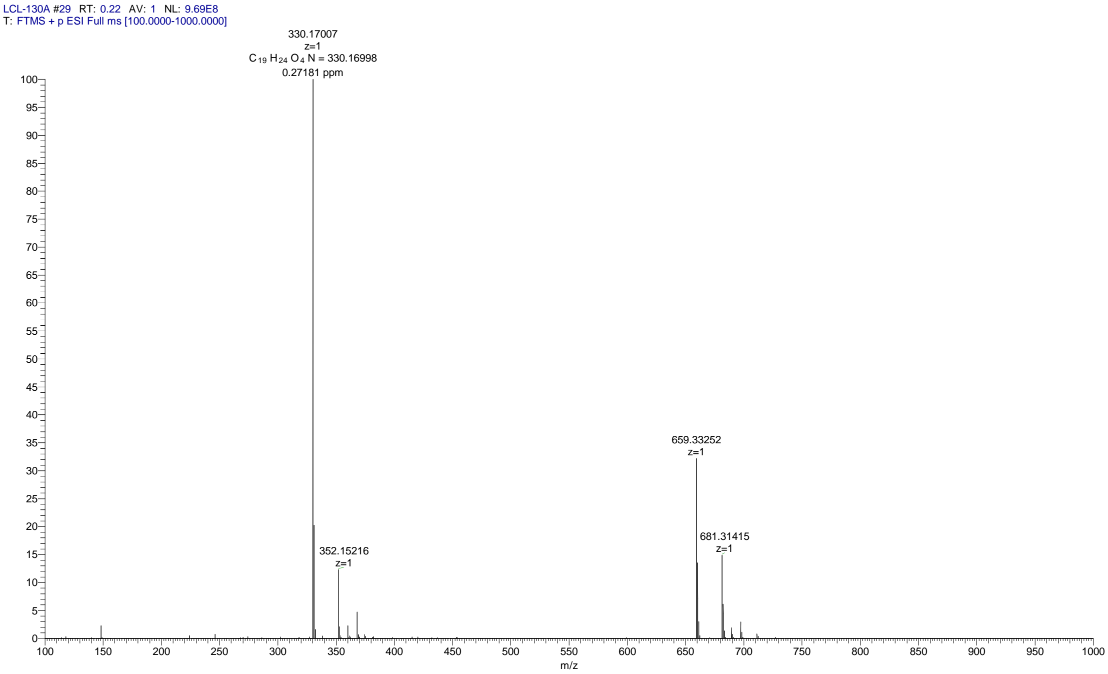

$^1H$ NMR (300 MHz, $CDCl_3$) spectrum of **S5**

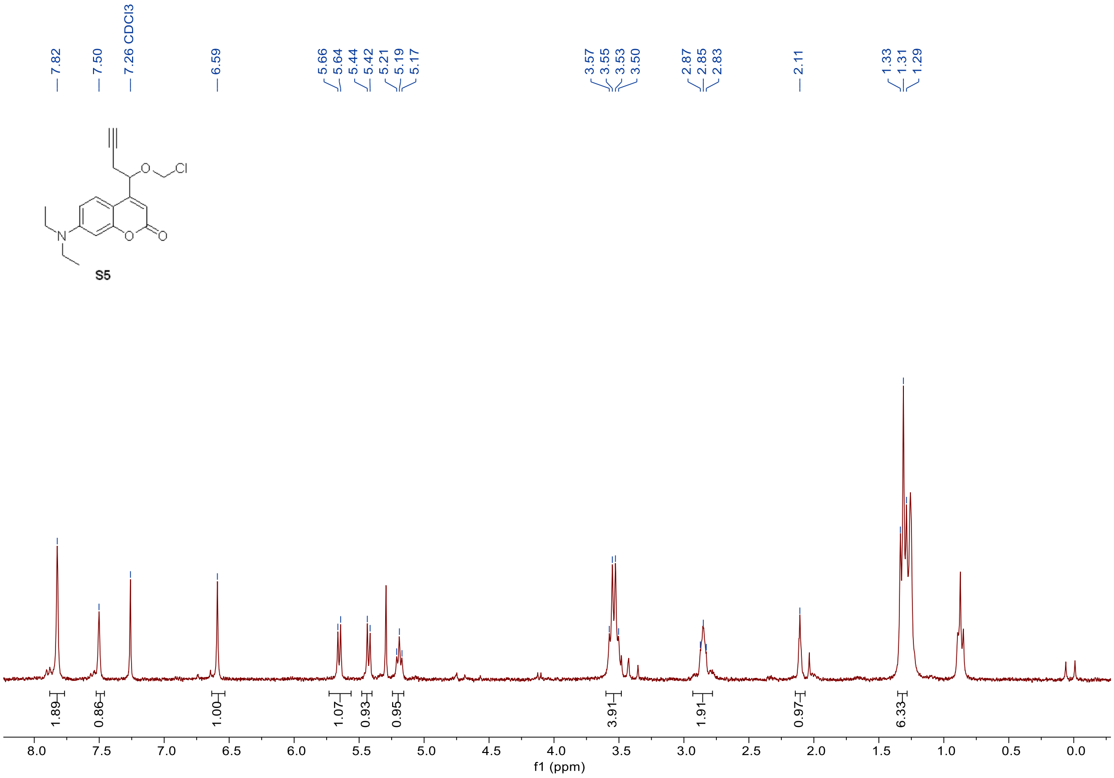


$^1H$ NMR (500 MHz, $CDCl_3$) spectrum of **S7 (S7a)**

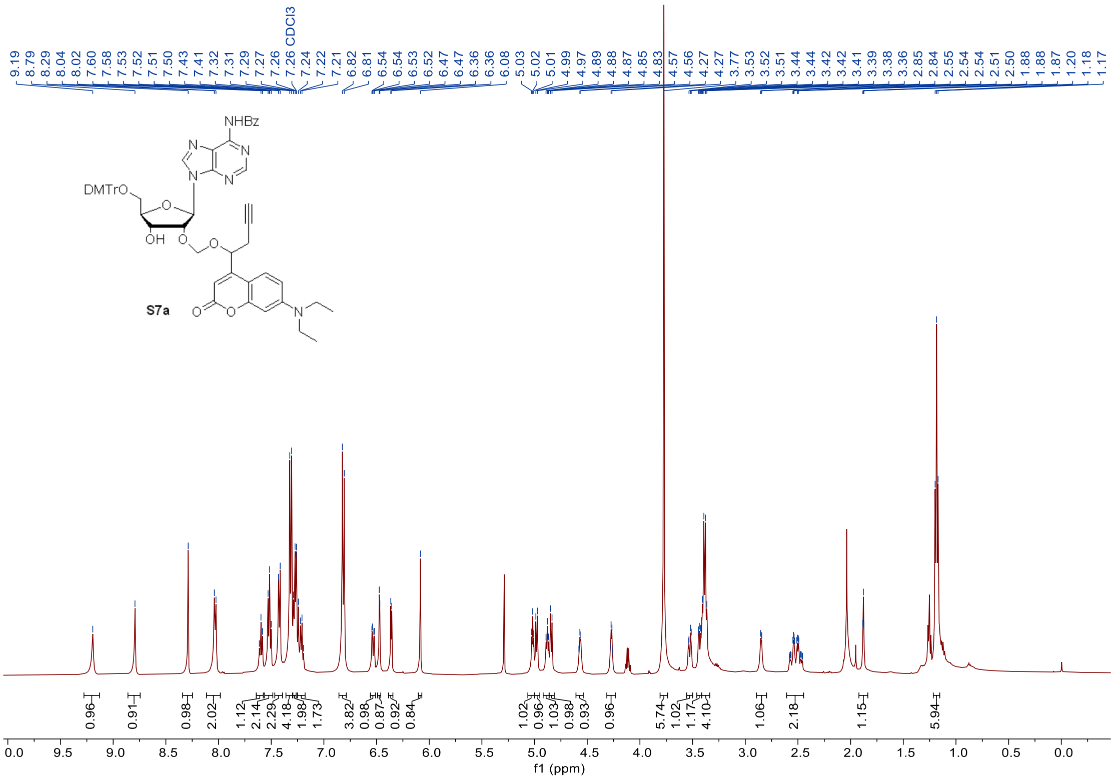

#### 2D $^1H$–$^1H$ COSY spectrum of **S7 (S7a)**

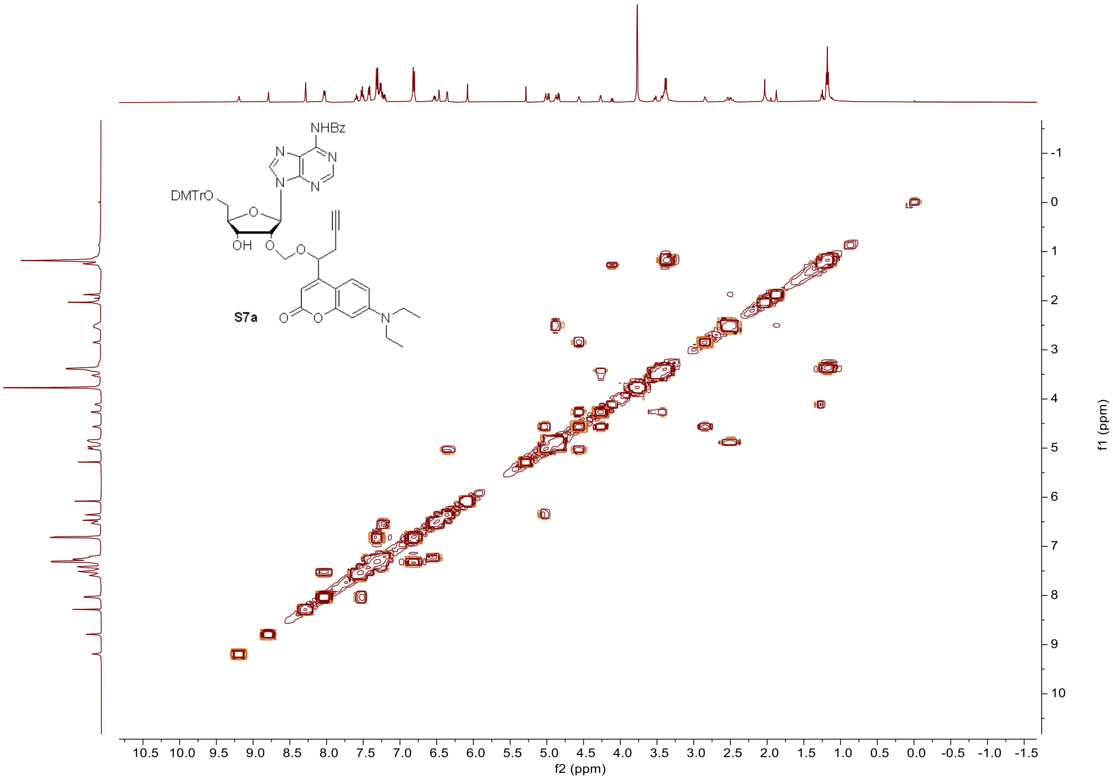


#### $^{13}C$ NMR (126 MHz, $CDCl_3$) spectrum of **S7 (S7a)**

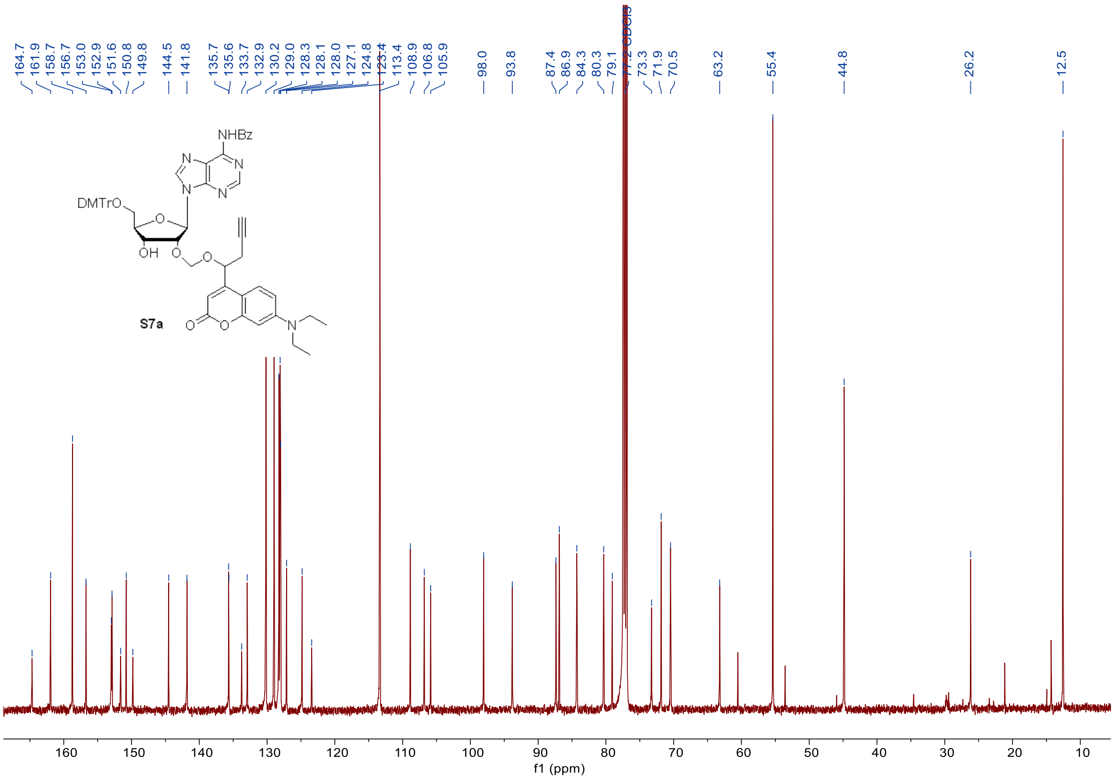

#### HRMS spectrum of **S7 (S7a)**

lcl-132a #19 RT: 0.15 AV: 1 SB: 5 0.00-0.04 NL: 3.93E8
T: FTMS + p ESI Full ms [200.0000-2000.0000]

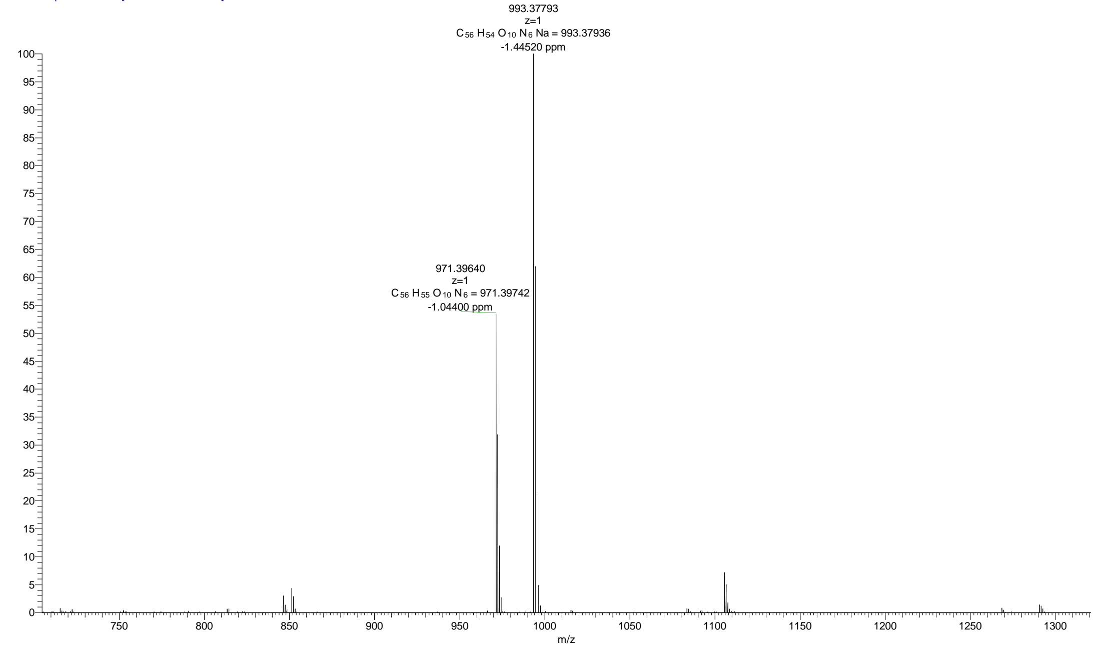


#### $^1H$ NMR (500 MHz, $CDCl_3$) spectrum of **S7 (S7b)**

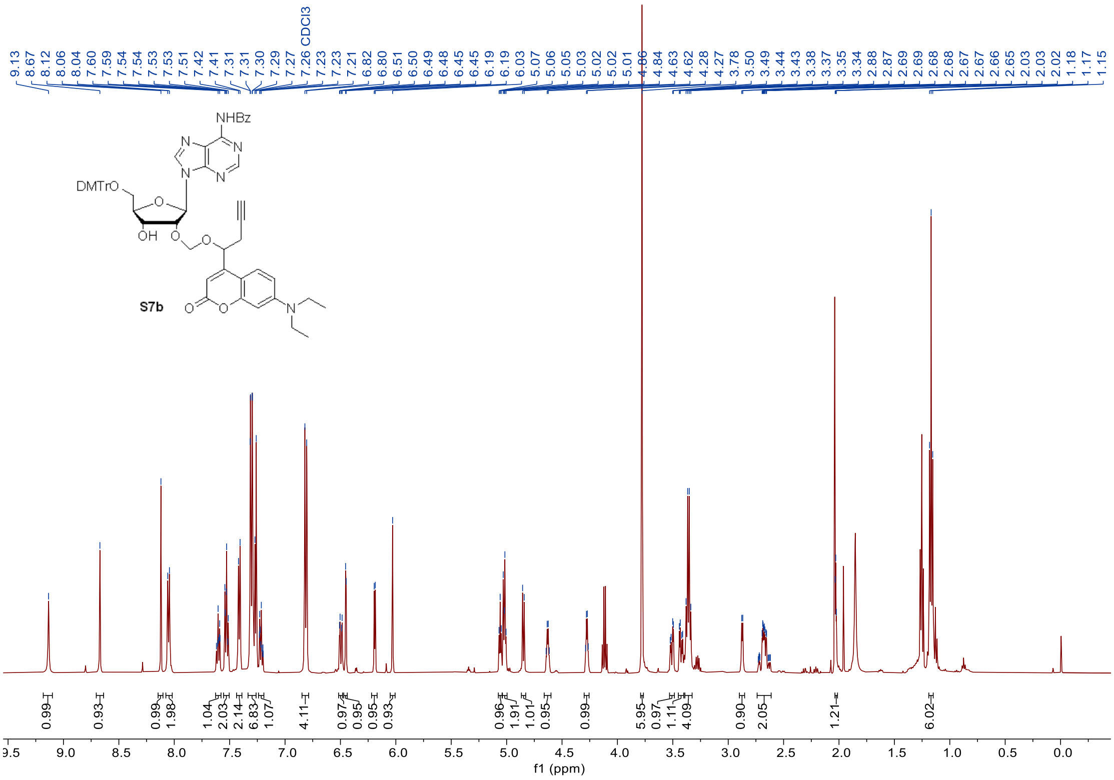

#### 2D $^1H$–$^1H$ COSY spectrum of **S7 (S7b)**

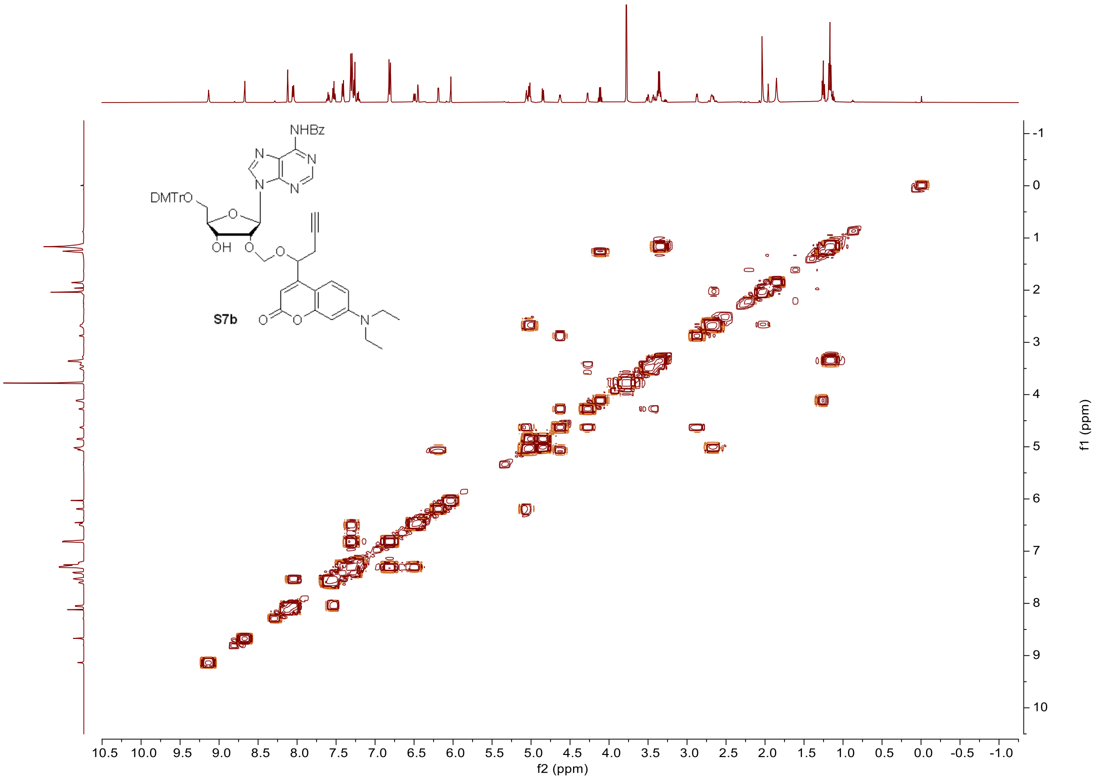


#### $^{13}C$ NMR (126 MHz, $CDCl_3$) spectrum of **S7 (S7b)**

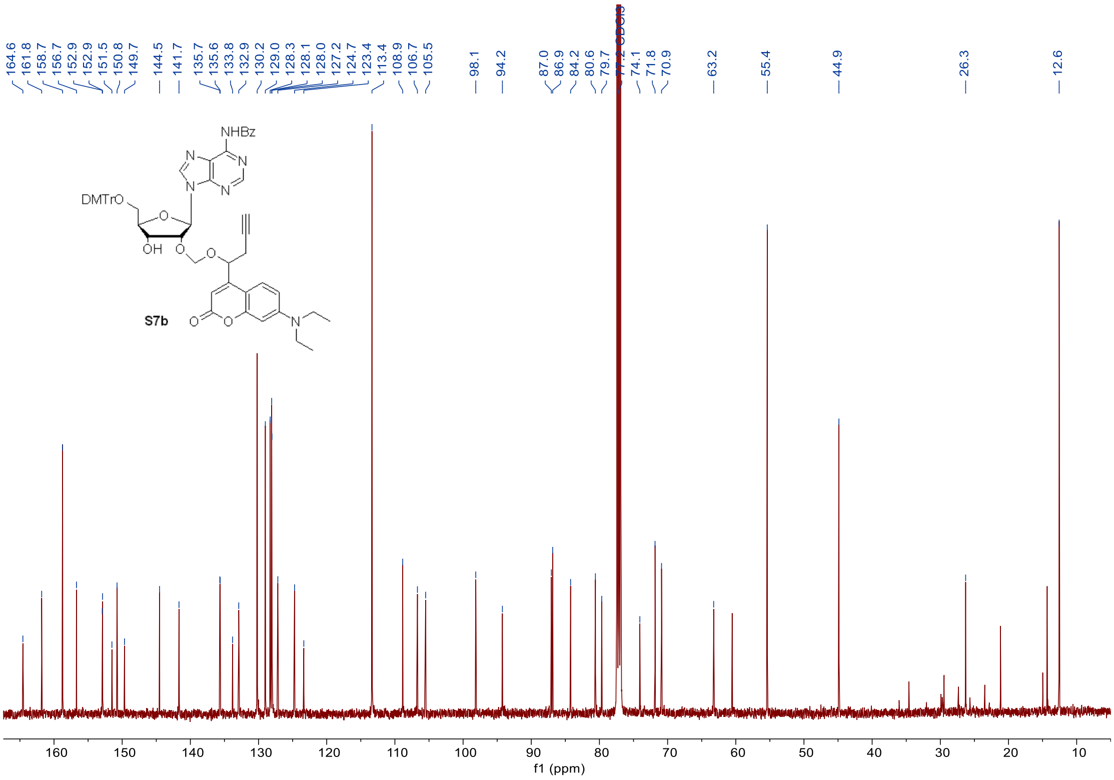

#### HRMS spectrum of **S7 (S7b)**

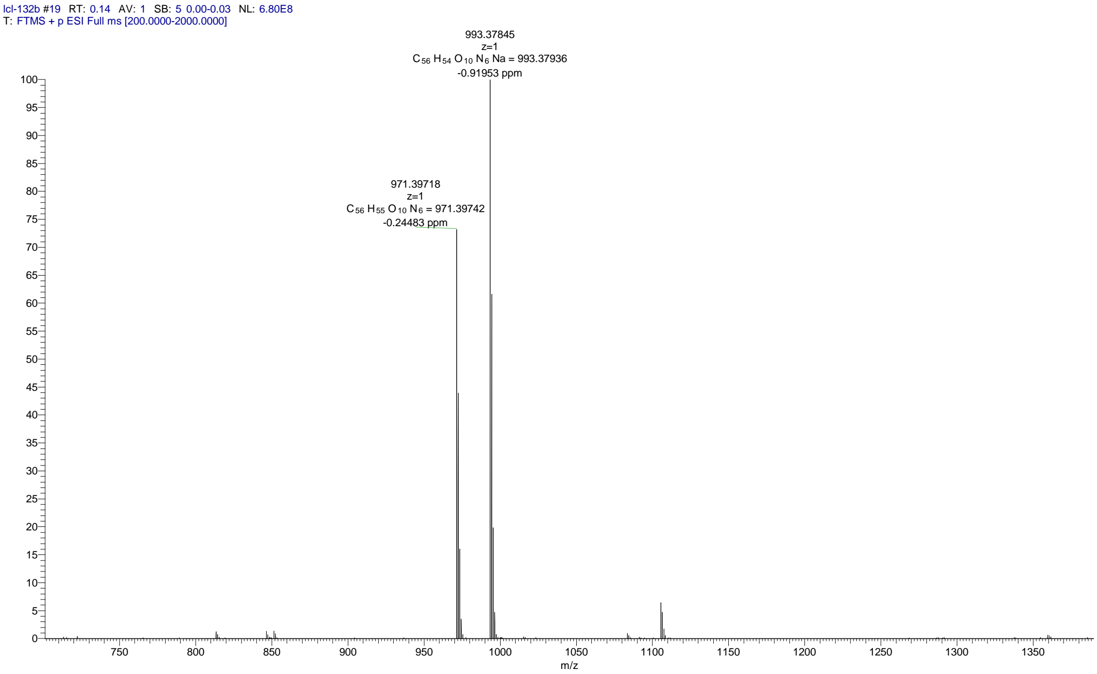


#### $^1H$ NMR (400 MHz, $CDCl_3$) spectrum of **S8**

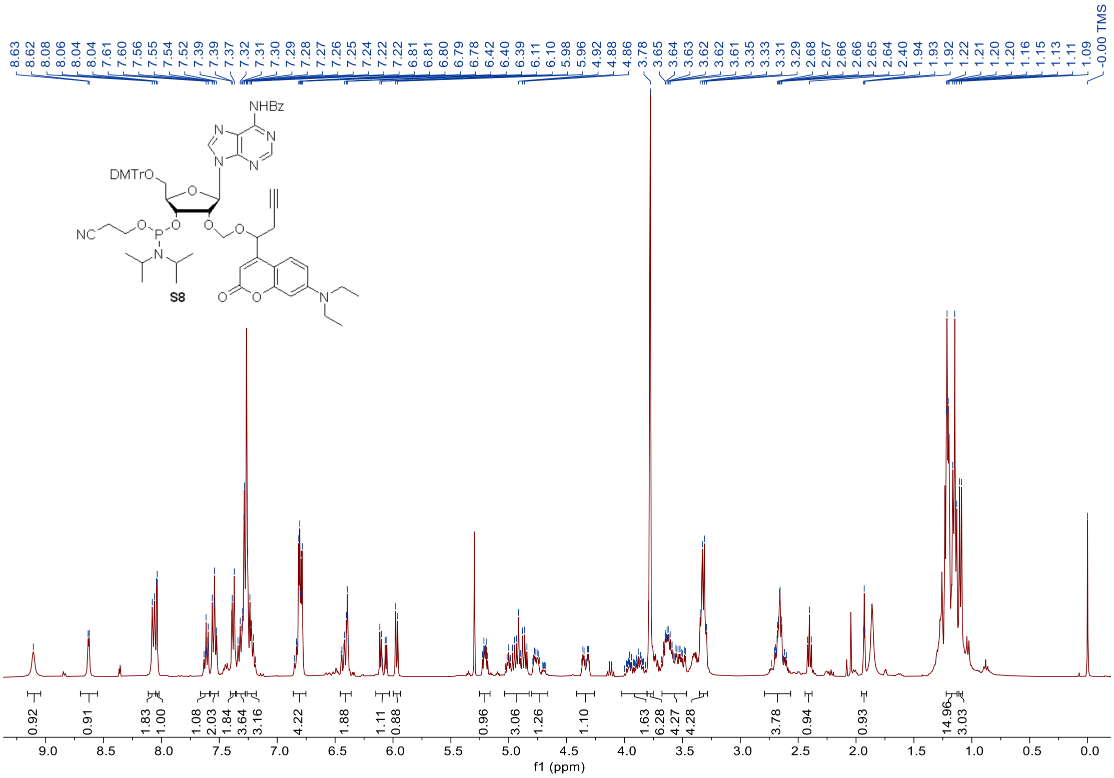

#### $^{13}C$ NMR (126 MHz, $CDCl_3$) spectrum of **S8**

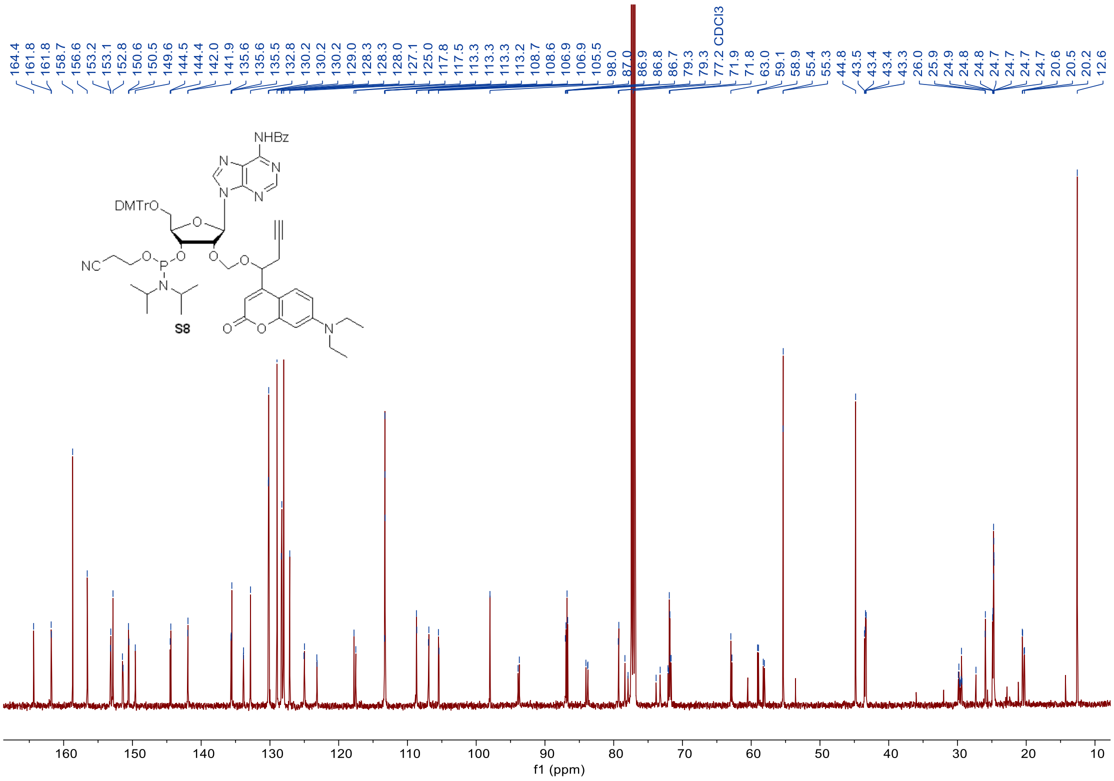


#### $^{31}P$ NMR (162 MHz, $CDCl_3$) spectrum of **S8**

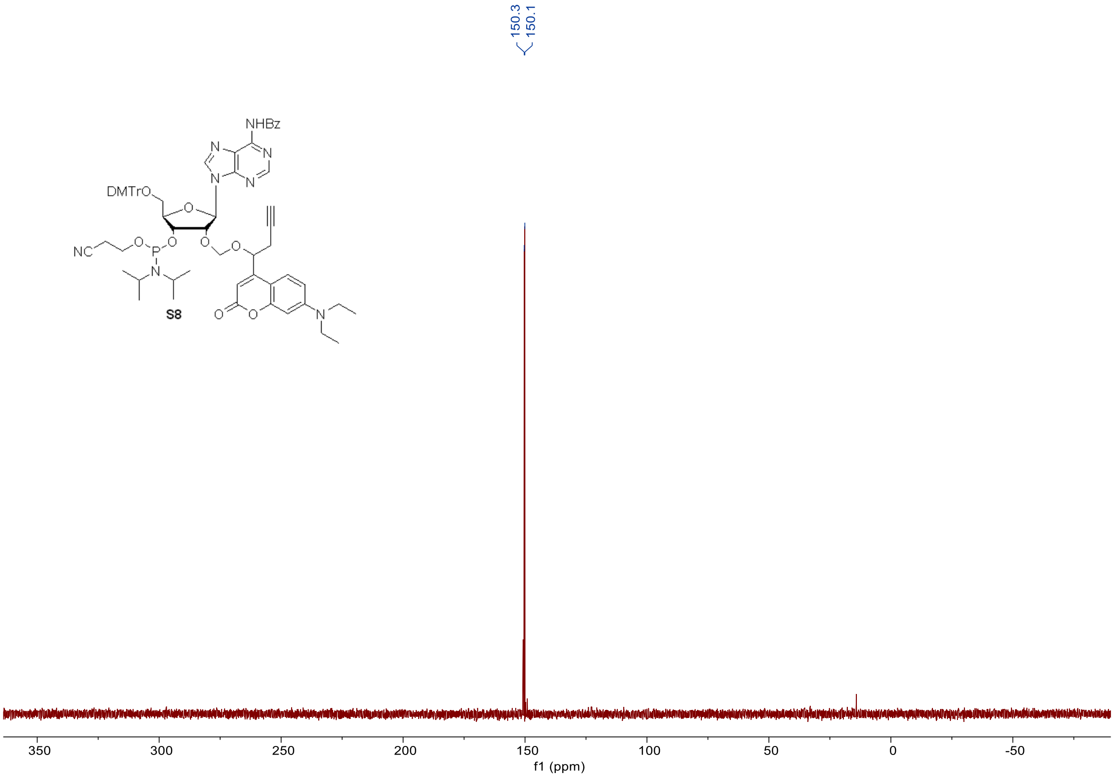

#### HRMS spectrum of **S8**

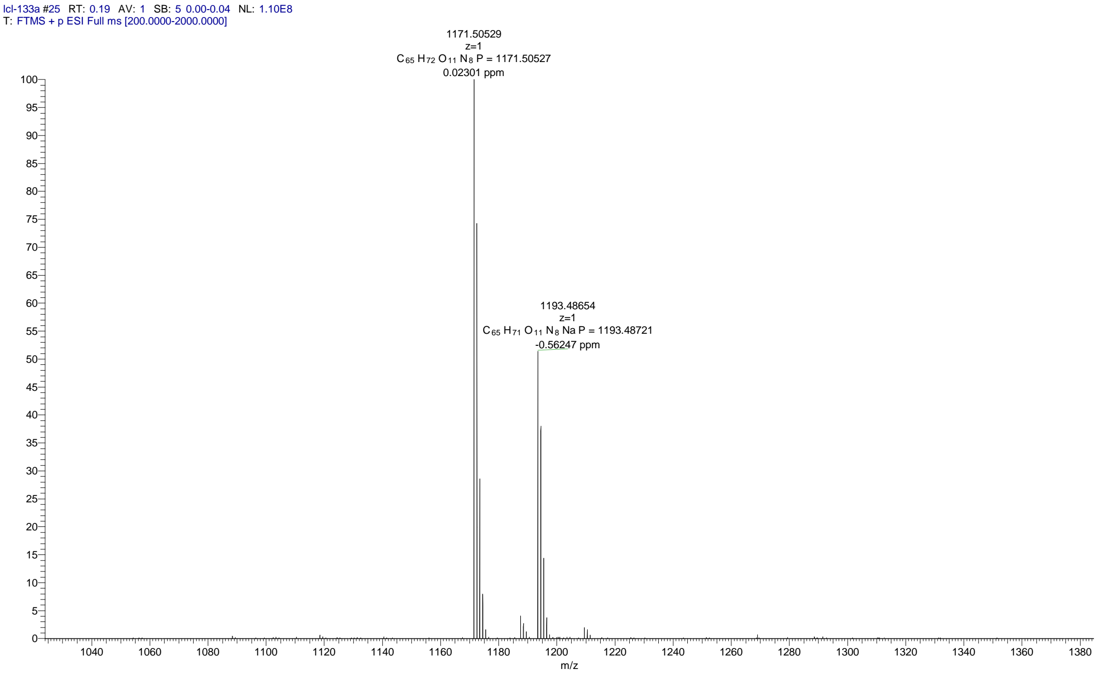



#### $^1H$ NMR (500 MHz, $CDCl_3$) spectrum of **S10**

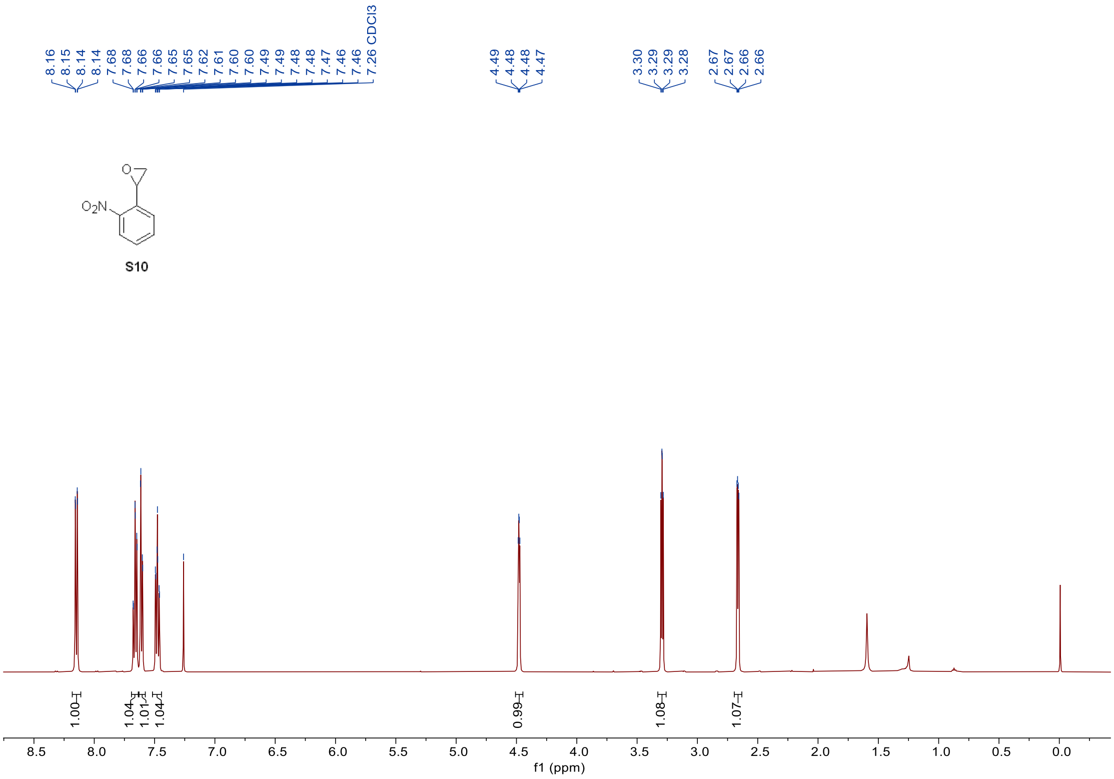

#### $^{13}C$ NMR (126 MHz, $CDCl_3$) spectrum of **S10**

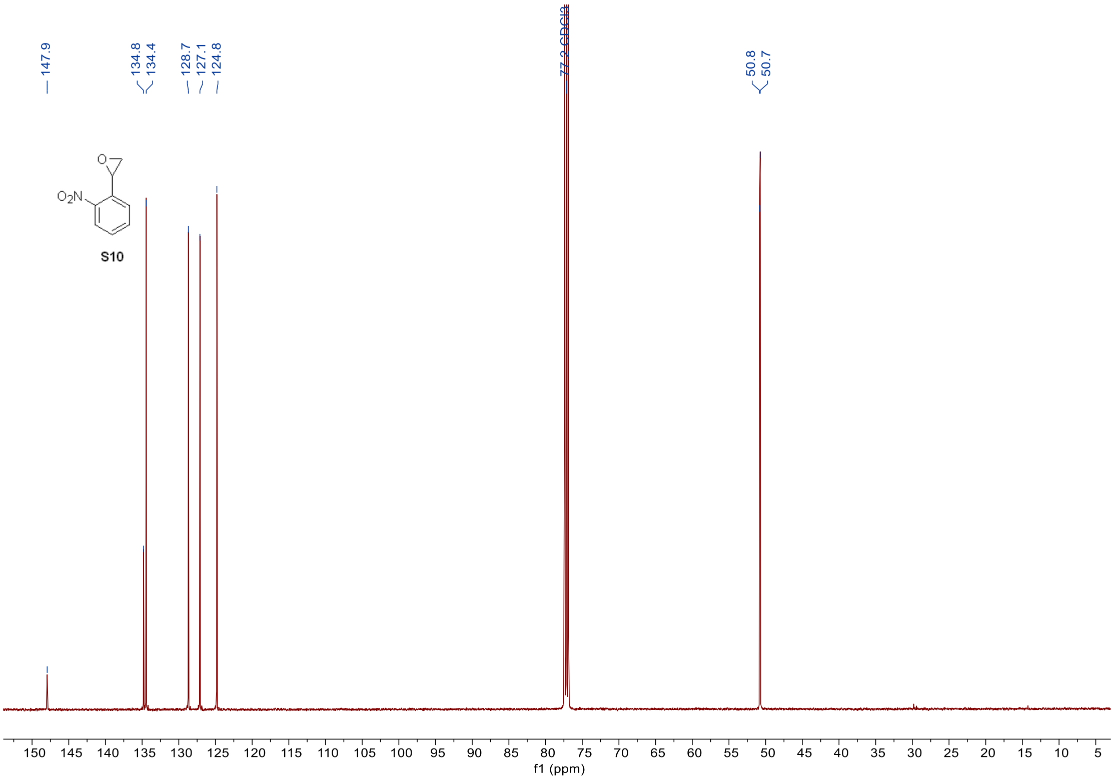


#### $^{1}H$ NMR (400 MHz, DMSO-$d_6$) spectrum of **S11**

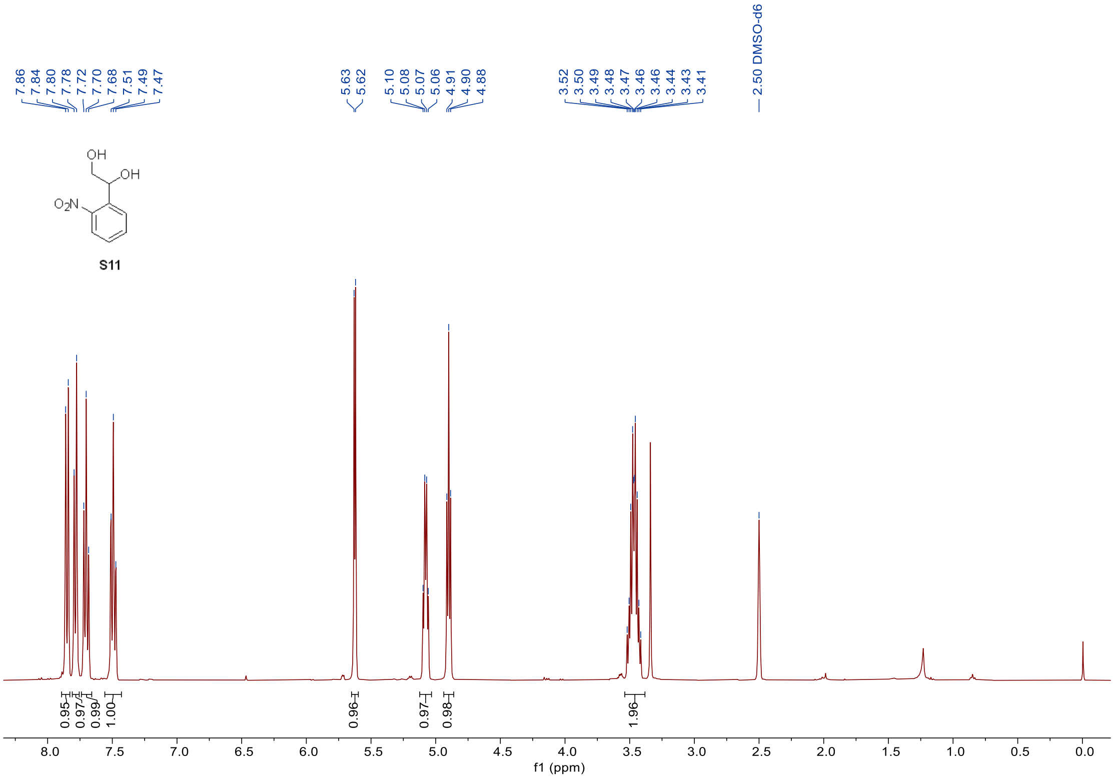

#### $^{13}C$ NMR (101 MHz, DMSO-$d_6$) spectrum of **S11**

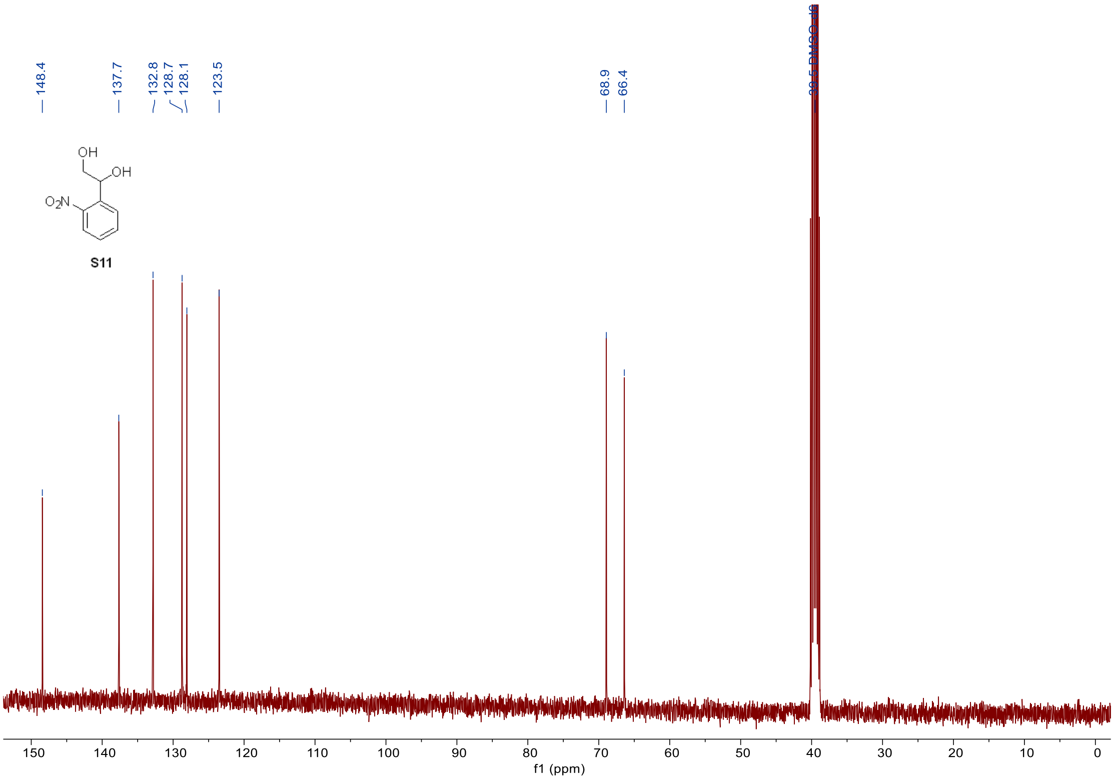



#### $^{1}H$ NMR (400 MHz, $CDCl_3$) spectrum of **S12**

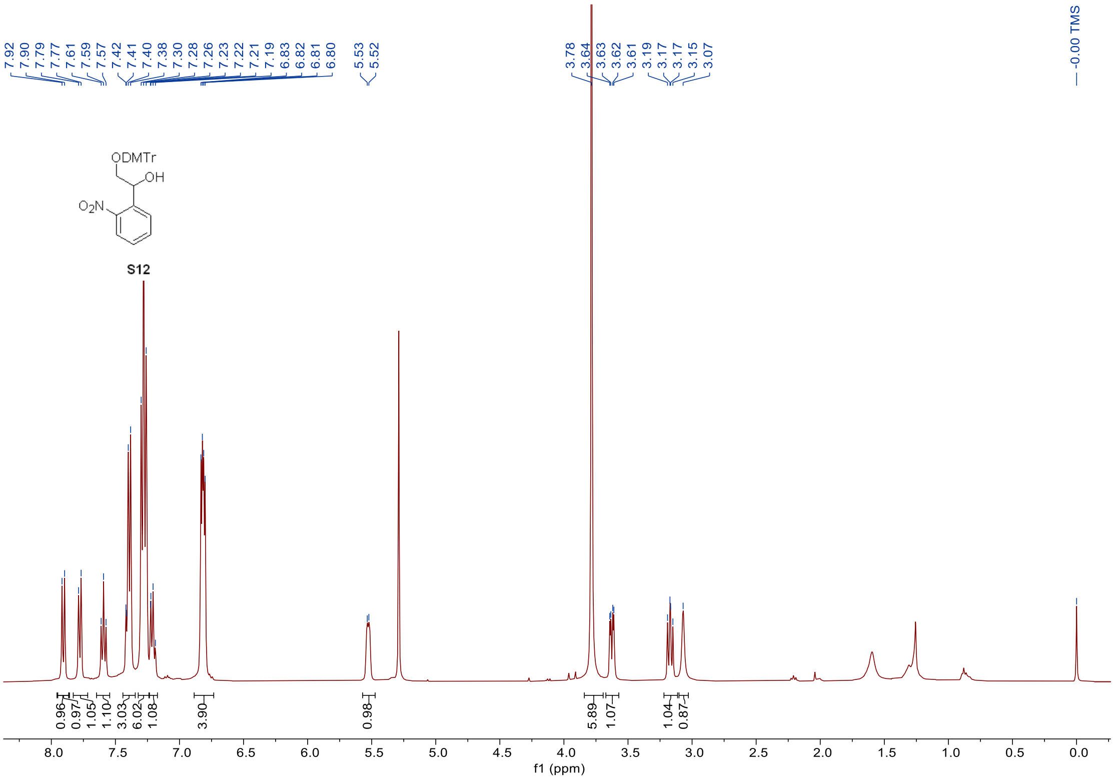

#### $^{13}C$ NMR (101 MHz, $CDCl_3$) spectrum of **S12**

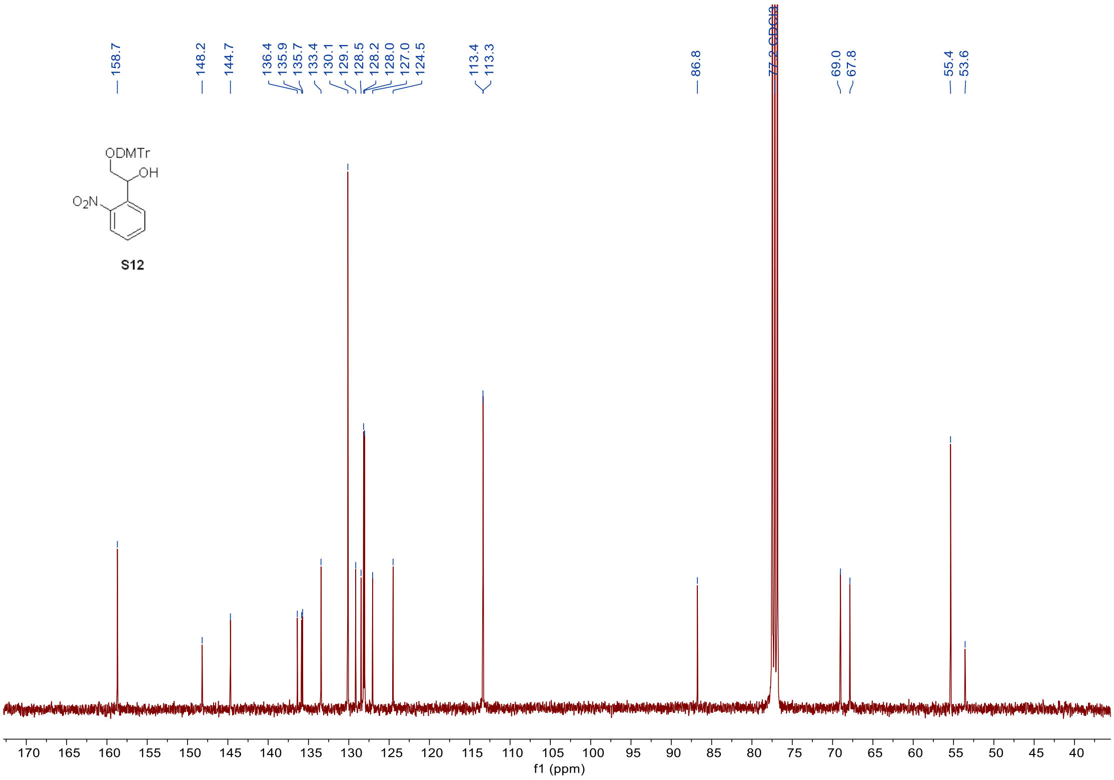


#### HRMS spectrum of **S12**

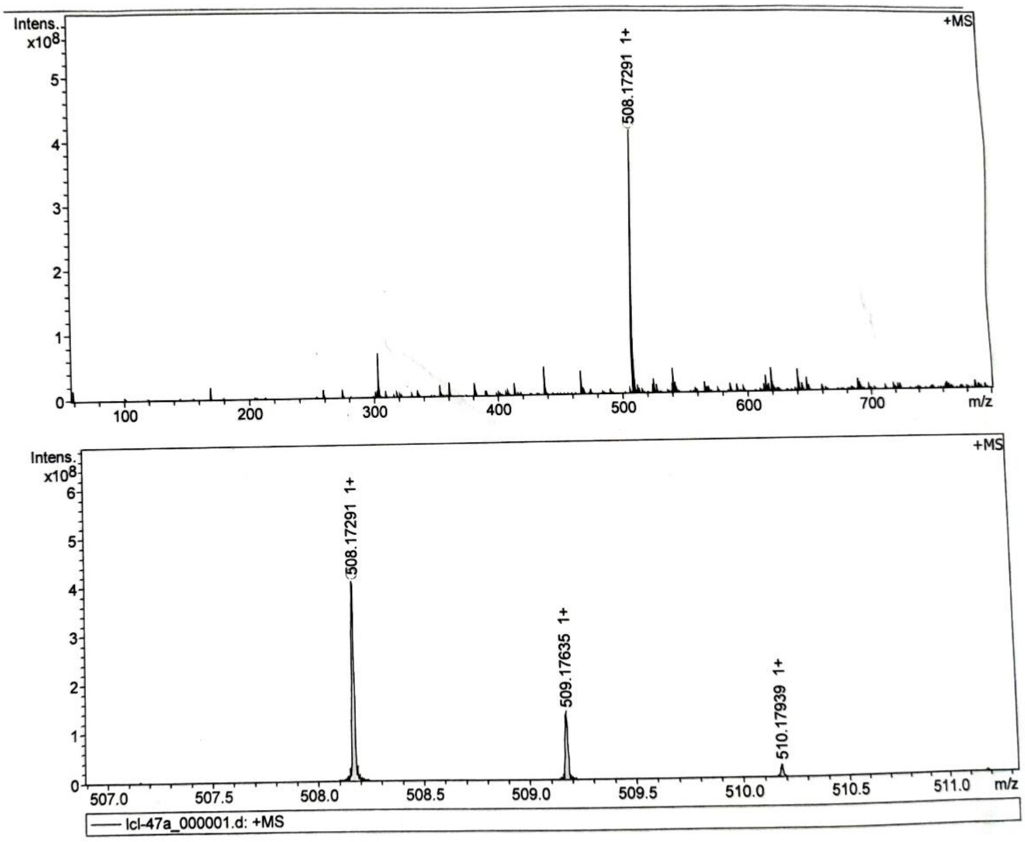


| Meas. m/z | # | Ion Formula | Score | m/z | err [ppm] | Mean err [ppm] | mSigma | rdb | $e^-$ Conf | N-Rule |
|---|---|---|---|---|---|---|---|---|---|---|
| 508.172912 | 1 | C29H27NNaO6 | 100.00 | 508.173058 | 0.3 | 0.2 | 4.3 | 16.5 | even | ok |

#### $^{1}H$ NMR (500 MHz, $CDCl_3$) spectrum of **S13**

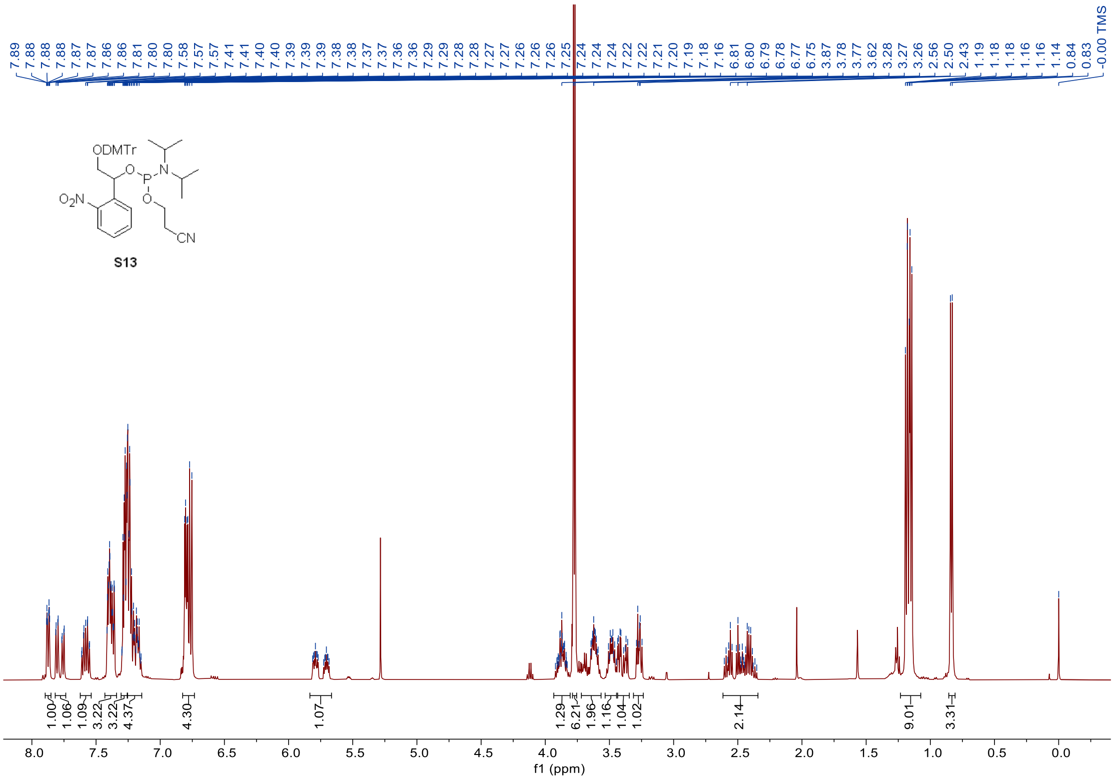


#### $^{13}C$ NMR (126 MHz, $CDCl_3$) spectrum of **S13**

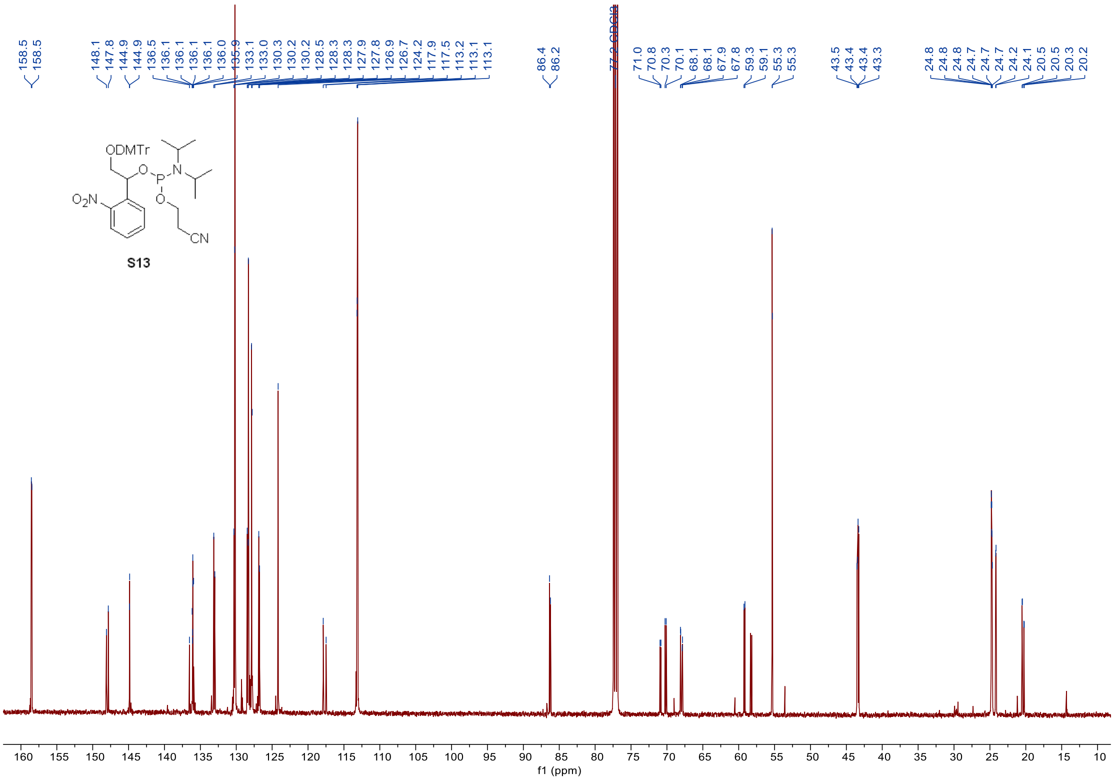

#### $^{31}P$ NMR (162 MHz, $CDCl_3$) spectrum of **S13**

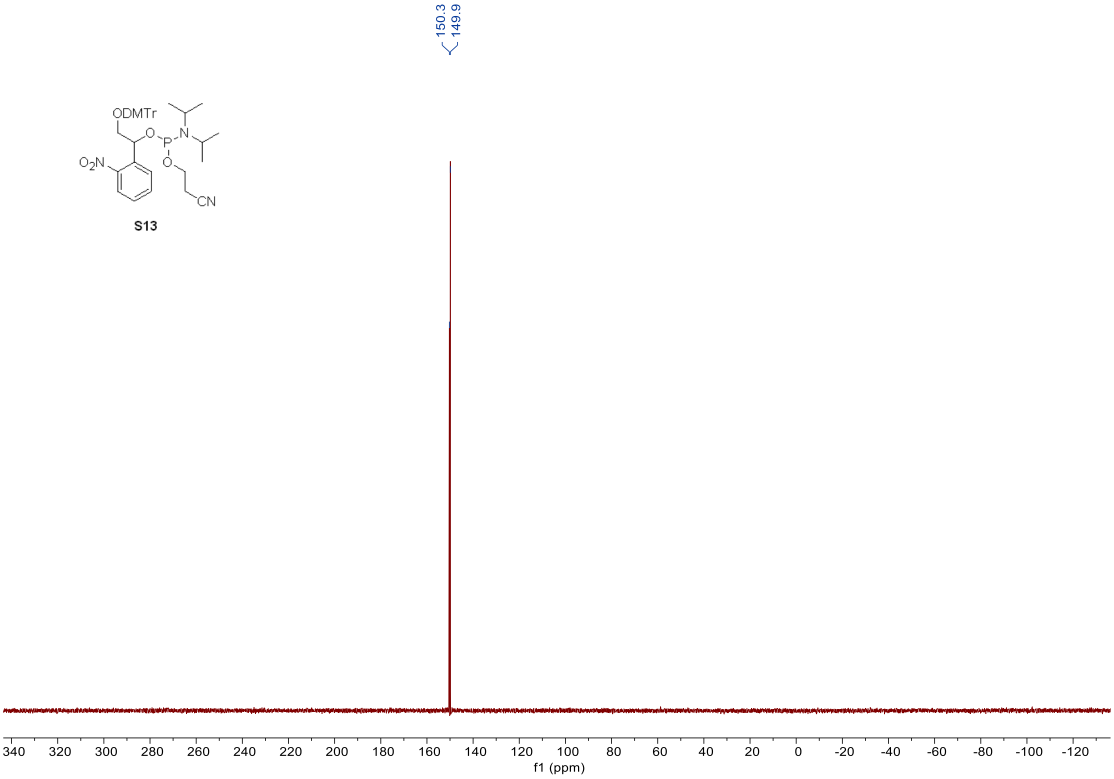


#### HRMS spectrum of **S13**

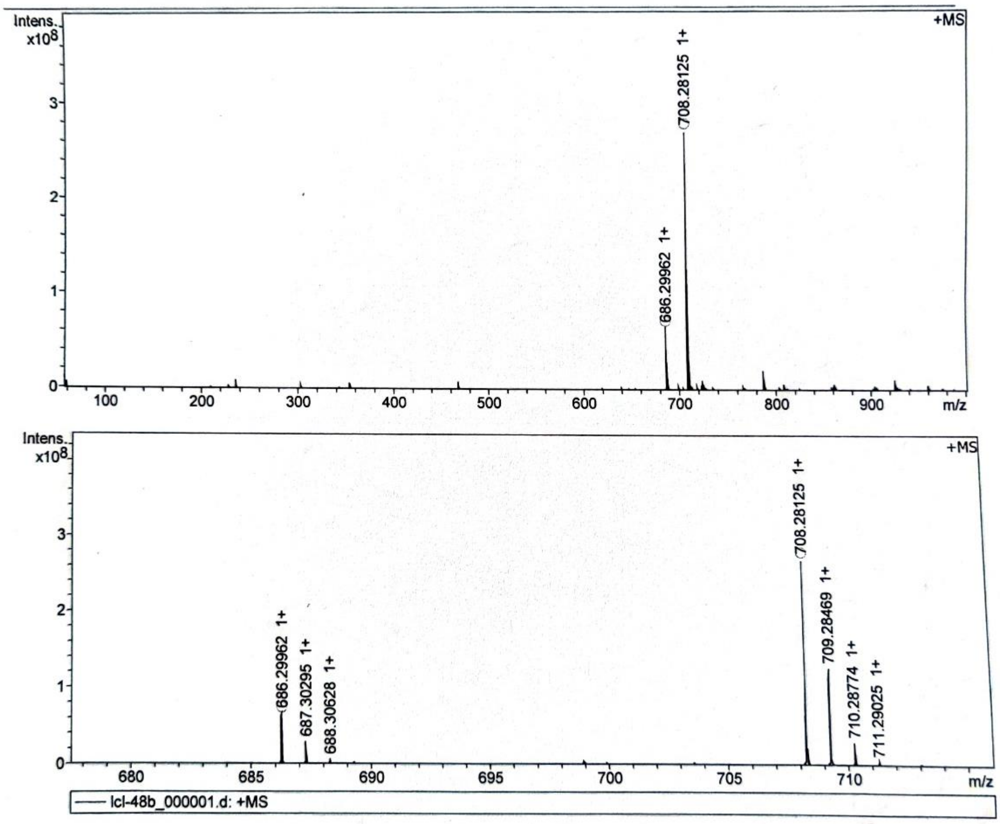


| Meas. m/z | # | Ion Formula | Score | m/z | err [ppm] | Mean err [ppm] | mSigma | rdb | $e^-$ Conf | N-Rule |
| --- | --- | --- | --- | --- | --- | --- | --- | --- | --- | --- |
| 686.299622 | 1 | C38H45N3O7P | 100.00 | 686.298964 | 1.0 | -1.1 | 7.7 | 18.5 | even | ok |
| 708.281248 | 1 | C38H44N3NaO7P | 100.00 | 708.280908 | 0.5 | -0.6 | 19.1 | 18.5 | even | ok |

#### $^{1}H$ NMR (400 MHz, $CDCl_3$) spectrum of **S15**

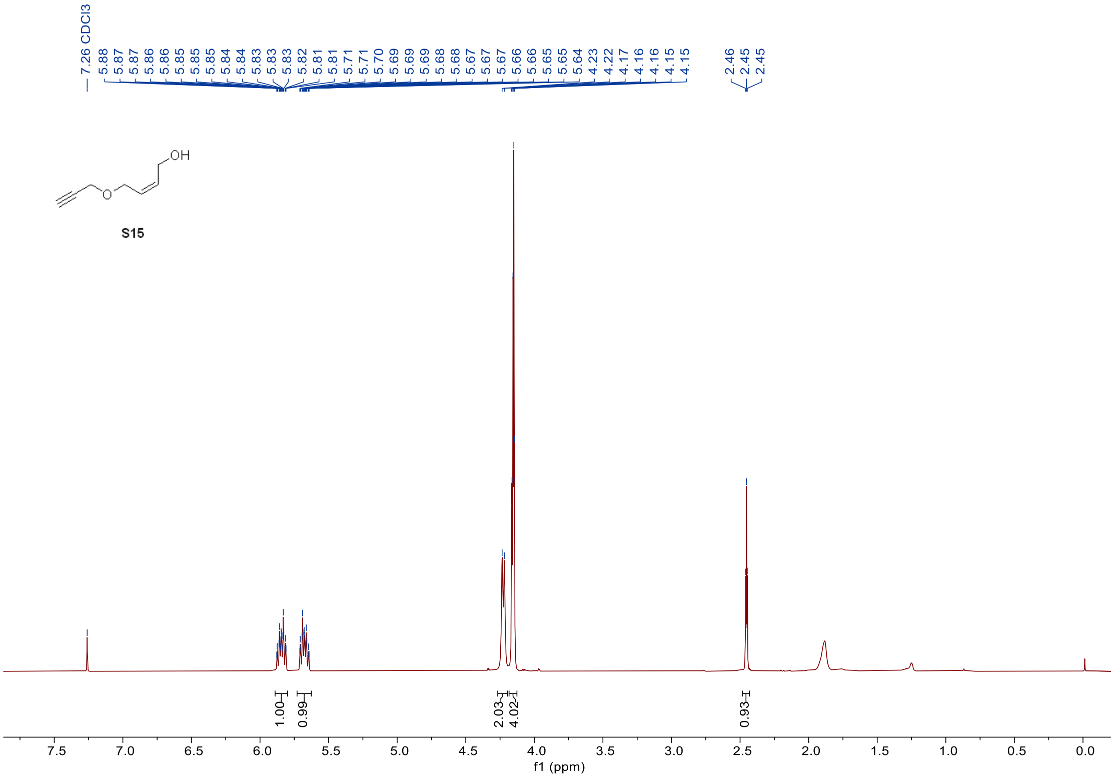


#### $^{13}C$ NMR (101 MHz, $CDCl_3$) spectrum of **S15**

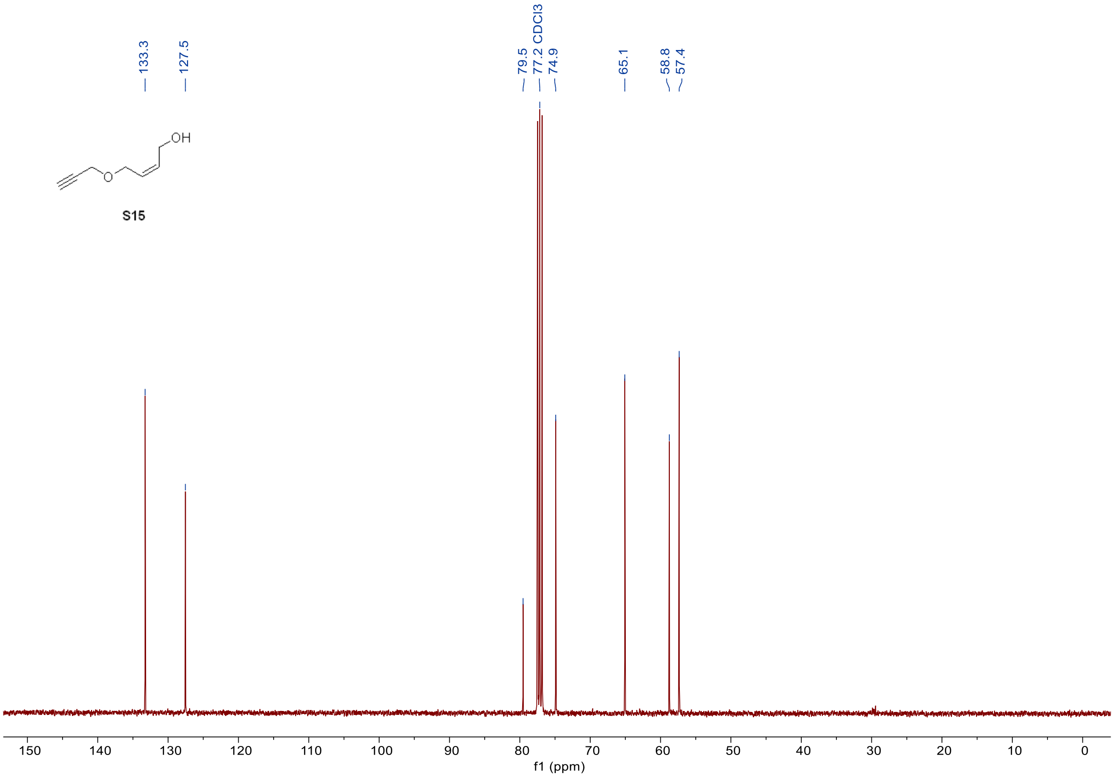

#### $^{1}H$ NMR (400 MHz, $CDCl_3$) spectrum of **S16**

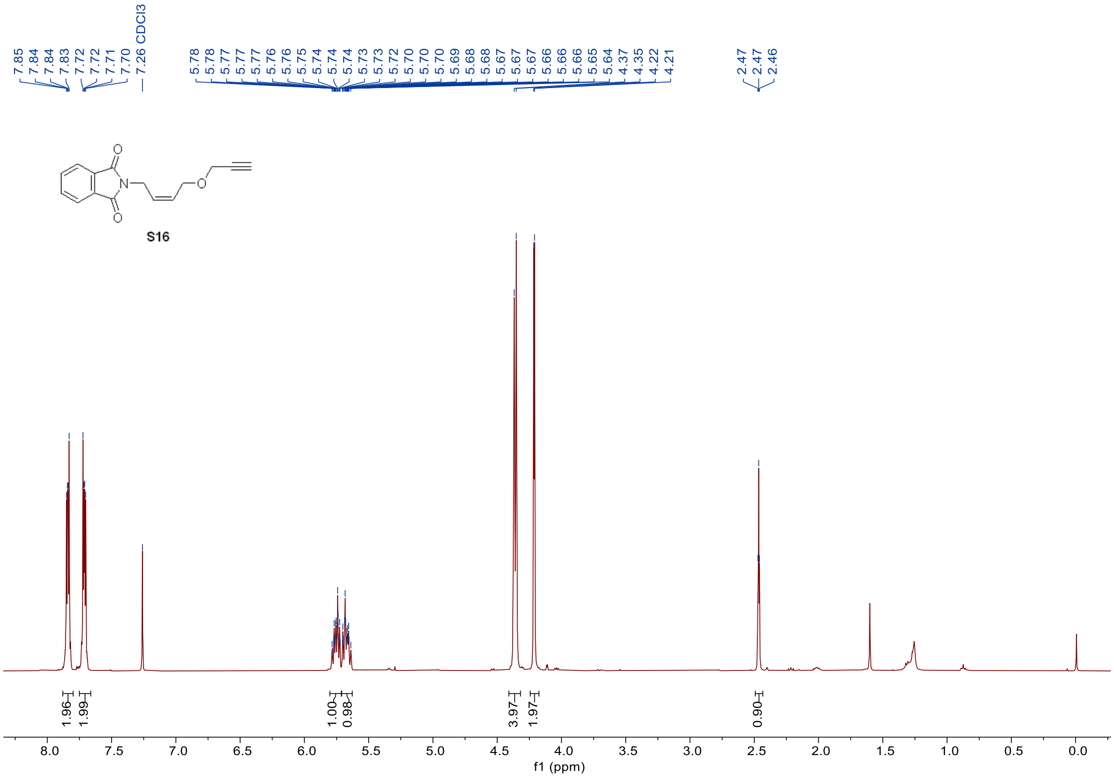


#### $^{13}C$ NMR (101 MHz, $CDCl_3$) spectrum of **S16**

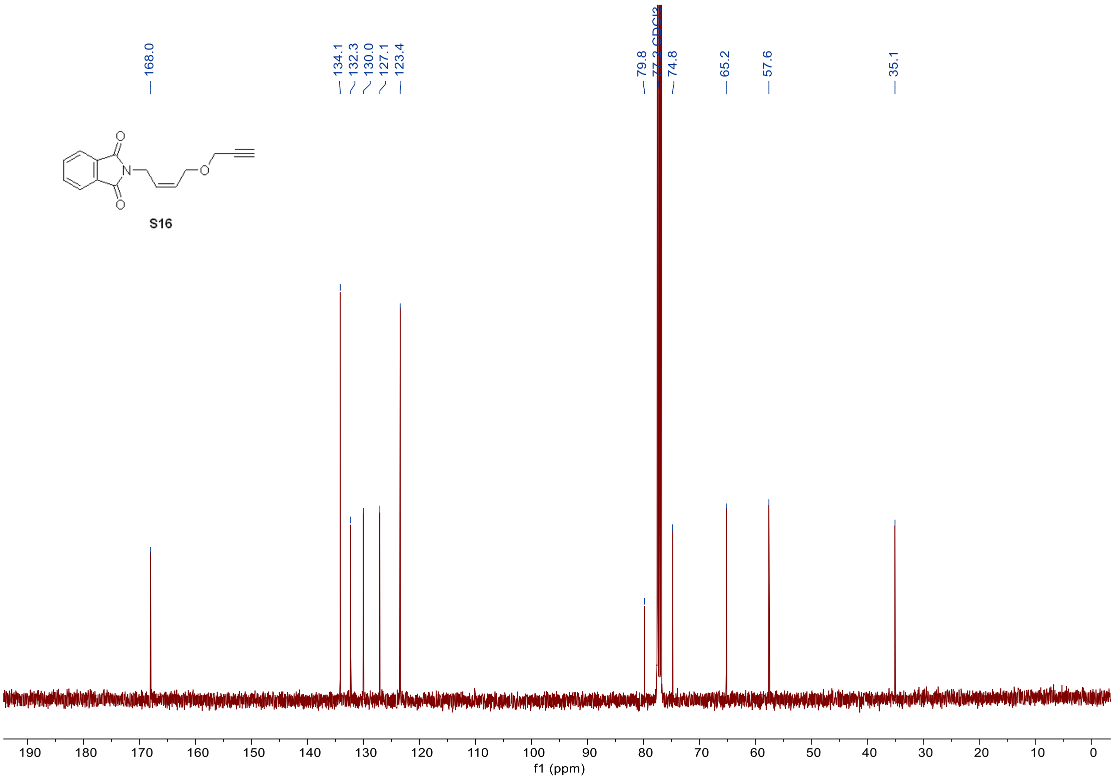

#### HRMS spectrum of **S16**

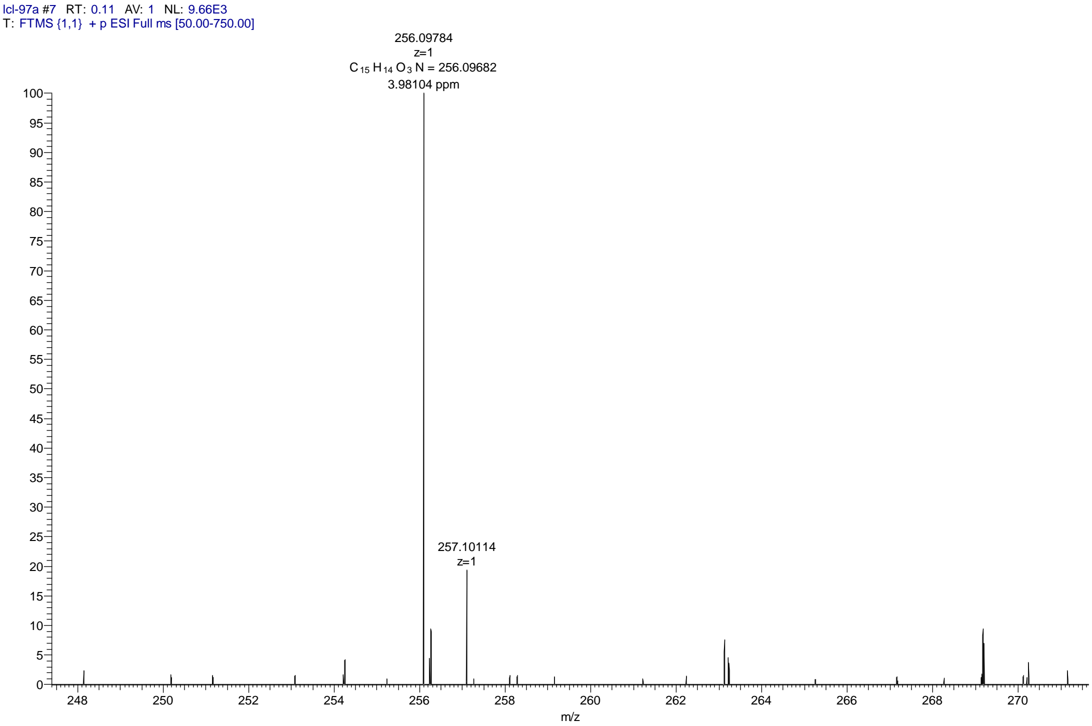


#### $^1H$ NMR (300 MHz, $CDCl_3$) spectrum of **S17**

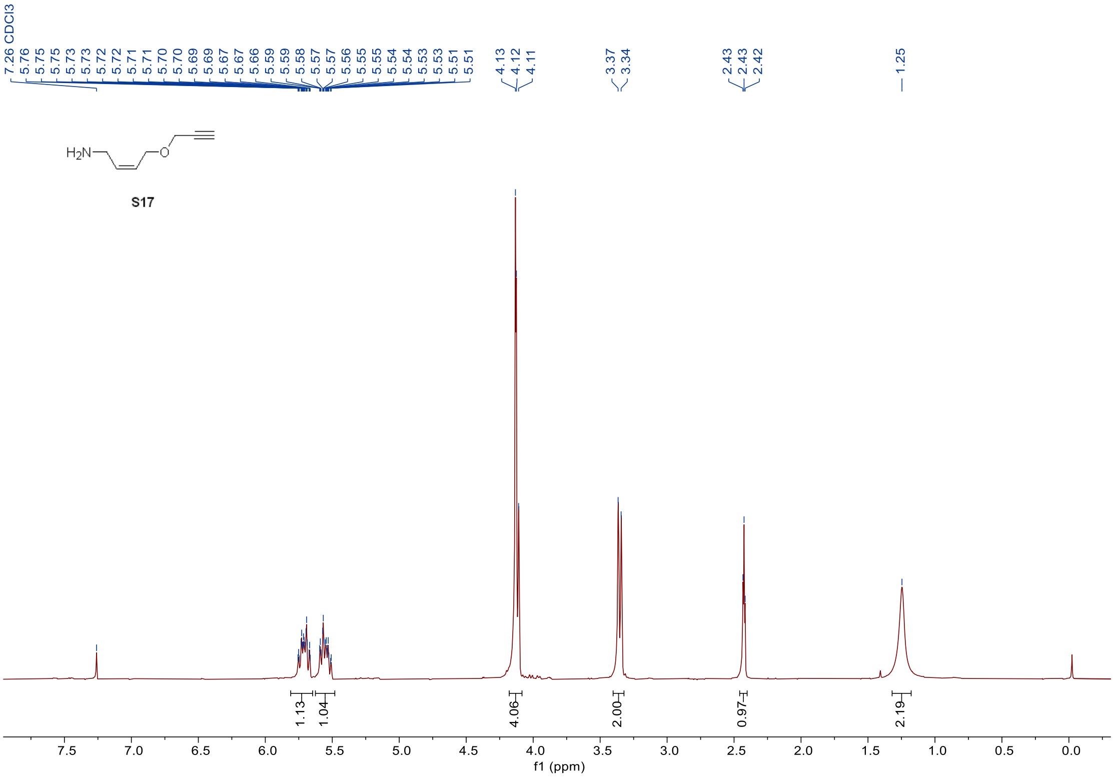

#### $^{13}C$ NMR (101 MHz, $CDCl_3$) spectrum of **S17**

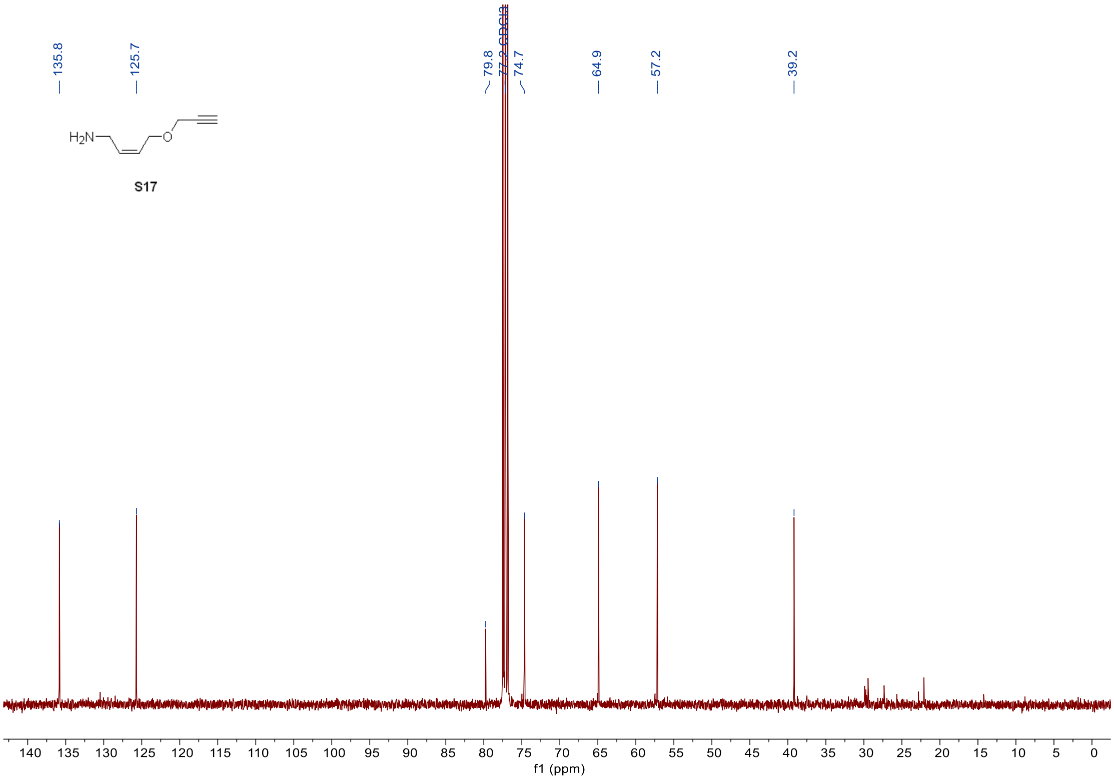



#### HRMS spectrum of **S17**

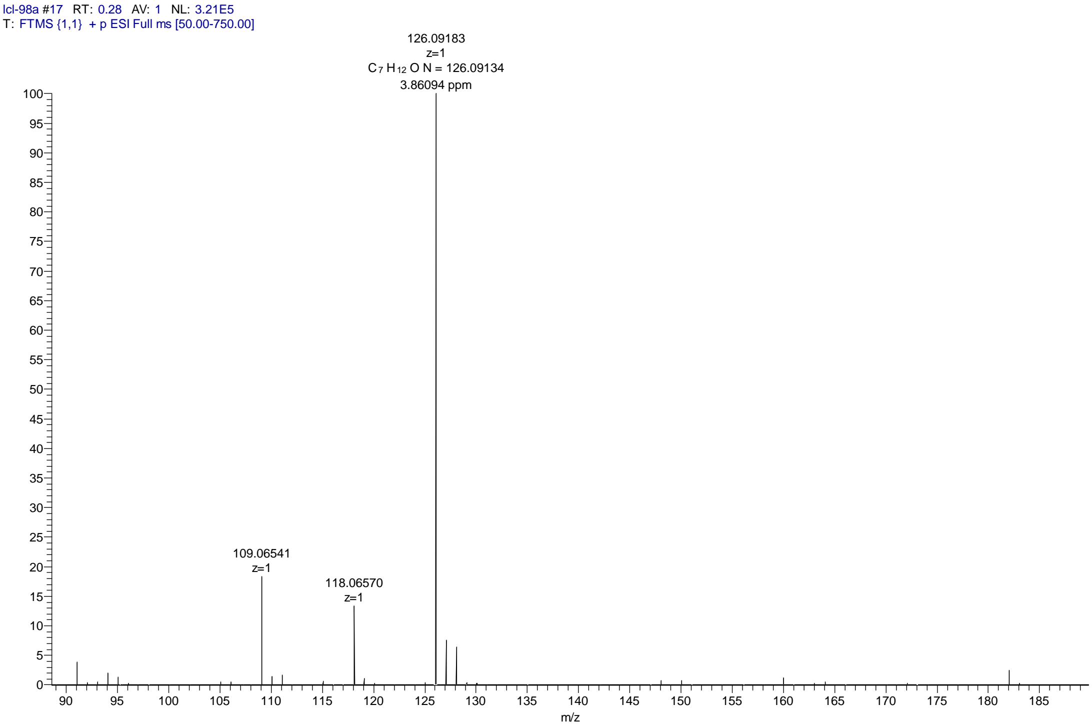

#### $^1H$ NMR (500 MHz, DMSO-$d_6$) spectrum of **S19**

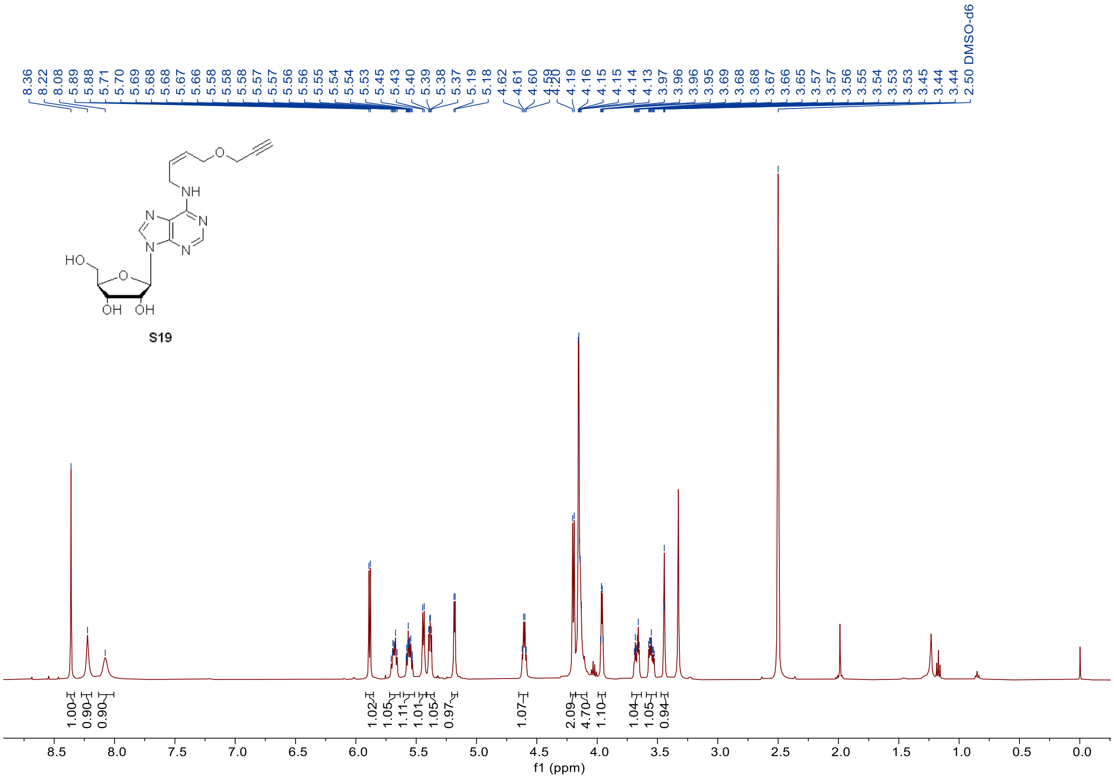


#### $^{13}C$ NMR (126 MHz, DMSO-$d_6$) spectrum of **S19**

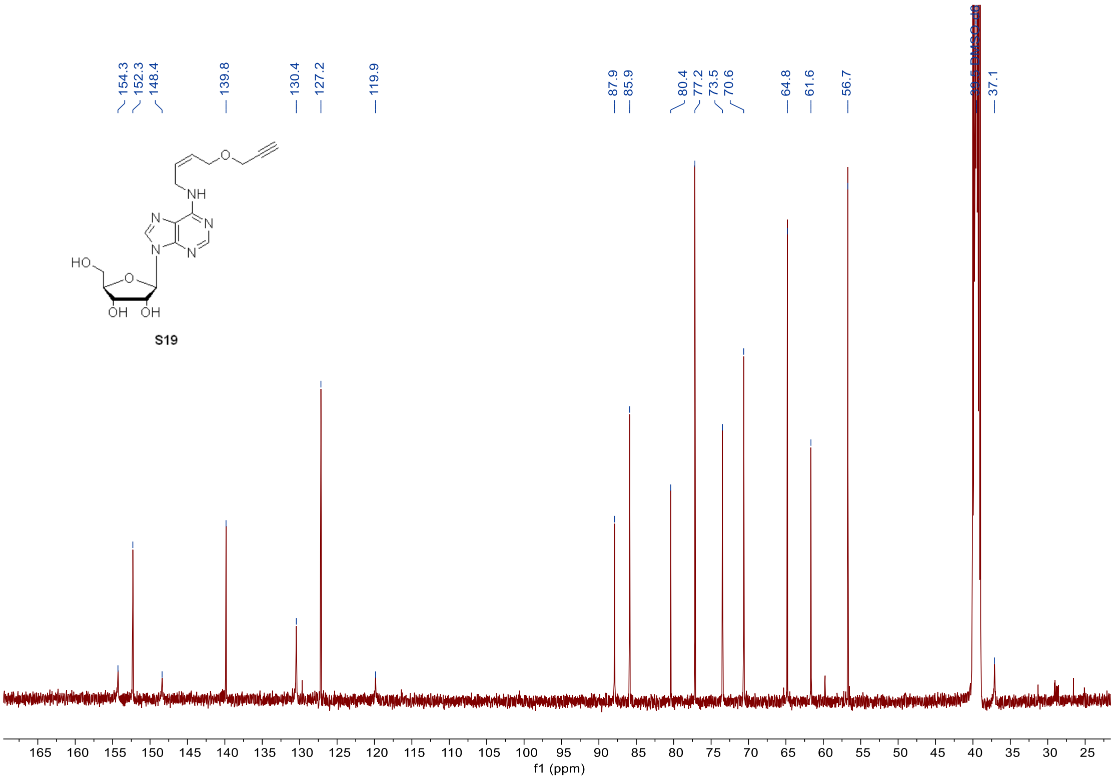

#### HRMS spectrum of **S19**

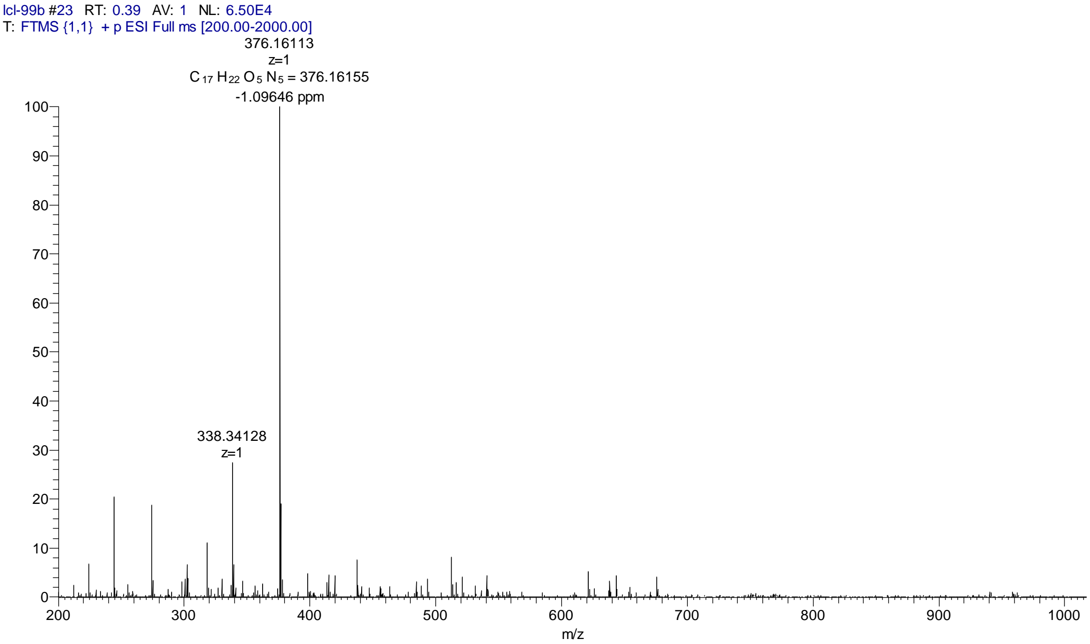


#### $^1H$ NMR (400 MHz, $CDCl_3$) spectrum of **S20**

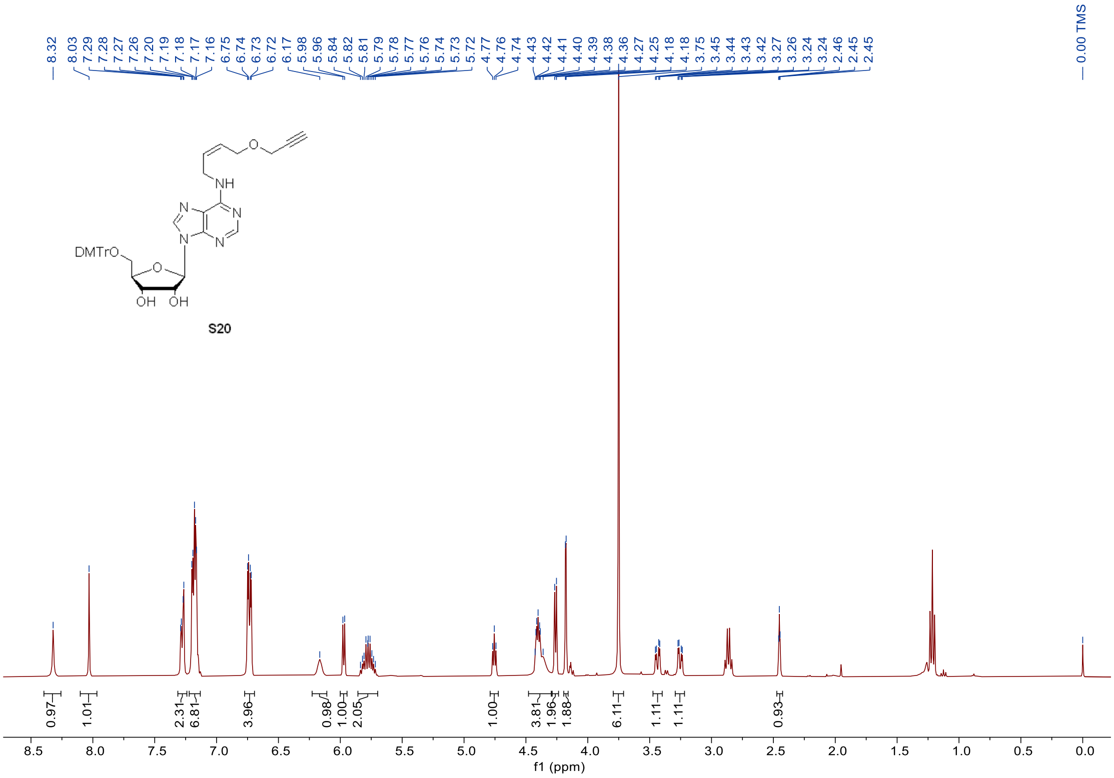

#### $^{13}C$ NMR (126 MHz, $CDCl_3$) spectrum of **S20**

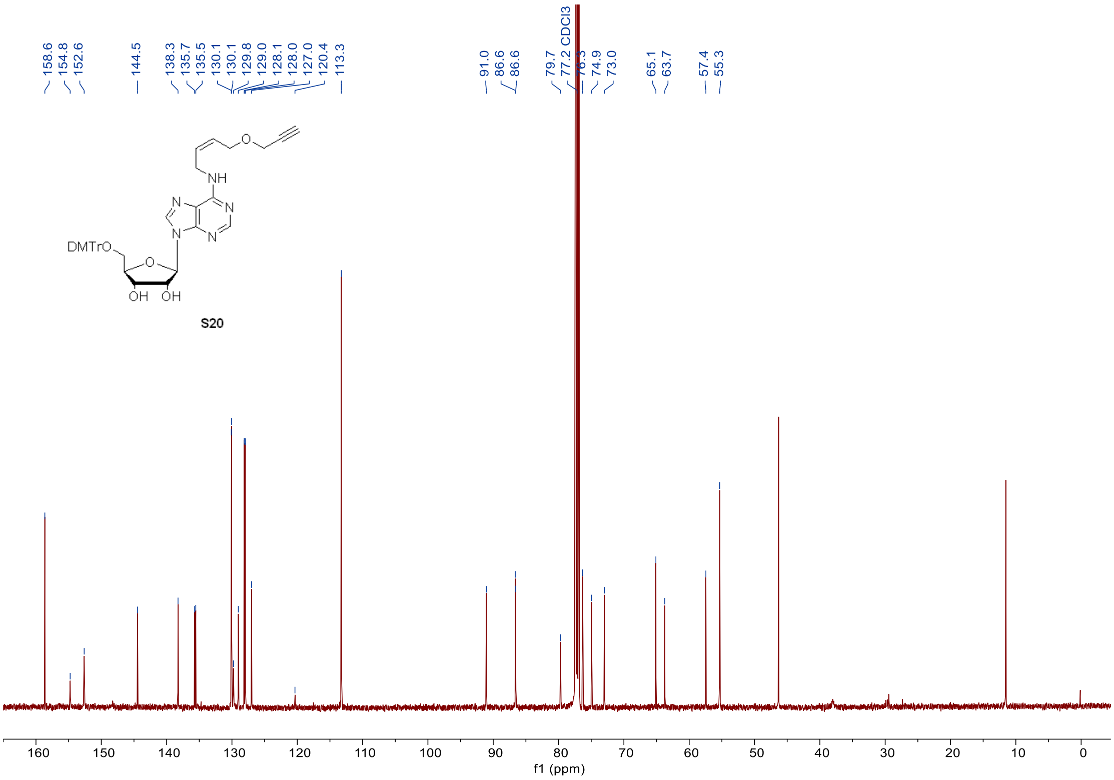


#### HRMS spectrum of **S20**

lcl-103a #7 RT: 0.11 AV: 1 NL: 4.77E5
T: FTMS {1,1} + p ESI Full ms [200.00-2000.00]

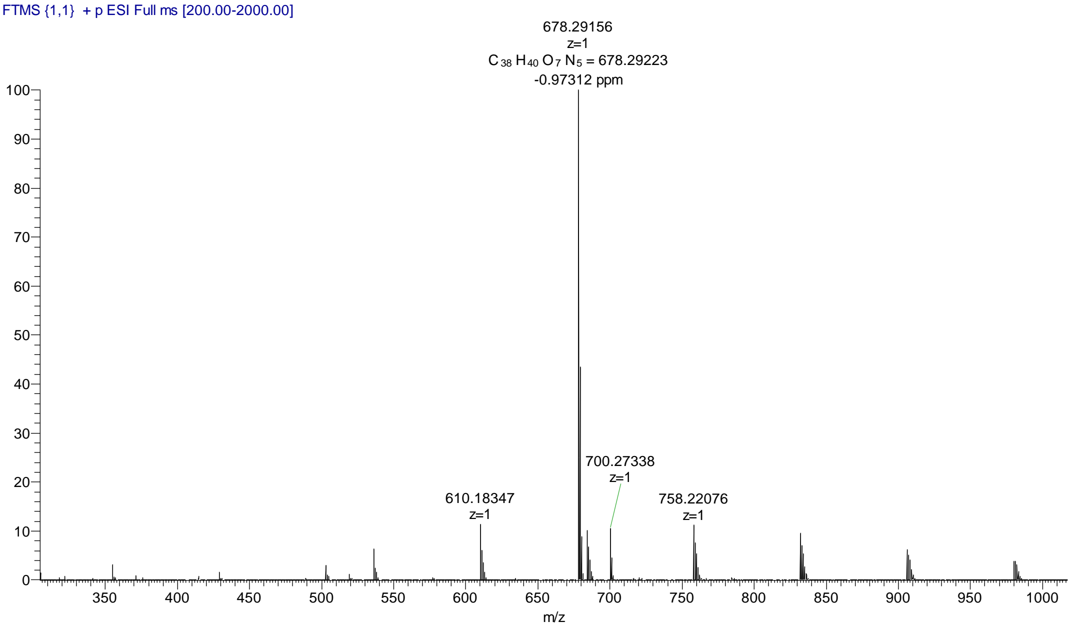

#### $^1H$ NMR (400 MHz, $CDCl_3$) spectrum of **S21**

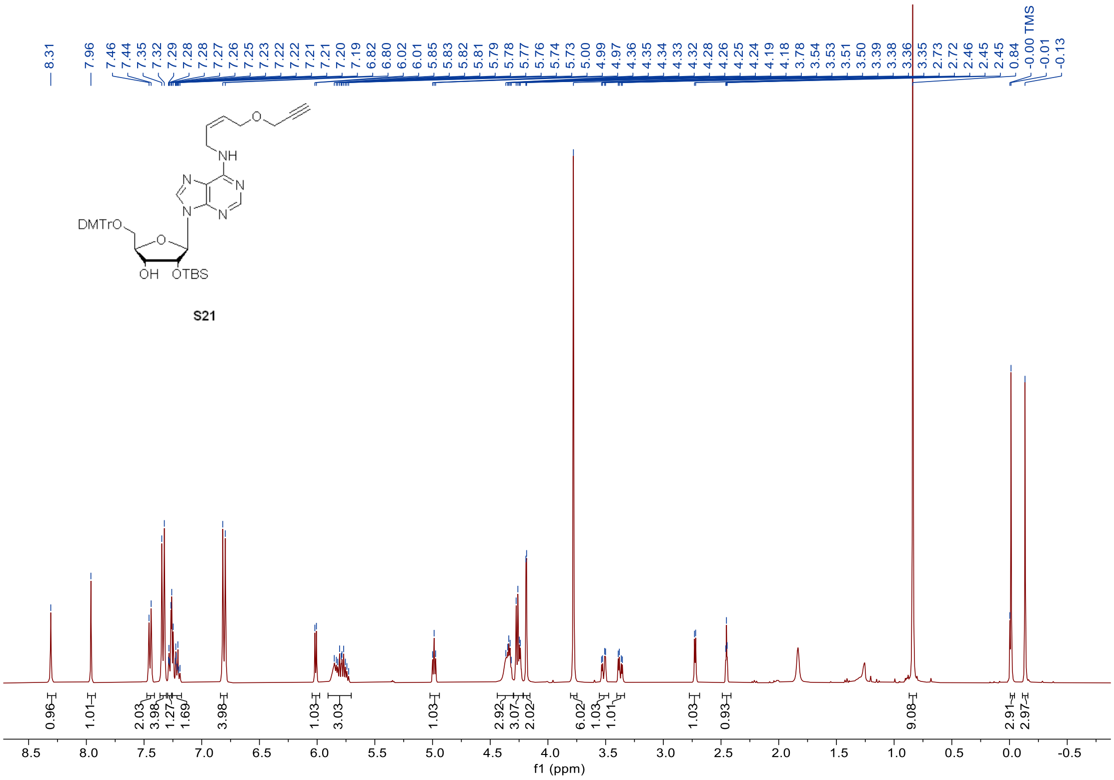


#### 2D $^1H$–$^1H$ COSY spectrum of **S21**

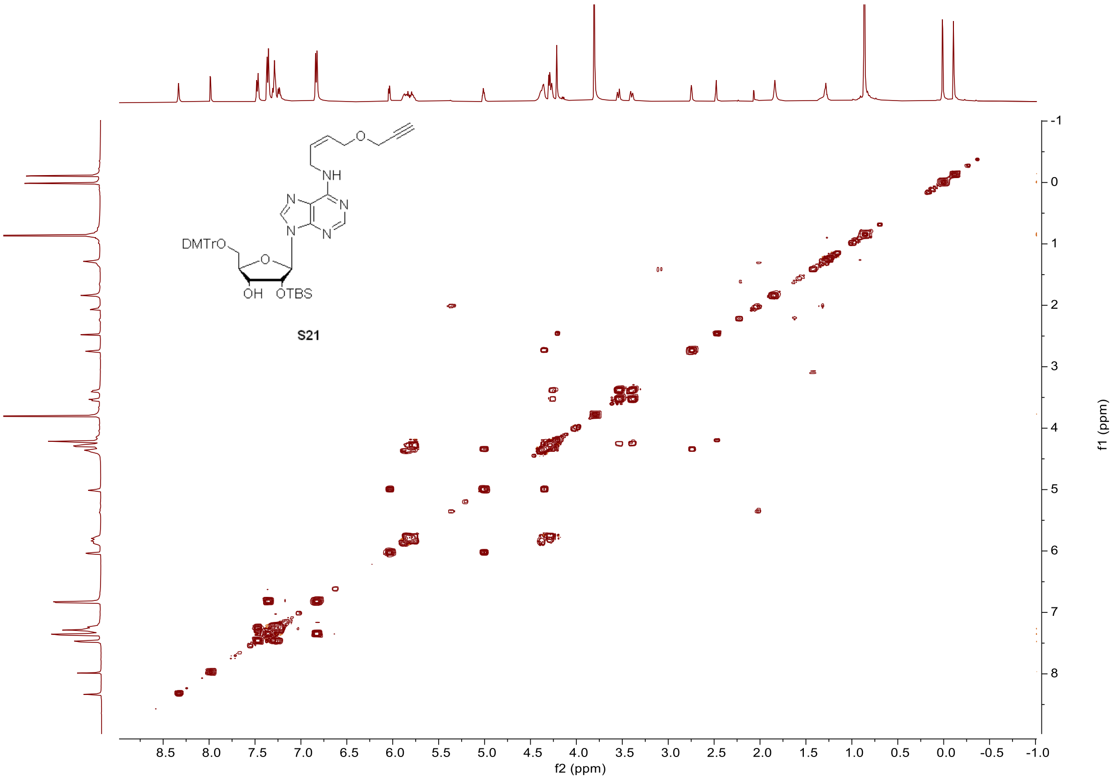

### $^{13}C$ NMR (126 MHz, $CDCl_3$) spectrum of **S21**

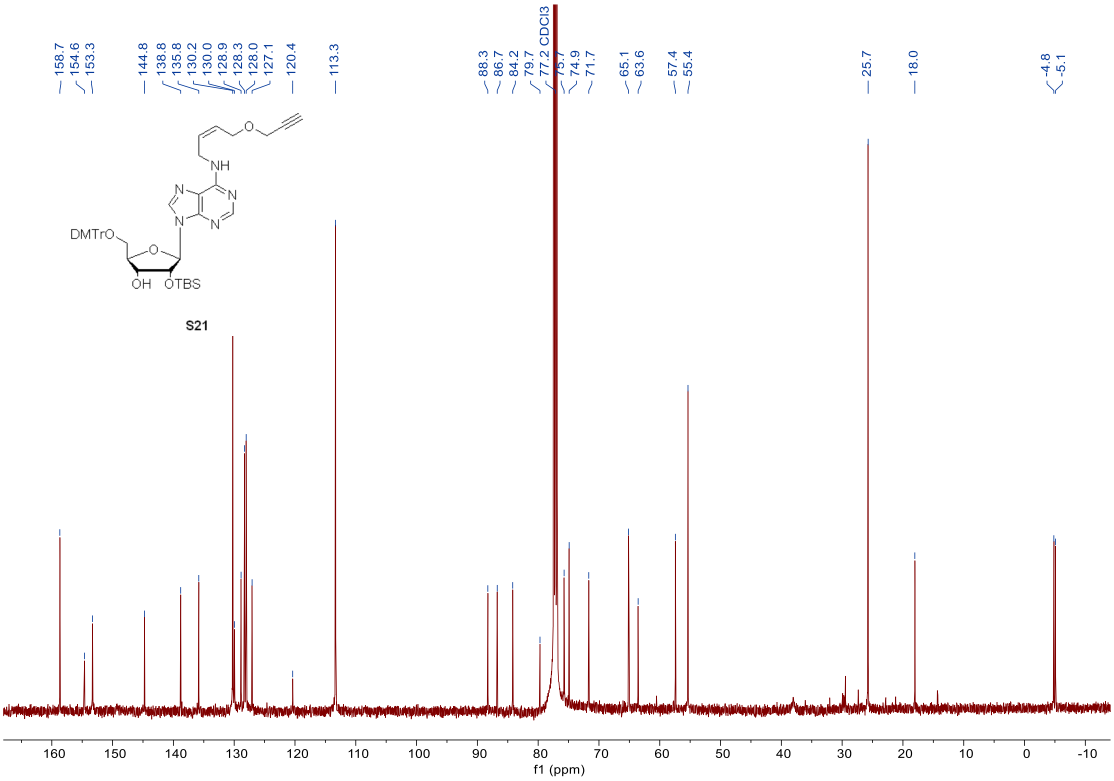


### HRMS spectrum of **S21**

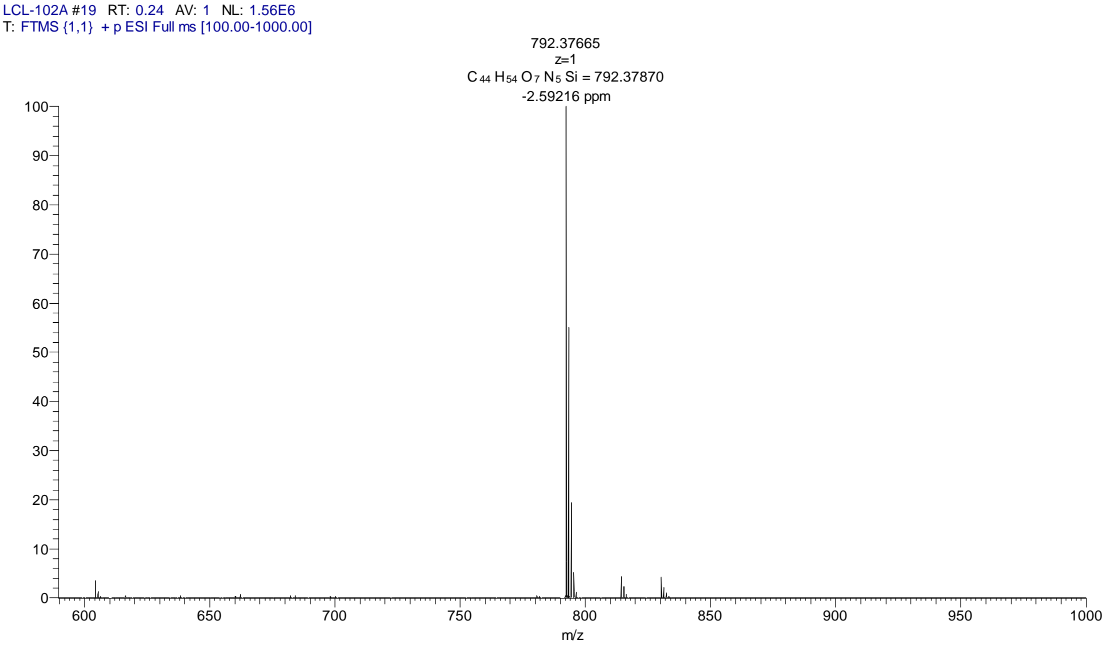

$^1H$ NMR (500 MHz, $CDCl_3$) spectrum of **S22**

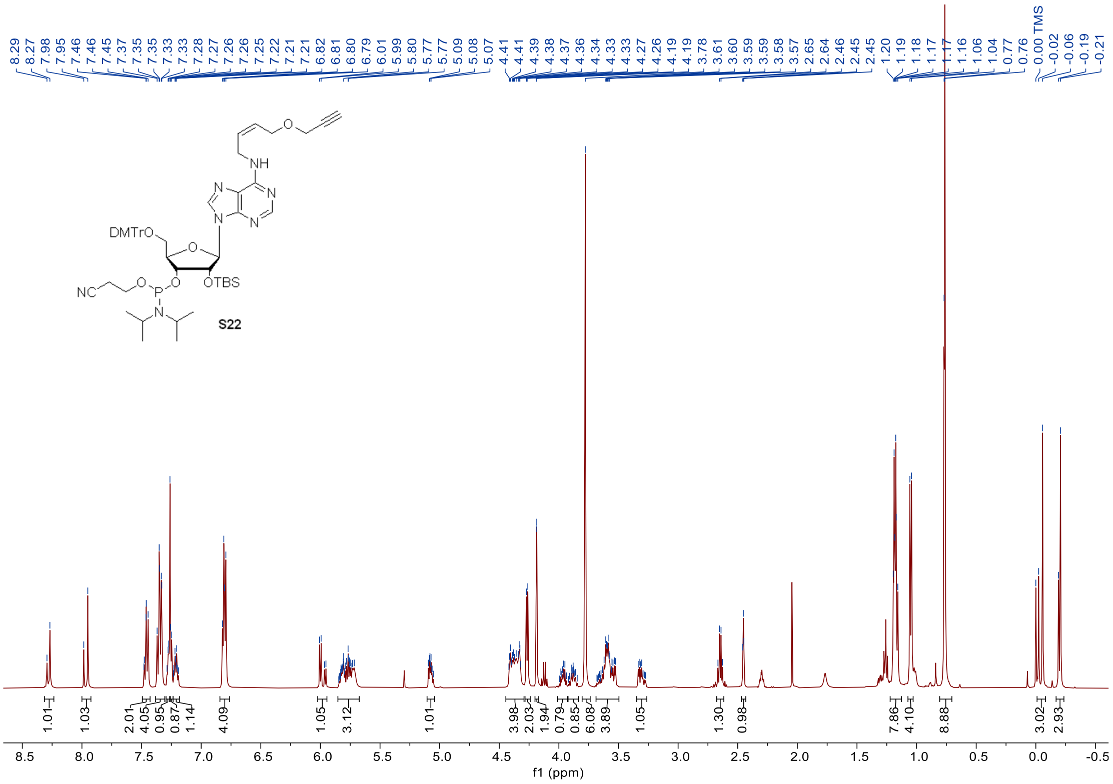


$^{13}C$ NMR (126 MHz, $CDCl_3$) spectrum of **S22**

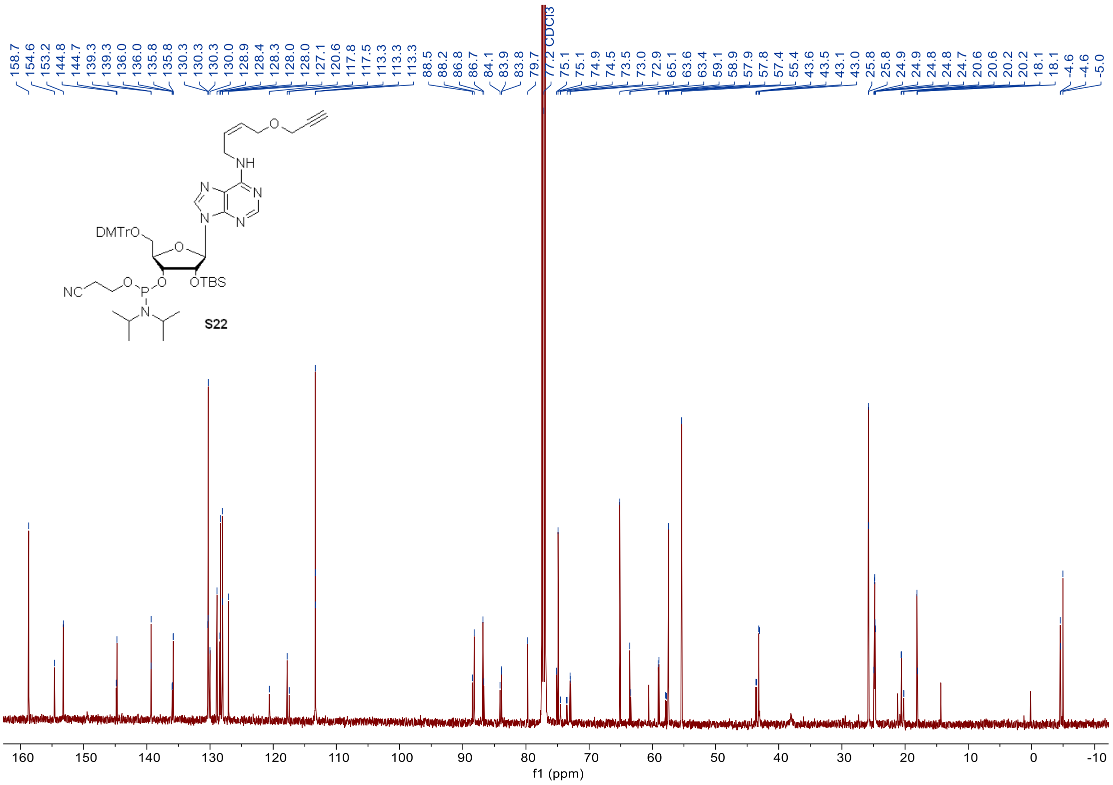

### $^{31}P$ NMR (162 MHz, $CDCl_3$) spectrum of **S22**

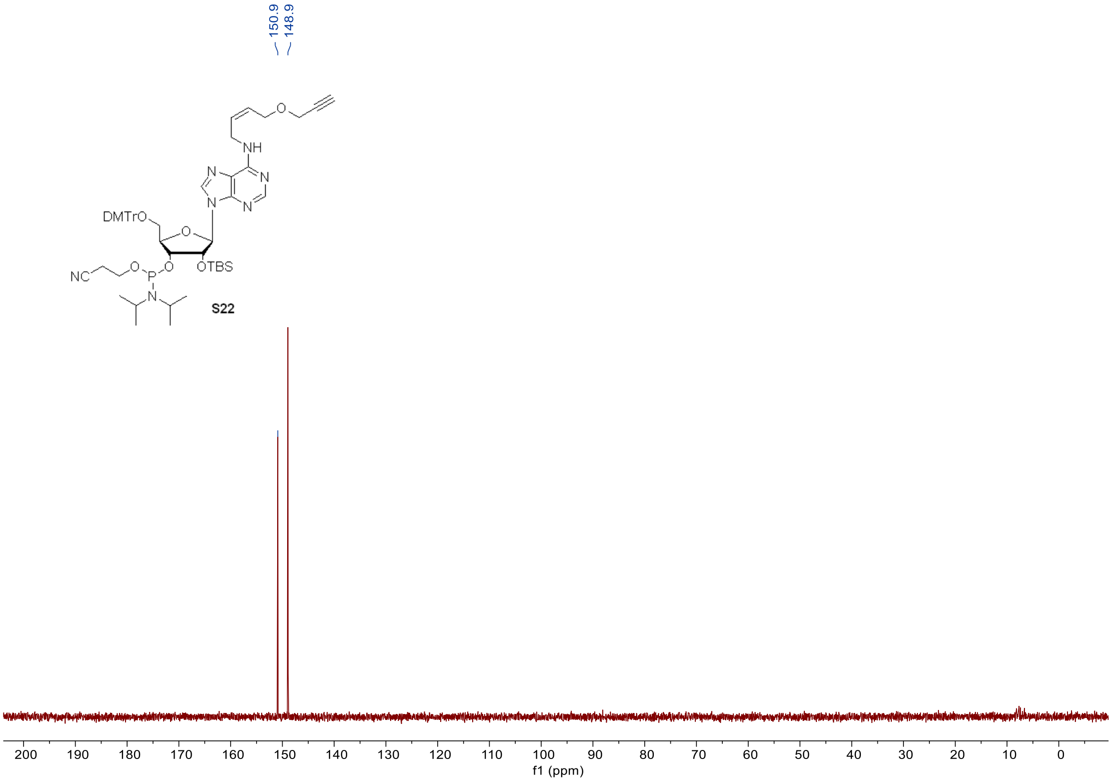


### HRMS spectrum of **S22**

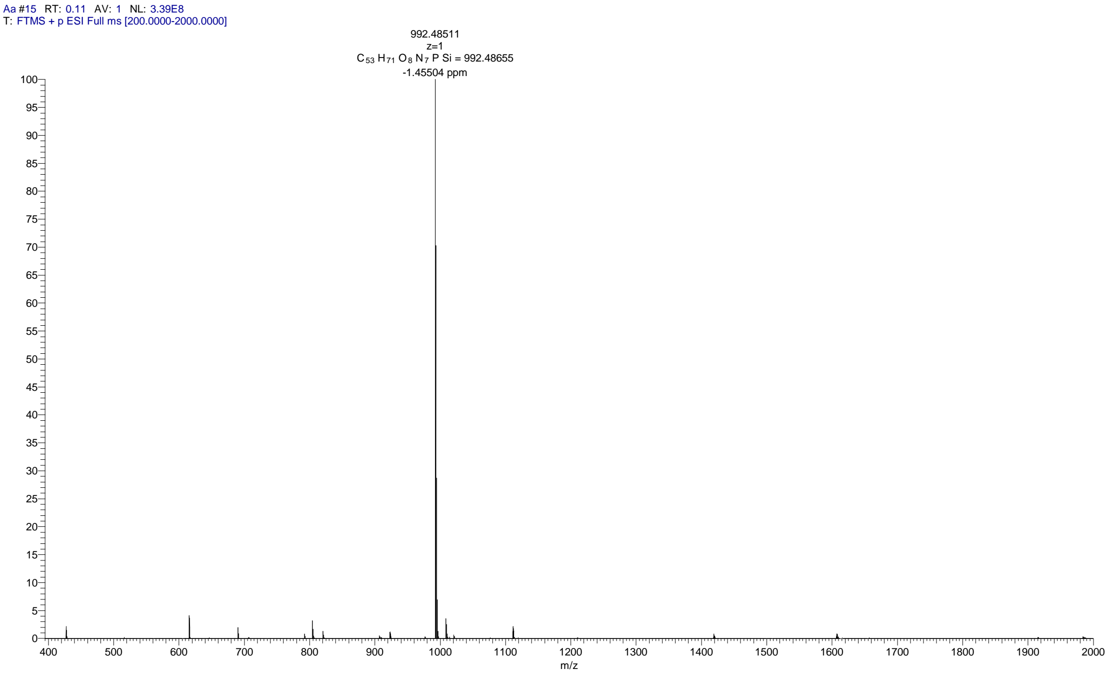

### 6. Mass Spectra of TOPO-crRNAs

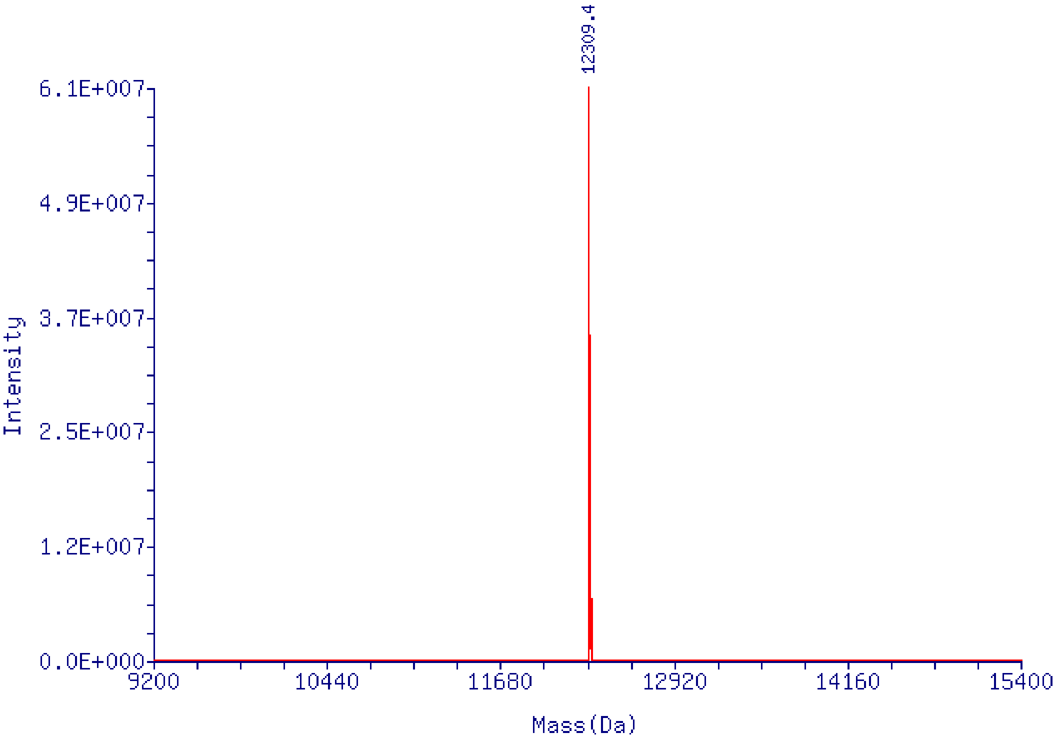


**Figure S36.** Deconvoluted Mass Spectrum of TOPO-crRNA-*VEGFA*-1. Theoretical MW: 12312.8; Observed MW: 12309.4

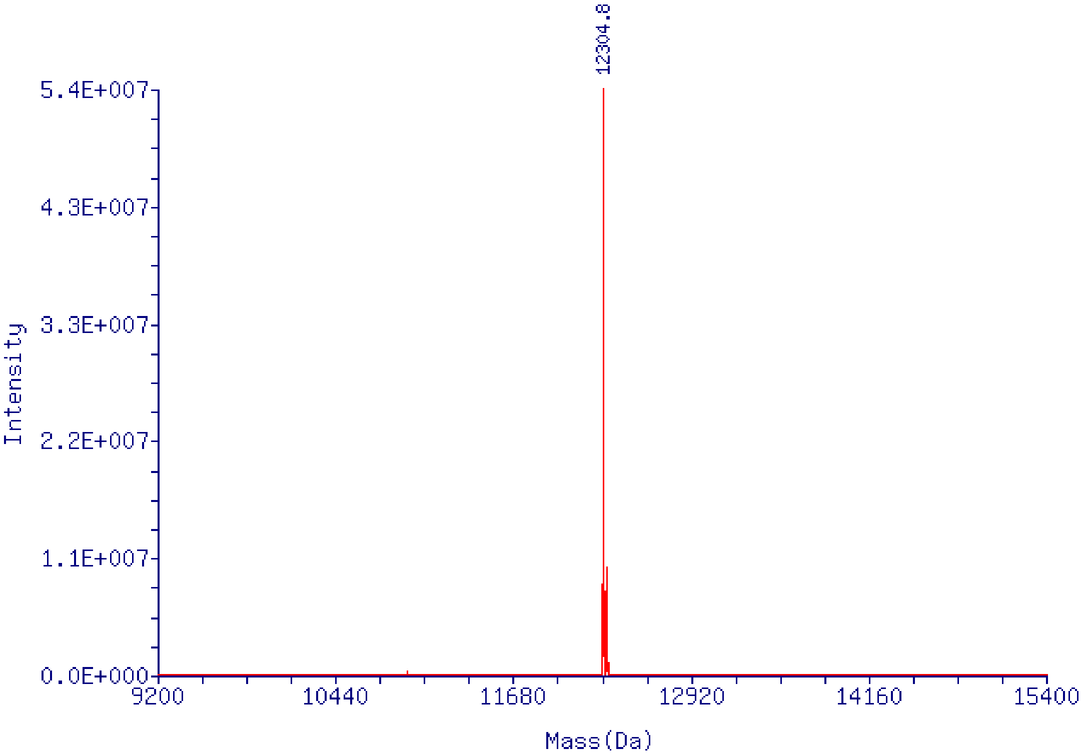


**Figure S37.** Deconvoluted Mass Spectrum of TOPO-crRNA-*slc45a2*-1. Theoretical MW: 12307.7; Observed MW: 12304.8

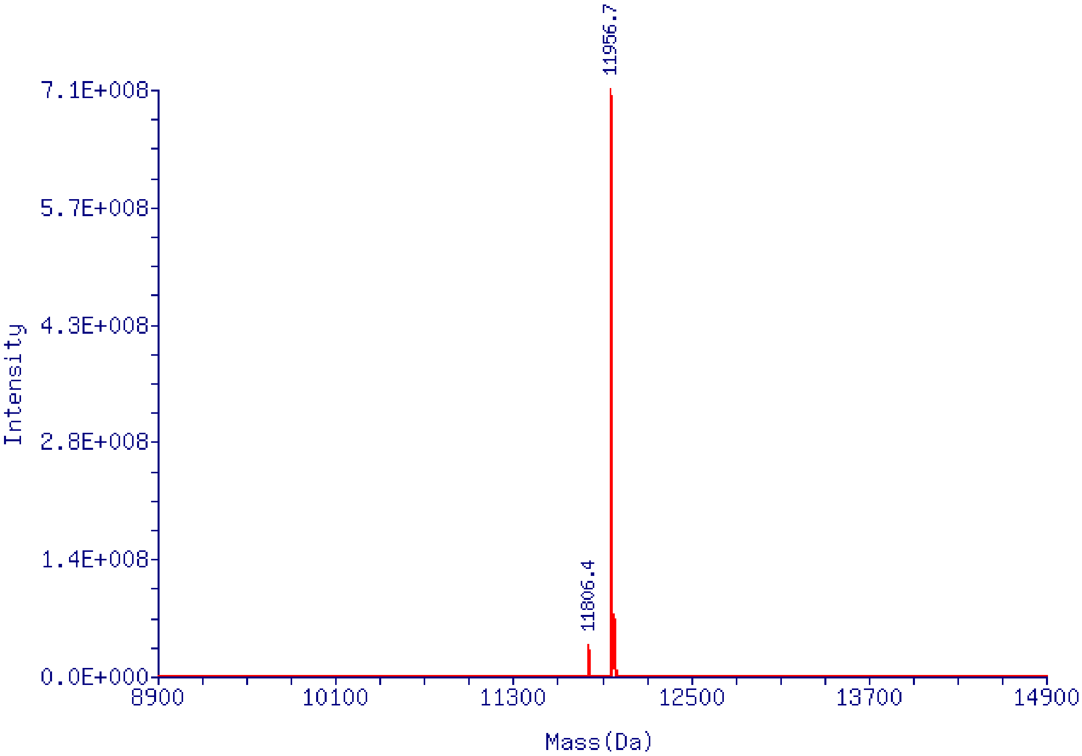


**Figure S38.** Deconvoluted Mass Spectrum of TOPO-crRNA-*EGFP*-2. Theoretical MW: 11958.4; Observed MW: 11956.7.

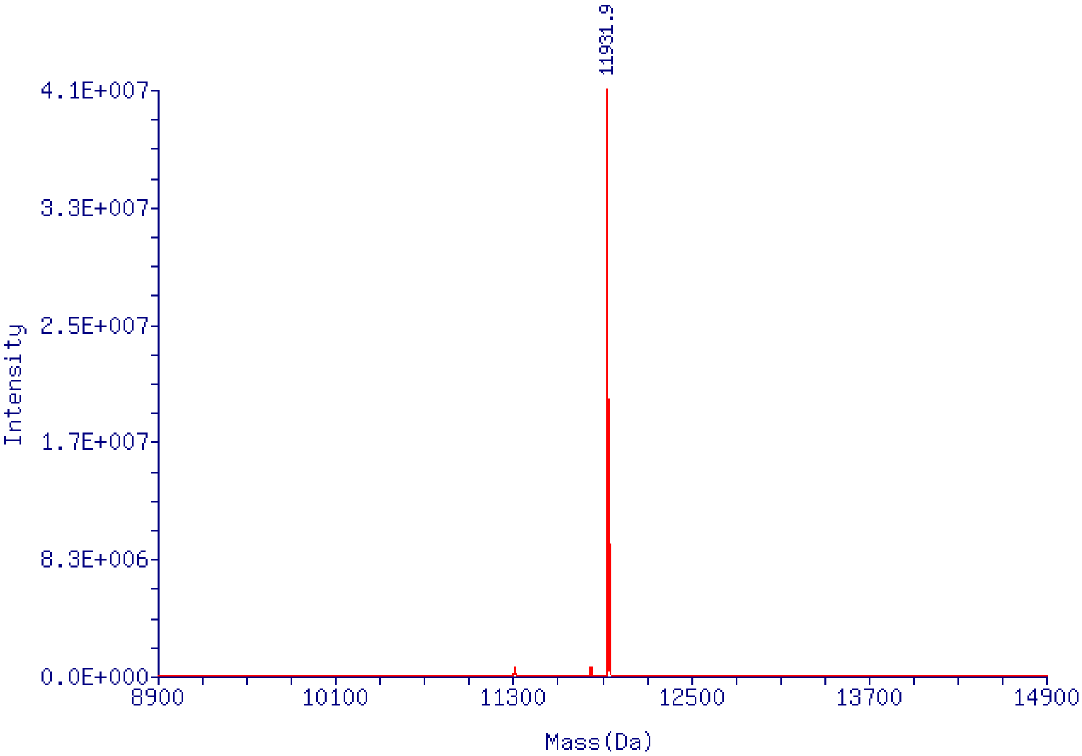


**Figure S39.** Deconvoluted Mass Spectrum of TOPO-crRNA-*VEGFA*-2. Theoretical MW: 11934.4; Observed MW: 11931.9.
